# vepyr: composable, query-optimised variant effect prediction for interactive analysis in the Python DataFrame ecosystem

**DOI:** 10.64898/2026.11.29.769998

**Authors:** Marek Wiewiórka, Wojciech Sitek, Tomasz Gambin

## Abstract

**Motivation:** The Ensembl Variant Effect Predictor (VEP) is widely used to annotate genetic variants, and many pipelines depend on its exact output. Recent reimplementations of VEP in Rust, fastVEP and vep-rs, reduce annotation time from hours to minutes but do not reproduce all of its output. All three tools write annotated files, so filtering, combining with other data and summarising need separate tools and another pass over large files each time the question changes.

**Results:** *vepyr* reproduced VEP 116.0 annotations for every HG002 and ClinVar record tested. With eight workers and the merged cache on macOS, *vepyr* annotated HG002 in 54.1 s, 99 times faster than VEP with eight processes and substantially faster than fastVEP and vep-rs. Like VEP, *vepyr* writes annotated Variant Call Format files, from the command line or in nf-core pipelines. It also makes annotation part of interactive analysis, on a composable architecture built on Apache Arrow, Parquet, Apache DataFusion and Polars. The annotation can instead be returned as a Polars LazyFrame, which is computed only for the columns and genomic regions a query uses, and the lookup of known variants reads only the cache pages that may contain the input positions. The results can be combined with other data, including files read from URLs, using Polars, SQL and polars-bio. The converted VEP cache is published on Hugging Face as indexed Parquet files. On a laptop, a trio analysis combining annotation with 12 remote files took 243.6 s in one Python session.

**Availability and implementation:** *vepyr* is open source under the Apache 2.0 licence and is available from PyPI for Linux, macOS and Windows, from Bioconda and as an nf-core module. Documentation is at https://biodatageeks.org/vepyr/ and the source code at https://github.com/biodatageeks/vepyr; version 0.11.0 is archived at https://doi.org/10.5281/zenodo.24413980.

**Supplementary information:** Supplementary data are available at *Bioinformatics* online.

## Introduction

Variant annotation adds predicted consequences, population frequencies and clinical evidence to genomic variants. The Ensembl Variant Effect Predictor (VEP) [9] is one of the most widely used tools for this task. After annotation, variants are usually filtered, combined with other data and summarised. VEP and its external data sources are often updated, and such updates can change the annotations. Ensembl publishes new releases a few times a year and ClinVar [7] is updated weekly. Other data, such as gene constraint scores, difficult genomic regions or the genotypes of relatives, are needed only for a specific question. In a typical pipeline, each such change requires processing annotated Variant Call Format (VCF) files again with several separate tools.

Two Rust reimplementations of VEP, fastVEP [3] and vep-rs [10], were published recently and annotate a genome in minutes (Figure 1A). Like VEP, both write annotated files. Their concordance with VEP was measured for consequence terms or for selected output fields, and neither of them produces all the fields of VEP run with `--everything` (Figure 1A). As many pipelines rely on the exact VEP output, a tool that gives even slightly different results cannot replace VEP without being validated again.

**Fig. 1.**
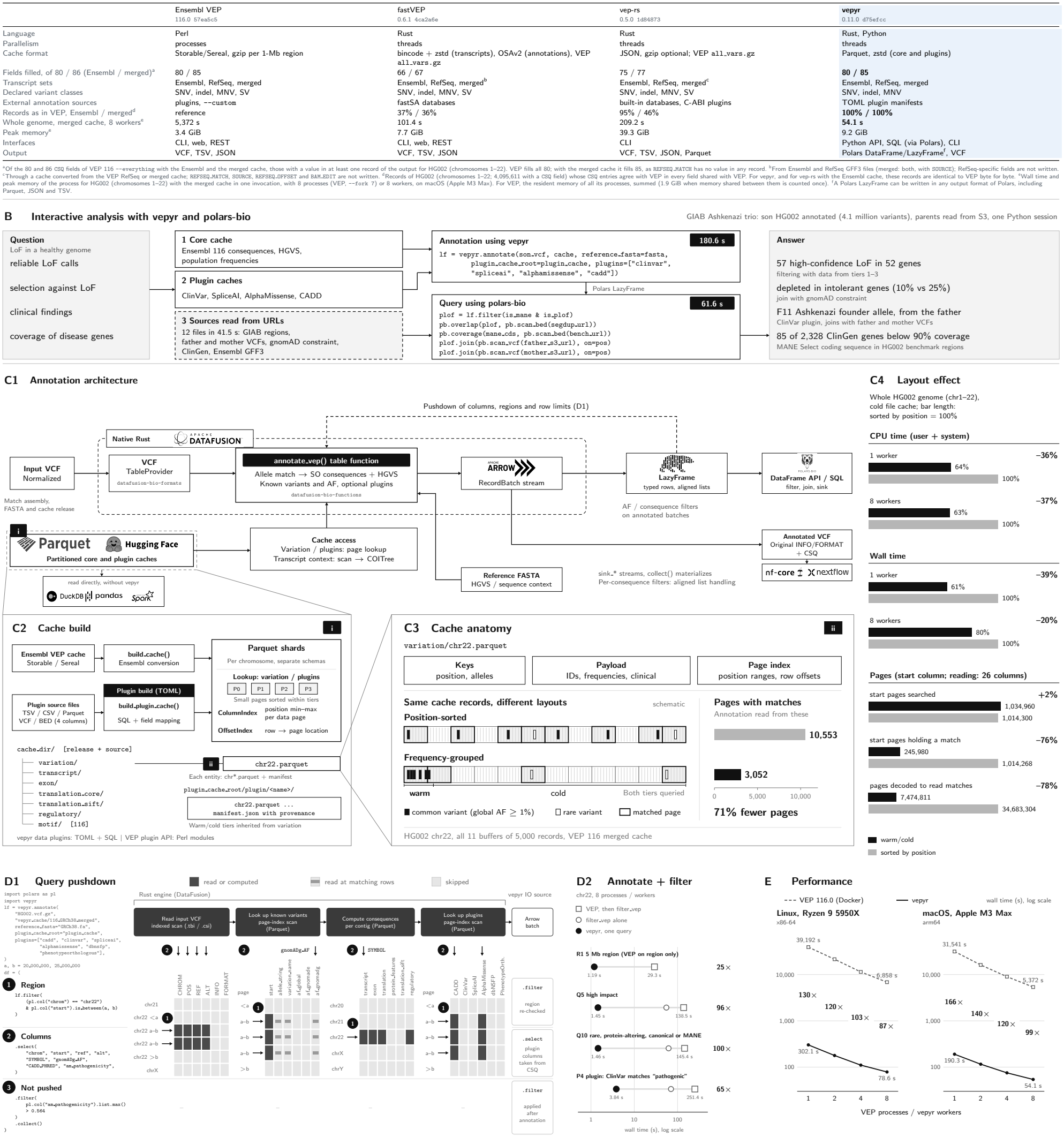
vepyr: VEP-compatible annotation as a query in the Python DataFrame ecosystem. **(A)** Ensembl VEP and three reimplementations. *Fields filled* : of the 80 and 86 consequence (CSQ) fields of VEP 116 `--everything` with the Ensembl and the merged cache, those to which each tool gives a value. *Records as in VEP*: HG002 records that agree with VEP in every shared field, with the Ensembl and the merged cache and the same inputs for all tools. *Whole genome*: wall time for HG002 with the merged cache (for VEP from Supplementary Table S20); *Peak memory* is peak resident set size. For *vepyr* we report the median of the three eight-worker run peaks. For VEP we report the highest sampled sum across its processes (Supplementary Section 10). **(B)** The GIAB Ashkenazi trio in one Python session: annotation of the son’s genome (HG002, 4.1 million variants) with the core and plugin caches (tiers 1 and 2) took 180.6 s with 8 workers on a laptop, and queries with polars-bio, including 12 files read from their URLs (tier 3) among them the father’s and mother’s VCFs, 61.6 s. The question and the answers are given as keywords; details are in Supplementary Section 4.7. **(C1)** Dataflow from the input VCF through the Rust/DataFusion engine to Arrow batches, an annotated VCF or a Polars LazyFrame. **(C2)** Core and plugin caches are built as chromosome-partitioned Parquet with page indexes. **(C3)** Warm and cold frequency tiers place the matched records of HG002 chromosome 22 on 71% fewer pages, from which their annotation is read. **(C4)** Effect of the warm/cold layout on the whole HG002 genome (chromosomes 1–22) with a cold file cache, relative to the same records sorted by position only: CPU and wall time with 1 and 8 workers (sums of per-chromosome medians), pages of the position column searched and holding a match, and pages decoded to read the matched records (all 26 columns). **(D1)** Query pushdown: a Polars script (left), its parts (rows) and the steps they reduce (columns). (1) Chromosome and position filters become regions, read through the VCF index and the Parquet page indexes of the caches. (2) Selected and filtered columns decide which input fields, frequency groups, annotations and plugins (as a whole) are read or computed. (3) Other filters are applied to each Arrow batch, after annotation. A row limit stops annotation early only in a query without filters. **(D2)** Annotation and filtering of HG002 chromosome 22 in one *vepyr* query (8 workers; slowest of three output formats) and with VEP 116 `(--fork 7)` on the whole chromosome, then `filter_vep` on its output (times added), for four of the 18 queries of Supplementary Appendix B, with speed-ups; for R1, VEP annotates only the region, extracted with `bcftools`. **(E)** Whole-genome wall time of VEP 116 and vepyr with 1–8 processes or workers (HG002, merged cache, `--everything`).

We developed *vepyr*, a VEP-compatible annotation engine that brings VEP functionality into Python data analysis. *vepyr* converts the VEP cache to indexed Parquet files. On the Genome in a Bottle (GIAB) benchmark genome HG002 [13], it reproduced VEP annotations with each of the Ensembl, RefSeq and merged caches and with six plugins on the merged cache.

The annotated variants are written to a VCF file or returned as a Polars LazyFrame. For a LazyFrame, annotation is computed only when the results are needed, and only for the columns and genomic regions used in a query. The results can be processed with Polars, SQL and the interval operations of polars-bio [14], and combined with external data read directly from URLs. The annotation engine is written in Rust and built on Apache DataFusion [6]. Together with the new cache layout and parallel processing, it annotates a whole genome in minutes instead of hours, so the analysis can be interactive. As an example, we analysed a GIAB family trio in one Python session that took less than five minutes (Figure 1B).

## Methods

### Architecture

*vepyr* is a Python library with an annotation engine written in Rust and called through PyO3 bindings (Figure 1C1). The engine runs on Apache DataFusion [6]. A table provider reads the input VCF, and the `annotate_vep()` table function matches alleles to known variants, predicts transcript consequences and adds Human Genome Variation Society (HGVS) notation and other annotations. Results leave the engine as Apache Arrow record batches. They are either written to a VCF file or passed to Polars as a lazy data source. With an indexed input, several workers annotate different parts of the genome in parallel. The output does not depend on the number of workers. This is not the case for VEP: with the merged cache, forked runs can lose `HGNC_ID` values that a single process reports, a known issue of VEP (Supplementary Section 9.7).

### Cache

`build_cache()` converts the official Ensembl VEP cache into Parquet files, one per chromosome and data type: known variants, transcripts, exons, translations, SIFT and PolyPhen predictions, regulatory features and, from release 116, motif features (Figure 1C2). `build_plugin_cache()` builds caches for plugins in the same format. Each plugin is described by a TOML manifest that defines how to read the source files (TSV, CSV, Parquet, VCF or BED), how to transform them with SQL and how to match them to variants.

Most of the annotation time is spent looking up known variants, so the variation Parquet files are designed for this task (Figure 1C3). Records are split into a warm and a cold group. The warm group holds the positions of common variants and their immediate neighbours (Supplementary Section 5.5), and the cold group holds the rest. Within each group, records are sorted by position, so the common variants found in most samples are stored close together. On the whole HG002 genome, compared with the same records sorted by position only, the matched records lay on 76% fewer pages and 78% fewer pages were decoded to read their annotation, while every position is still searched in both groups (2% more pages of the position column). With a cold file cache, this reduced CPU time by 36–37% and wall time by 39% with one worker and by 20% with eight (Figure 1C4). Each file has a Parquet page index with the range of positions on every page. A lookup has three steps (Figure 1C3). The page index selects the pages that can hold the requested positions, the position column of these pages is read to find the matching rows, and only then are the annotation columns of these rows read. Transcripts and related features are read for the regions that are annotated and searched with an interval tree.

### Annotation as a query

Unless an output VCF file is requested, `annotate()` returns a Polars LazyFrame with one row per retained VCF record (records without an alternate allele are skipped by default). Variant-level fields are scalar columns, and transcript-level fields are lists in which the same position refers to the same consequence. The annotation runs only when the result is collected or written to a file, and the query decides how much work is done (Figure 1D1). Filters on chromosome and position are turned into genomic regions, and an indexed input is read only for these regions. The columns that a query selects or filters on decide which parts of the annotation engine run. A row limit stops the annotation early when the query has no other filters. All other filters are applied to the annotated batches. Results can also be written to VCF, with the input INFO and FORMAT fields and a `CSQ` field.

### Scope

*vepyr* annotates single-nucleotide variants, multi-nucleotide variants and short insertions and deletions on the human GRCh38 assembly with Ensembl, RefSeq or merged caches of release 116 [9]. Its VCF output always contains the fields of VEP run with `--everything`, and a DataFrame query computes the field groups it reads; a reference FASTA file is required in both cases. VEP options for transcript selection and HGVS formatting are available (Supplementary Table S3). Multiallelic records must be split before annotation. Six plugins are supported: CADD [11], SpliceAI [4], AlphaMissense [1], ClinVar [7], dbNSFP [8] and PhenotypeOrthologous. Their caches are published, except that of dbNSFP, which may not be redistributed and is built by the user (Supplementary Table S15). Besides the Python API, a command-line interface accepts VEP option names, and an nf-core module and subworkflow run *vepyr* in Nextflow pipelines.

## Results

### Annotation concordance

We compared *vepyr* with VEP 116.0 on the GIAB HG002 benchmark call set [13] (GRCh38, chromosomes 1–22, 4,096,123 records after splitting multiallelic sites). For the Ensembl, RefSeq and merged release 116 caches, the VCF record lines written by *vepyr* 0.11.0 matched those written by VEP with `--everything` byte for byte on every chromosome, as verified by per-chromosome MD5 checksums. This covers all 80, 85 and 86 `CSQ` fields of the three cache types. Record lines also matched with five plugins run together on the merged cache (CADD, SpliceAI, AlphaMissense, ClinVar and dbNSFP), with PhenotypeOrthologous run separately on that cache, and for seven transcript-selection options on chromosomes 1 and 22. On ClinVar with the merged cache, 4,593,371 of 4,593,372 VCF record lines matched byte for byte. The remaining record contained the same `CLIN_SIG` values in a different order because VEP 116.0 emits these groups in Perl hash iteration order (Supplementary Table S35). Of 205 tests derived from the VEP test suite, 204 passed; the remaining one uses a symbolic deletion, which *vepyr* does not support (unit tests in Supplementary Table S33). Among the HG002 records that have consequence entries, vep-rs 0.5.0 agreed with VEP in every field reported by both tools for 95.2% with the Ensembl cache and for 45.6% with the merged cache, and fastVEP 0.6.1 for 37.3% and 36.2% (Figure 1A). Details are given in Supplementary Sections 9 and 10.

### Annotation performance

With the merged cache and `--everything`, *vepyr* annotated the whole HG002 genome with one worker in 302.1 s on Linux (AMD Ryzen 9 5950X) and in 190.3 s on macOS (Apple M3 Max). VEP 116.0 with one process took 39,192 s and 31,541 s, so *vepyr* was 130*×* and 166*×* faster (Figure 1E). With eight workers, *vepyr* took 78.6 s and 54.1 s, speed-ups of 87*×* and 99*×* over VEP with eight processes `(--fork 7)`. These times include start-up and writing the output VCF. When a query needs only part of the annotation, *vepyr* does less work (Figure 1D1). On chromosome 22 with one worker, region filters made queries 2.4*×* to 4.6*×* faster than the same queries without pushdown, and returning selected columns instead of the full frame made the non-region queries 1.3*×* to 3.2*×* faster. With eight workers, region filters gave smaller speed-ups (1.3*×* to 1.8*×*), and returning selected columns gave speed-ups of up to 4.0*×* (Supplementary Tables S30 and S31).

### Annotation within analytical workflows

We benchmarked 18 post-annotation filters: typical `filter_vep` queries written as Polars expressions, all of which returned the same records as `filter_vep` on chromosome 22 (Supplementary Appendix B). Annotation and filtering in one lazy query (Figure 1D2) were 160*×* to 170*×* faster than VEP followed by `filter_vep` with one process, and 66*×* to 100*×* faster with eight (medians per query group, 15 queries without region restrictions). For the three region queries, we compared *vepyr* with VEP run on records first extracted with `bcftools`. The median speed-up of the three queries was 3.1*×* to 4.6*×*, depending on the number of workers. Individual speed-ups ranged from 1.9*×* to 50.0*×* (Supplementary Tables S23 and S24).

Annotation can also be combined with other data in one Python session. With VEP, such an analysis needs several tools, intermediate VCF and BED files and hours of annotation (Figure 1E). With *vepyr*, we analysed the GIAB HG002 trio using three tiers of data (Figure 1B): the Ensembl cache, four plugin caches and 12 files read directly from their URLs, such as the VCF files of both parents, GIAB genome stratifications [2], gnomAD gene constraint [5] and ClinGen gene–disease validity [12]. On a laptop (MacBook Air, Apple M2, 24 GB), annotation took 180.6 s with eight workers. Every later query read the stored Parquet file and the remote files directly, without intermediate files or other tools, and all queries together took 61.6 s, so a new question can be answered in less than two minutes (Supplementary Section 4.7).

## Conclusion

*vepyr* reproduced VEP 116.0 annotations on the HG002 and ClinVar records tested and was fast enough for interactive analysis in Python. Because annotation is a lazy query, it can be combined with filtering, joins with other data and interval operations without intermediate VCF or BED files, and only the work that a query needs is done. Extending *vepyr* to structural variants is the main direction of future work.

## Use of generative AI

The authors used Claude Code and Codex to write the source code of *vepyr* and its evaluation and to correct manually written parts of the text. The authors checked all AI-assisted content and take full responsibility for this article.

## Data availability

- *Software and scripts:* https://github.com/biodatageeks/vepyr (Apache 2.0); version 0.11.0 is archived at Zenodo (https://doi.org/10.5281/zenodo.24413980). The scripts and raw results that reproduce the results and Figure 1 of this article are in the same repository and are archived at Zenodo as release `paper-submission-v1` (https://doi.org/10.5281/zenodo.24655467).
- *Data:* GIAB benchmarks and genome stratifications, Ensembl release 116, the *vepyr* caches, gnomAD gene constraint and ClinGen gene–disease validity; citations, versions and licences are in Supplementary Section 7.1.

