## Supplementary Materials for "vepyr: composable, query-optimised variant effect prediction for interactive analysis in the Python DataFrame ecosystem"

### vepyr: supplementary material

November 29, 2026

vepyr
YIELDING PERFORMANT RESULTS

#### Contents

| | | |
|---|---|---|
| **1** | **Scope** | **4** |
| 1.1 | Codebase | 4 |
| 1.2 | Species, assembly and releases | 4 |
| 1.3 | Variant classes | 4 |
| 1.4 | Annotation fields | 4 |
| 1.5 | Input parameters | 5 |
| 1.6 | Transcript selection | 6 |
| 1.7 | Output formats | 7 |
| 1.8 | Filtering | 7 |
| 1.9 | Plugins | 7 |
| 1.10 | Nextflow and nf-core | 7 |
| 1.11 | Ecosystem | 7 |
| **2** | **Quick start** | **9** |
| 2.1 | Installation | 9 |
| 2.2 | Input variants and reference sequence | 9 |
| 2.3 | Cache | 9 |
| 2.4 | Input preparation | 9 |
| 2.5 | Annotation from the command line | 10 |
| 2.6 | Annotation with Polars | 10 |
| 2.7 | Annotation with plugins | 10 |
| **3** | **Nextflow and nf-core** | **12** |
| 3.1 | Running the subworkflow | 12 |
| **4** | **Integrations with Polars/polars-bio, and pushdown optimizations** | **14** |
| 4.1 | Installation | 14 |
| 4.2 | Frame layout | 14 |
| 4.3 | Pushdowns | 15 |
| 4.4 | `filter_vep` expressions | 16 |
| 4.5 | Beyond `filter_vep`: interval operations | 17 |
| 4.6 | Writing to Parquet and VCF | 19 |
| 4.7 | Three tiers of annotation in a whole genome | 20 |

**5 Cache building and layout** **24**

### 1 Scope

This section defines the functional scope of vepyr: the supported assembly and releases, variant classes, annotation fields, output formats and plugins.

#### 1.1 Codebase

vepyr is an open-source Python package. Its documentation, source code, plugin manifests, PyPI and Bioconda packages and nf-core components, together with the two Rust libraries on which it is built, are available at the locations listed in Table S1; the roles of the two libraries are described in Section 1.11. The source code is archived at Zenodo in two releases: version 0.11.0, and `paper-submission-v1`, which contains the same package together with the scripts and raw results of this article.

| Resource | URL |
| --- | --- |
| Documentation | `https://biodatageeks.org/vepyr/` |
| Source code | `https://github.com/biodatageeks/vepyr` |
| Zenodo archive, version 0.11.0 | `https://doi.org/10.5281/zenodo.24413980` |
| Zenodo archive, `paper-submission-v1` | `https://doi.org/10.5281/zenodo.24655467` |
| Plugin manifests | `https://github.com/biodatageeks/vepyr-plugins` |
| File formats library | `https://github.com/biodatageeks/datafusion-bio-formats` |
| Annotation engine | `https://github.com/biodatageeks/datafusion-bio-functions` |
| PyPI package | `https://pypi.org/project/vepyr/` |
| Bioconda package | `https://anaconda.org/bioconda/vepyr` |
| nf-core module (`vepyr/annotate`) | `https://nf-co.re/modules/vepyr_annotate` |
| nf-core subworkflow (`vcf_annotate_vepyr`) | `https://nf-co.re/subworkflows/vcf_annotate_vepyr` |

Table S1: Locations of the vepyr documentation, source code and its archives, plugin manifests, underlying Rust libraries and distribution channels.

#### 1.2 Species, assembly and releases

vepyr annotates human variants against the GRCh38 assembly with the caches of the Ensembl Variant Effect Predictor (VEP), release 116, and reproduces the output of VEP 116.0. The release is available in three cache types that differ only in their transcript sets: `ensembl` (Ensembl/GENCODE), `refseq` (RefSeq) and `merged` (both). Known variants, regulatory features and motif features are shared by all three.

#### 1.3 Variant classes

vepyr annotates single-nucleotide variants (SNVs), multi-nucleotide variants and short insertions and deletions; structural variants and symbolic alleles are outside its scope. Because VEP reports consequences per allele, multi-allelic records should be decomposed into one record per alternate allele before annotation (e.g. with `bcftools norm -m -both`). Records whose first `ALT` is `.` carry no alternate allele and, consistent with VEP, are discarded unless `allow_non_variant` is set.

#### 1.4 Annotation fields

Every vepyr run is equivalent to VEP's `--everything` option, which cannot be disabled. In VEP, `--everything` is a shorthand that enables a fixed set of options; Table S2 lists these options and the output fields contributed by each. The four HGVS formatting options not set by `--everything` (`--shift_hgvs`, `--no_escape`, `--remove_hgvsp_version` and `--hgvsp_use_prediction`) remain available in vepyr as parameters.

The number and order of the `CSQ` fields depend on the cache type; Appendix A.1 lists them with their descriptions. Because vepyr preserves VEP's field order, downstream code should obtain field positions from the `Format:` description in the VCF header rather than assume fixed indices.

| VEP option | Fields added to `CSQ` |
| --- | --- |
| `--sift b`, `--polyphen b` | `SIFT`, `PolyPhen` (prediction and score) |
| `--hgvs` | `HGVSc`, `HGVSp`, `HGVS_OFFSET` |
| `--symbol` | `SYMBOL`, `SYMBOL_SOURCE`, `HGNC_ID` |
| `--numbers` | `EXON`, `INTRON` |
| `--biotype`, `--canonical`, `--tsl`, `--appris`, `--ccds`, `--protein` | `BIOTYPE`, `CANONICAL`, `TSL`, `APPRIS`, `CCDS`, `ENSP` |
| `--mane` | `MANE`, `MANE_SELECT`, `MANE_PLUS_CLINICAL` |
| `--uniprot` | `SWISSPROT`, `TREMBL`, `UNIPARC`, `UNIPROT_ISOFORM` |
| `--domains`, `--mirna`, `--variant_class`, `--gene_phenotype` | `DOMAINS`, `miRNA`, `VARIANT_CLASS`, `GENE_PHENO` |
| `--regulatory` | regulatory and motif consequences; `MOTIF_NAME`, `MOTIF_POS`, `HIGH_INF_POS`, `MOTIF_SCORE_CHANGE`, `TRANSCRIPTION_FACTORS` |
| `--af`, `--af_1kg` | `AF` and the five 1000 Genomes population frequencies |
| `--af_gnomade`, `--af_gnomadg` | `gnomADe_AF`, `gnomADg_AF` and their population frequencies |
| `--max_af` | `MAX_AF`, `MAX_AF_POPS` |
| `--pubmed` | `PUBMED` |
| implied `--check_existing` | `Existing_variation`, `CLIN_SIG`, `SOMATIC`, `PHENO` |

Table S2: Options enabled by VEP’s `--everything` (release 116) and the `CSQ` fields contributed by each. The frequency and PubMed options additionally enable `--check_existing`. Fields contributed by more than one option appear once.

#### 1.5 Input parameters

Table S3 lists the parameters of `vepyr.annotate` in the Python API and the corresponding options of the command-line interface (`vepyr annotate`). The same function serves both output modes: when `output_vcf` is set, the annotated records are written to a VCF file, and otherwise a Polars `LazyFrame` is returned. The command-line interface always writes a VCF file. The command-line interface additionally accepts `--everything` and `--hgvsc` for compatibility with VEP command lines, both of which have no effect because the corresponding behaviour is always enabled.

Table S3: Parameters of `vepyr.annotate` (Python API) and the corresponding options of the command-line interface. A dash indicates that the parameter is not available in the command-line interface. “VCF only” and “`LazyFrame` only” mark parameters that apply to one output mode.

| Python API | CLI | Description |
| --- | --- | --- |
| *Input, cache and reference* | | |
| `vcf` (positional) | `-i`, `--input_file` | Input VCF file (plain, gzip or BGZF). |
| `cache_dir` (positional) | `--dir_cache` | Parquet cache directory (Section 5). |
| `reference_fasta` | `--fasta` | Reference FASTA file; required, because `--everything` includes HGVS notation. |
| `expected_cache_version` | `--cache_version` | Asserts the cache version recorded in the Parquet metadata. |
| `allow_non_variant` | `--allow_non_variant` | Retains records without an alternate allele (`ALT=.`), which are otherwise omitted. |
| `failed` | `--failed {0,1}` | Maximum `failed` flag of co-located variants taken from the cache (default 0). |
| *HGVS formatting* | | |
| `shift_hgvs` | `--shift_hgvs {0,1}` | $3'$ shifting of HGVS notation (default: enabled). |
| `no_escape` | `--no_escape` | Disables URI escaping of HGVS strings. |
| `remove_hgvsp_version` | `--remove_hgvsp_version` | Removes the version from the transcript identifier in HGVSp. |
| `hgvsp_use_prediction` | `--hgvsp_use_prediction` | Writes HGVSp in the predicted format, e.g. `p.(Thr367AsnfsTer13)` instead of `p.Thr367AsnfsTer13`. |
| *Transcript set and consequence selection* | | |
| `distance` | `--distance N[,M]` | Upstream and downstream distance for transcript overlap (one value or a pair). |

*Table S3 (continued)*

| Python API | CLI | Description |
| --- | --- | --- |
| `gencode_basic`, `gencode_primary` | `--gencode_basic`, `--gencode_primary` | Restrict annotation to the GENCODE basic or primary transcript set. |
| `all_refseq` | `--all_refseq` | Retains all RefSeq transcripts, including CCDS and EST-based ones. |
| `exclude_predicted` | `--exclude_predicted` | Excludes predicted RefSeq transcripts (`XM_`, `XR_`). |
| `pick`, `pick_allele`, `per_gene`, `pick_allele_gene` | same names | Report one selected consequence per variant, allele, gene, or allele and gene (Section 1.6). |
| `flag_pick`, `flag_pick_allele`, `flag_pick_allele_gene` | same names | Retain all consequences and mark the selected one with `PICK=1`. |
| `pick_order` | `--pick_order` | Ranking criteria for the selection options. |
| *Plugins* | | |
| `plugin_cache_root` | `--plugin_cache_root` | Root directory of the plugin caches (Section 6); every plugin found there is applied. |
| `plugins` | `--plugin` (repeatable) | Restricts annotation to the named plugins; their order determines the order of the plugin fields in `CSQ`. |
| *Execution* | | |
| `workers` | `--fork`, `--workers` | Number of parallel annotation pipelines within a chromosome (default 1); values above 1 require an indexed input. The output does not depend on this value. |
| `buffer_size` | `--buffer-size`, `--buffer_size` | Number of variants per annotation buffer (default 5000). |
| `show_progress` | `--no_progress` (negated) | Displays a progress bar (default: enabled). |
| *Output fields* | | |
| `fields` | `--fields` | Ordered subset of `CSQ` fields, or `"core"` for the eleven core fields; plugin fields follow the selected fields. |
| `skip_csq` | – | `LazyFrame` only: omits the raw `CSQ` column and returns only the typed annotation columns (default: enabled). |
| `info_fields`, `format_fields` | – | `LazyFrame` only: input `INFO` and `FORMAT` fields carried as columns (default: all). |
| `projection_pushdown` | – | `LazyFrame` only: passes the columns that a query reads to the engine, which skips the work that no selected or filtered column requires (default: enabled); when disabled, every evaluation performs the complete annotation and Polars removes the unused columns. |
| *VCF output* | | |
| `output_vcf` | `-o`, `--output_file` | Output VCF file; if omitted in the Python API, a `LazyFrame` is returned. |
| `compression` | by file suffix, or `--compress_output {bgzip,gzip}` | VCF only: `plain`, `gzip` or `bgzf`; by default inferred from the file suffix. |
| `preserve_record_layout` | `--no_preserve_record_layout` (negated) | Retains the order of `INFO` fields and the `FORMAT` keys of each input record (default: enabled); in the `LazyFrame`, adds the three columns that `polars_bio.sink_vcf` uses for the same purpose (Section 4.6). |
| `on_batch_written` | – | VCF only: callback invoked after each written batch, e.g. for progress reporting in notebooks. |

#### 1.6 Transcript selection

VEP options that select which consequences are reported are retained, since they alter the output itself. They are listed under “Transcript set and consequence selection” in Table S3 and are available in the Python API and in the command-line interface under the same names; seven of them (`pick`, `pick_allele`, `per_gene`, `pick_allele_gene` and the three `flag_pick` variants) define the transcript-selection profiles used in the validation. The command-line interface rejects any VEP option it does not implement rather than ignoring it silently.

#### 1.7 Output formats

vepyr produces either a VCF file, containing the original `INFO` and `FORMAT` fields together with a `CSQ` field, or a Polars `LazyFrame`. VEP's tab-delimited and JSON output formats are not supported. A `LazyFrame` can, however, be written with Polars to Parquet (`sink_parquet`) or newline-delimited JSON (`sink_ndjson`), and to CSV or TSV (`sink_csv`) after the list columns have been exploded or left out, because these two formats cannot hold lists. Such files have the column layout of the frame (Section 4.2), not that of VEP's formats. In the `LazyFrame`, the `CSQ` column (returned with `skip_csq=False`) is byte-identical to `INFO/CSQ` in the VCF output, and each typed column contains the same values as the corresponding `CSQ` field, except for three fields stored once per variant (Section 4.2).

#### 1.8 Filtering

vepyr does not filter on annotation values. Filters on allele frequencies, consequences, genes and similar fields are expressed as Polars or SQL expressions over the returned table; Table S6 gives Polars equivalents of common `filter_vep` expressions. Filters on chromosome and position are an exception (Section 4.3).

#### 1.9 Plugins

vepyr does not execute VEP's Perl plugins. Instead, it reads the same data from plugin caches built from the original sources (Table S4). The output of each plugin was compared with that of VEP 116.0 running the corresponding plugin (Section 9); the fields contributed by each plugin are listed in Appendix A.2.

| Plugin | Fields | Ported from (Ensembl VEP 116) | Prebuilt cache |
| --- | ---: | --- | --- |
| CADD v1.7 | 2 | `CADD.pm` | yes |
| SpliceAI | 9 | `SpliceAI.pm` | yes |
| AlphaMissense | 2 | `AlphaMissense.pm` | yes |
| ClinVar | 6 | `--custom` VCF annotation | yes |
| dbNSFP | 19 | `dbNSFP.pm` | no (licence) |
| PhenotypeOrthologous | 4 | `PhenotypeOrthologous.pm` | yes |

Table S4: Supported plugins and the Ensembl VEP plugin each one reproduces. Plugin modules are those of the `VEP_plugins` repository (`https://github.com/Ensembl/VEP_plugins`, branch `release/116`); ClinVar is not a VEP plugin but a VEP `--custom` annotation with the ClinVar VCF file. How each plugin matches variants is described in Section 6.4; licences are given in Table S15.

#### 1.10 Nextflow and nf-core

vepyr is available as an nf-core module and subworkflow (Section 3).

#### 1.11 Ecosystem

vepyr is one component of a larger data stack built on open formats and engines (Figure S1). Its caches, both core and plugin, are Apache Parquet files that any Parquet-compatible tool can read directly, and are distributed through Hugging Face. Annotation is implemented as a table function of the Apache DataFusion query engine (`datafusion-bio-function-vep`), which reads VCF, FASTA and Ensembl VEP cache files through the table providers of `datafusion-bio-formats` and exchanges data as Apache Arrow record batches. The same Arrow batches back the Polars `LazyFrame` returned by `vepyr.annotate()`, so annotation results can be combined with other Polars and polars-bio operations, such as interval joins or writing VCF files, without conversion; polars-bio itself uses the same DataFusion and `datafusion-bio-formats` components for genomic file formats.

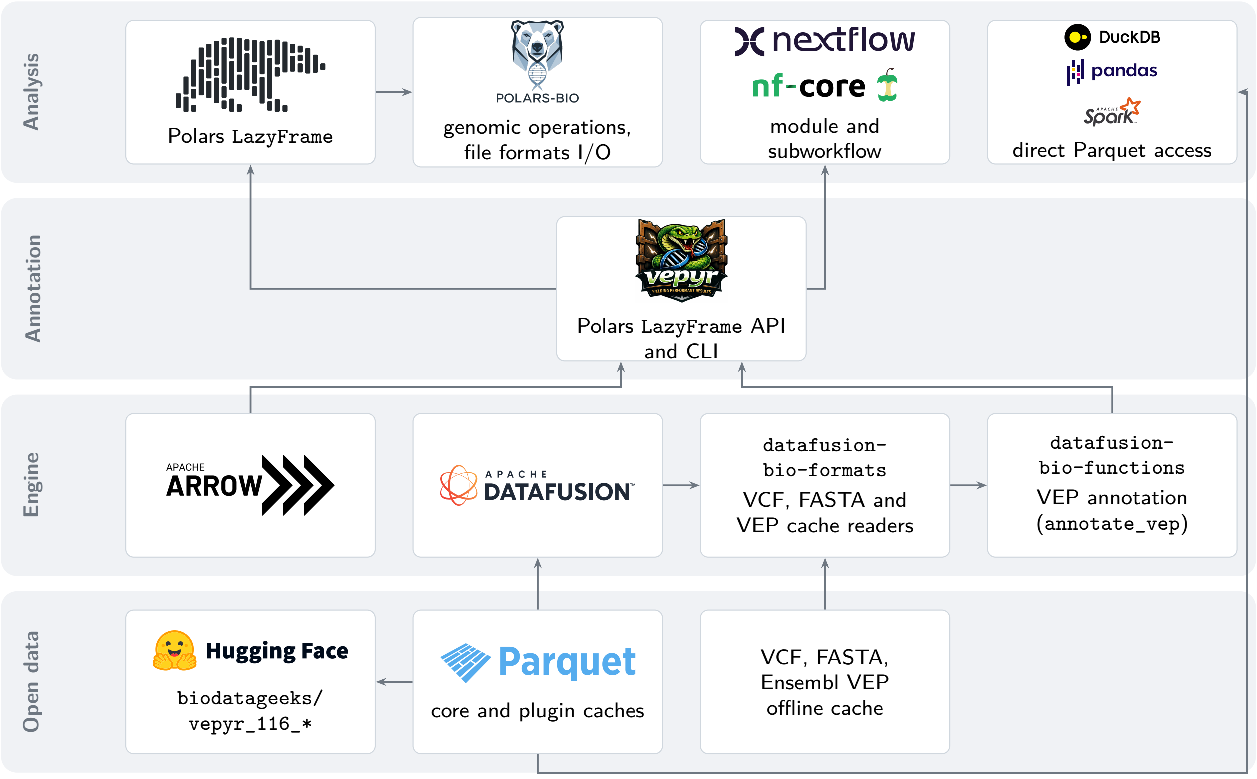

Figure S1: vepyr in the open data ecosystem (Section 1.11). Logos are trademarks of their respective projects.

### 2 Quick start

This section annotates chromosome 22 of the GIAB HG002 benchmark call set from a clean environment, using prebuilt core and plugin caches and the command-line and Polars interfaces. The snippets were executed in the order given with vepyr 0.11.0 on the macOS system of Table S19; the outputs shown are those obtained. They require `curl`, `samtools`, `bcftools` and `tabix` (htslib), all available from Bioconda.

#### 2.1 Installation

vepyr is installed from PyPI or Bioconda; the Hugging Face client used to download caches is installed with it. The commands install version 0.11.0, with which the examples of this supplement were run:

```
pip install vepyr==0.11.0
# or: conda install -c conda-forge -c bioconda vepyr=0.11.0
vepyr --version
```

#### 2.2 Input variants and reference sequence

The HG002 benchmark VCF (NIST v4.2.1, GRCh38) and its index are obtained from the GIAB FTP site, and the chromosome 22 sequence of the Ensembl release 116 primary assembly from the Ensembl FTP site. The FASTA file is decompressed and indexed; its contig is named `22`, whereas the VCF uses `chr22`, and vepyr resolves the two names through the synonyms stored in the cache.

```
mkdir -p hg002-chr22 && cd hg002-chr22
GIAB=https://ftp-trace.ncbi.nlm.nih.gov/ReferenceSamples/giab/release/AshkenazimTrio
GIAB=$GIAB/HG002_NA24385_son/NISTv4.2.1/GRCh38
curl -O $GIAB/HG002_GRCh38_1_22_v4.2.1_benchmark.vcf.gz
curl -O $GIAB/HG002_GRCh38_1_22_v4.2.1_benchmark.vcf.gz.tbi
ENS=https://ftp.ensembl.org/pub/release-116/fasta/homo_sapiens/dna
curl $ENS/Homo_sapiens.GRCh38.dna.chromosome.22.fa.gz | gunzip > chr22.fa
samtools faidx chr22.fa
```

#### 2.3 Cache

Only the chromosome 22 shards of the `ensembl` cache are downloaded, together with the per-entity manifests and the two root sidecar files, which `--chrom` adds automatically. The cache is written to `vepyr_cache/116_GRCh38_ensembl`, at the dataset revision pinned by the installed vepyr release (Table S11):

```
vepyr download-cache --release 116 --cache_type ensembl \
  --dir_cache vepyr_cache --chrom 22
```

#### 2.4 Input preparation

Chromosome 22 is extracted from the indexed VCF, multi-allelic records are decomposed into one record per alternate allele, and the result is compressed and indexed. Of the 50,284 chromosome 22 records, 577 are multi-allelic, which yields 50,861 records:

```
bcftools view -r chr22 -Ou HG002_GRCh38_1_22_v4.2.1_benchmark.vcf.gz \
  | bcftools norm -m -both -Oz -o HG002_chr22.vcf.gz
tabix -p vcf HG002_chr22.vcf.gz
bcftools index -n HG002_chr22.vcf.gz      # 50861 records
```

#### 2.5 Annotation from the command line

`vepyr annotate` annotates all 50,861 records with four workers and writes a BGZF-compressed VCF file. The `split-vep` plugin of `bcftools` then extracts the `Consequence` and `gnomADg_AF` fields from `CSQ` for the first three records:

```
vepyr annotate -i HG002_chr22.vcf.gz -o HG002_chr22.annotated.vcf.gz \
  --dir_cache vepyr_cache/116_GRCh38_ensembl \
  --fasta chr22.fa --fork 4
bcftools +split-vep HG002_chr22.annotated.vcf.gz \
  -f '%CHROM\t%POS\t%REF\t%ALT\t%Consequence\t%gnomADg_AF\n' | head -3
```

```
chr22  15221405  TC   T  intergenic_variant  0.09477
chr22  15236447  AAG  A  intergenic_variant  0.3741
chr22  15238452  C    T  intergenic_variant  0.522
```

#### 2.6 Annotation with Polars

`vepyr.annotate()` without `output_vcf` returns a Polars `LazyFrame`. The query below selects the same six fields as above, joining the per-consequence `Consequence` list into a string, limits the result to three rows and executes the query with the streaming engine:

```python
import polars as pl
import vepyr

lf = vepyr.annotate(
    "HG002_chr22.vcf.gz",
    "vepyr_cache/116_GRCh38_ensembl",
    reference_fasta="chr22.fa",
    workers=4,
    show_progress=False,
)
q = lf.select(
    "chrom", "start", "ref", "alt",
    pl.col("Consequence").list.join(","), "gnomADg_AF",
).limit(3)
print(q.collect(engine="streaming"))
```

```
shape: (3, 6)
+-------+----------+-----+-----+--------------------+------------+
| chrom | start    | ref | alt | Consequence        | gnomADg_AF |
| str   | u32      | str | str | str                | f32        |
+-------+----------+-----+-----+--------------------+------------+
| chr22 | 15221405 | TC  | T   | intergenic_variant | 0.09477    |
| chr22 | 15236447 | AAG | A   | intergenic_variant | 0.3741     |
| chr22 | 15238452 | C   | T   | intergenic_variant | 0.522      |
+-------+----------+-----+-----+--------------------+------------+
```

The result is identical to the command-line output. Polars pushes both the projection and the row limit into the vepyr scan, so that only the selected columns of the first three records are annotated.

#### 2.7 Annotation with plugins

Plugin caches are downloaded into a common root directory, one subdirectory per plugin; here only chromosome 22 of the ClinVar and AlphaMissense caches is fetched. The root is passed with `--plugin_cache_root`, and each `--plugin` selects a plugin, whose fields are appended to `CSQ` in the order given (Appendix A.2). With the `-d` option, `split-vep` writes one line per consequence; the first three consequences with both a ClinVar classification and an AlphaMissense prediction are:

```
for p in clinvar alphamissense; do
  vepyr download-plugin-cache --plugin $p --release 116 \
    --plugin_cache_root vepyr_plugin_cache --chrom 22
done
vepyr annotate -i HG002_chr22.vcf.gz -o HG002_chr22.plugins.vcf.gz \
  --dir_cache vepyr_cache/116_GRCh38_ensembl --fasta chr22.fa --fork 4 \
  --plugin_cache_root vepyr_plugin_cache --plugin clinvar --plugin alphamissense
bcftools +split-vep HG002_chr22.plugins.vcf.gz -d \
  -i 'ClinVar_CLNSIG!="." && am_class!="."' \
  -f '%POS\t%SYMBOL\t%Feature\t%ClinVar_CLNSIG\t%am_class\t%am_pathogenicity\n' \
  | head -3
```

```
17108319  IL17RA  ENST00000319363  Benign  likely_benign  0.0777
17108319  IL17RA  ENST00001133134  Benign  likely_benign  0.0777
17109290  IL17RA  ENST00000319363  Benign  likely_benign  0.0943
```

In Python, the same directory and plugins are passed to `vepyr.annotate()`. ClinVar fields hold one value per variant, whereas the AlphaMissense fields, like the other per-consequence fields, are lists with one element per consequence; exploding them yields one row per consequence, as with `split-vep -d`, and the query returns the same three rows:

```python
import polars as pl
import vepyr

lf = vepyr.annotate(
    "HG002_chr22.vcf.gz",
    "vepyr_cache/116_GRCh38_ensembl",
    reference_fasta="chr22.fa",
    workers=4,
    show_progress=False,
    plugin_cache_root="vepyr_plugin_cache",
    plugins=["clinvar", "alphamissense"],
)
per_csq = ["SYMBOL", "Feature", "am_class", "am_pathogenicity"]
q = (
    lf.select("start", *per_csq, "ClinVar_CLNSIG")
    .explode(per_csq, empty_as_null=True)
    .filter(pl.col("ClinVar_CLNSIG").is_not_null() & pl.col("am_class").is_not_null())
    .select("start", "SYMBOL", "Feature",
            "ClinVar_CLNSIG", "am_class", "am_pathogenicity")
    .limit(3)
)
print(q.collect(engine="streaming"))
```

```
shape: (3, 6)
+----------+--------+-----------------+----------------+---------------+------------------+
| start    | SYMBOL | Feature         | ClinVar_CLNSIG | am_class      | am_pathogenicity |
| u32      | str    | str             | str            | str           | f32              |
+----------+--------+-----------------+----------------+---------------+------------------+
| 17108319 | IL17RA | ENST00000319363 | Benign         | likely_benign | 0.0777           |
| 17108319 | IL17RA | ENST00001133134 | Benign         | likely_benign | 0.0777           |
| 17109290 | IL17RA | ENST00000319363 | Benign         | likely_benign | 0.0943           |
+----------+--------+-----------------+----------------+---------------+------------------+
```

Filtering and writing the result to Parquet or VCF are described in Section 4; Section 4.7 gives a whole-genome analysis that combines the core cache, plugin caches and files read from URLs.

### 3 Nextflow and nf-core

In addition to the command-line interface and the Python API (Sections 2 and 4), vepyr can be integrated into Nextflow pipelines. For this purpose, it is provided as two nf-core components (Table S5; Figure S2). The `vepyr/annotate` module wraps `vepyr annotate`: it takes one VCF file, a vepyr cache directory, the reference FASTA file with its index, an optional expected cache release and an optional plugin cache, and emits a BGZF-compressed annotated VCF file with its tabix index. The `vcf_annotate_vepyr` subworkflow adds two optional steps before annotation: normalisation of the input with the nf-core `bcftools/norm` module, which must be configured to split multi-allelic records without left-aligning indels (`--multiallelics -both --do-not-normalize`), and download of a pre-built cache from Hugging Face with the `huggingface/download` module, performed once and shared by all samples. Plugin caches are not downloaded: they are passed to both components as a local directory holding one subdirectory per plugin (Section 6).

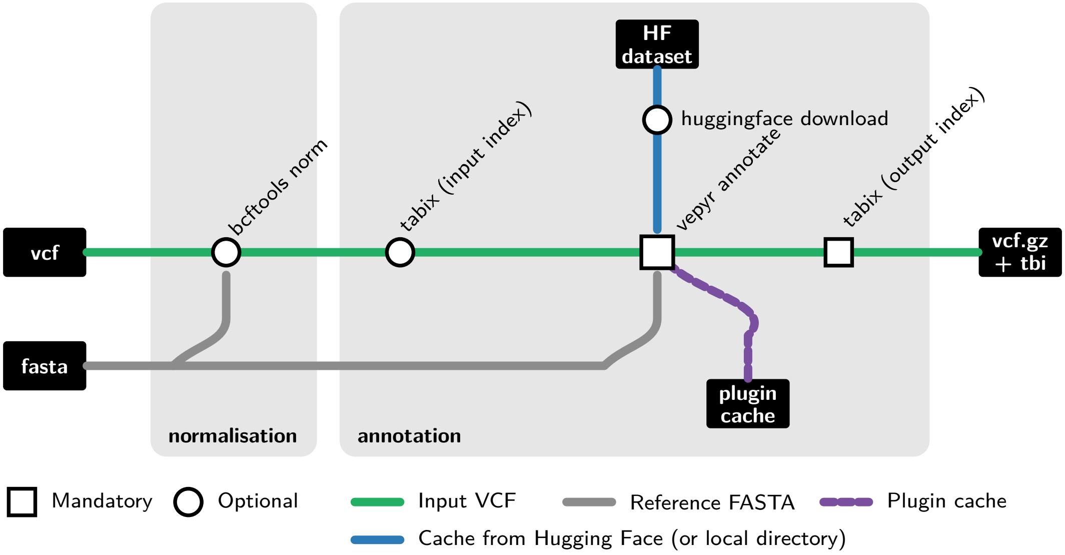

Figure S2: The nf-core `vcf_annotate_vepyr` subworkflow drawn as a metro map, after the nf-core pipeline diagrams; the input is indexed with `tabix` only if no index is supplied.

Each VCF file is processed as a single Nextflow task without splitting by chromosome; vepyr uses the CPUs allocated to the task as annotation workers (`--fork`). Additional options, such as plugin selection, are passed through `ext.args`. Docker and Singularity containers are provided for `linux/amd64` and `linux/arm64`, so the components run natively on x86-64 and ARM servers as well as on Apple Silicon. The module and the subworkflow are tested with nf-test (Section 9).

#### 3.1 Running the subworkflow

The commands in Listing S1 create a minimal pipeline in the directory of the quick start (Section 2), install the subworkflow with nf-core/tools and annotate the HG002 chromosome 22 records with the chromosome 22 cache; Nextflow and Docker are assumed to be installed. The listing fixes the versions with which it was run: nf-core/tools 4.1.0, Nextflow 26.04.6 (the Nextflow launcher starts the version named in `NXF_VER`) and, with `--sha`, the commit of nf-core/modules from which the subworkflow and its modules are taken. `nf-core subworkflows install` also installs the three modules used by the subworkflow and writes per-platform container configurations to `conf/`. The pipeline script (Listing S2) passes a local cache, no plugin cache, no normalisation and no Hugging Face dataset to the subworkflow; with a dataset identifier such as `'biodatageeks/vepyr_116_GRCh38_ensembl'` as the last argument, the complete cache is downloaded instead, and with `true` as the sixth argument, the input is normalised first. The configuration (Listing S3) enables Docker, publishes the annotated VCF file and its index to `results/` and, on arm64 hosts, selects the `linux/arm64` images; on x86-64 hosts, the `includeConfig` line is omitted. The output records are identical (md5) to those of VEP 116.0 `--everything` with the Ensembl cache.

Listing S1: Installing and running the `vcf_annotate_vepyr` subworkflow.

```
pip install nf-core==4.1.0
export NXF_VER=26.04.6
mkdir -p vepyr-nf/modules vepyr-nf/conf && cd vepyr-nf
printf 'repository_type: pipeline\n' > .nf-core.yml
# create main.nf, then install the subworkflow and the modules it uses
nf-core subworkflows install vcf_annotate_vepyr \
    --sha 26158711fff073dc363a93d192962119b5dec21e
# create nextflow.config, then run the pipeline
nextflow run main.nf --vcf ../HG002_chr22.vcf.gz --fasta ../chr22.fa \
    --cache ../vepyr_cache/116_GRCh38_ensembl
```

Listing S2: Pipeline script (`main.nf`).

```
include { VCF_ANNOTATE_VEPYR } from './subworkflows/nf-core/vcf_annotate_vepyr/main'

workflow {
    vcf = channel.of([[id: 'HG002'], file(params.vcf), file("${params.vcf}.tbi")])
    cache = channel.value([[id: 'ensembl'], file(params.cache, type: 'dir')])
    fasta = channel.value([[id: 'GRCh38'], file(params.fasta),
                           file("${params.fasta}.fai"), []])
    VCF_ANNOTATE_VEPYR(vcf, cache, fasta, 116, [[], []], false, '')
}
```

Listing S3: Pipeline configuration (`nextflow.config`).

```
docker.enabled = true
process {
    cpus = 4
    withName: 'VEPYR_ANNOTATE' { publishDir = 'results' }
}
// arm64 hosts only: images built for linux/arm64
includeConfig 'conf/containers_docker_arm64.config'
```

| Component | Pinned software |
| --- | --- |
| `vepyr/annotate` (module) | `bioconda::vepyr=0.11.0`, `htslib=1.24` |
| `vcf_annotate_vepyr` (subworkflow) | the `vepyr/annotate`, `bcftools/norm` and `huggingface/download` modules |

Table S5: nf-core components for vepyr (nf-core/modules, as of 2026-11-21).

### 4 Integrations with Polars/polars-bio, and pushdown optimizations

Without `output_vcf`, `vepyr.annotate()` returns a Polars `LazyFrame`. No annotation is performed until the frame is collected or written, and each evaluation starts a new annotation stream, so the same frame can be evaluated more than once. This section describes the frame, the parts of a query that reach the annotation engine, the Polars equivalents of `filter_vep` expressions and the output paths. The examples of Sections 4.2–4.6 were executed with vepyr 0.11.0 on chromosome 22 of HG002, using the inputs and the `ensembl` cache of the quick start (Section 2); Section 4.7 uses chromosomes 1–22. The performance of such queries is evaluated in Section 8.5.

#### 4.1 Installation

Polars is a dependency of vepyr. Writing a frame back to VCF uses polars-bio, which is installed with the `polars-bio` extra (Python 3.11 or later):

```
pip install "vepyr[polars-bio]==0.11.0"
```

#### 4.2 Frame layout

Each row of the frame is one retained input record (Section 1.3). The frame contains the variant columns (`chrom`, `start`, `end`, `id`, `ref`, `alt`, `qual`, `filter`), the `INFO` and `FORMAT` fields of the input, named by their VCF identifiers, the `most_severe_consequence` column, one column per `CSQ` field and seven columns taken from the cache without a `CSQ` counterpart (e.g. `dbsnp_ids`). Fields that VEP reports per consequence are lists with one element per `CSQ` entry, aligned with `Consequence`; fields that VEP repeats on every entry, such as the allele frequencies, are stored once per variant as scalars; and `Existing_variation`, `CLIN_SIG` and `PUBMED` hold the distinct values of the variant. Plugin fields, when a plugin cache is given, are appended as further columns, scalar or list according to whether the plugin is matched per variant or per consequence (Section 6.4). The schema is obtained without annotating any variant:

```python
import polars as pl
import vepyr

lf = vepyr.annotate(
    "HG002_chr22.vcf.gz",
    "vepyr_cache/116_GRCh38_ensembl",
    reference_fasta="chr22.fa",
    workers=4,
    show_progress=False,
)
schema = lf.collect_schema()
print(len(schema), "columns")
names = ["chrom", "start", "Consequence", "IMPACT", "SYMBOL",
         "SIFT", "gnomADg_AF", "CLIN_SIG"]
for name in names: print(f"{name:12s} {schema[name]}")
```

```
121 columns
chrom        String
start        UInt32
Consequence  List(String)
IMPACT       List(String)
SYMBOL       List(String)
SIFT         List(String)
gnomADg_AF   Float32
CLIN_SIG     List(String)
```

#### 4.3 Pushdowns

The frame is backed by a Polars IO plugin that receives Arrow batches from the annotation engine. The following parts of a query are passed to the engine and reduce the work performed:

- a row limit (`head()` or `limit()`), when the query has no other filter;
- a filter on `chrom`, `start` or `end`, which restricts the input before annotation; with an indexed input, only the requested regions are read;
- the selected columns, together with those read by a pushed-down filter: the HGVS computation, the lookup of co-located known variants and the other optional parts of `--everything` are performed only when a selected column requires them, and only the input fields and plugins that a query reads are parsed or looked up.

Plugins are selected as a whole: a query that reads one field of a plugin reads all fields of that plugin from the pages it needs. Pruning to individual plugin fields is planned (vepyr issue #294). Figure S3 shows how these reach the engine. All other filters are applied to each batch after annotation, which bounds memory but not the annotation work. In every case the result is identical to applying the same query to the fully annotated frame:

```python
import polars as pl
import vepyr

lf = vepyr.annotate(
    "HG002_chr22.vcf.gz",
    "vepyr_cache/116_GRCh38_ensembl",
    reference_fasta="chr22.fa",
    workers=4,
    show_progress=False,
)
region = (
    lf.filter((pl.col("chrom") == "chr22")
              & pl.col("start").is_between(20_000_000, 25_000_000))
      .select("chrom", "start", "ref", "alt", "SYMBOL", "IMPACT")
)
df = region.collect()
print(df.height, "variants")
full = (lf.select("chrom", "start", "ref", "alt", "SYMBOL", "IMPACT").collect()
          .filter(pl.col("start").is_between(20_000_000, 25_000_000)))
print("same as filtering after annotation:", df.equals(full))
```

```
5457 variants
same as filtering after annotation: True
```

Section 8.5.5 reports wall times for region pushdown and for queries that return all columns or selected columns.

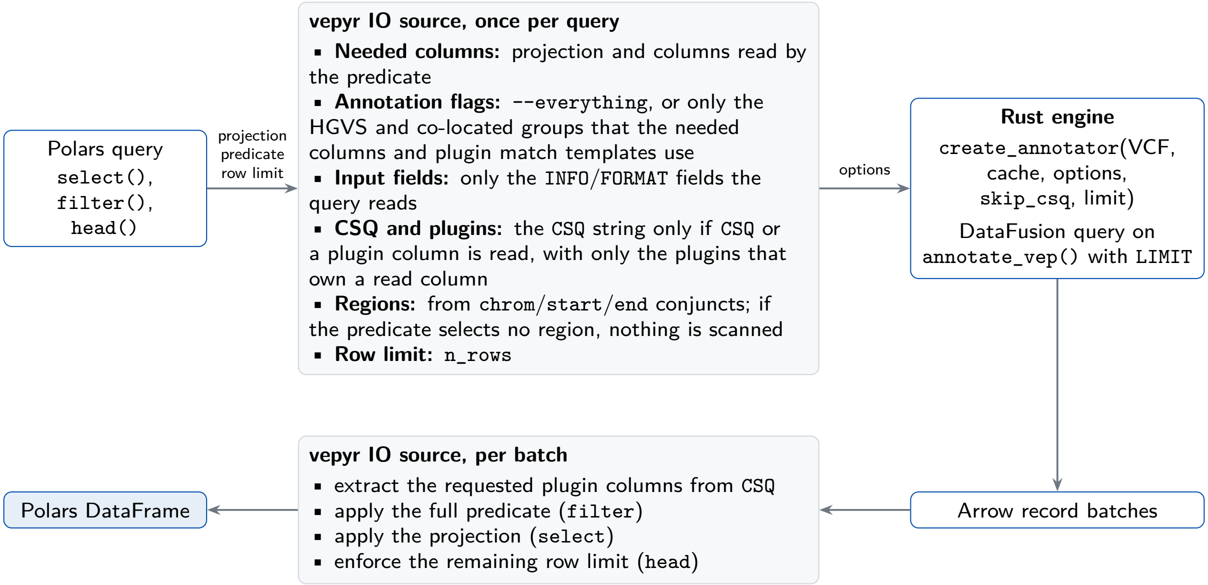

Figure S3: Polars query pushdown in vepyr 0.11.0: the IO source registered by `annotate()` receives the projection, the predicate and the row limit from the Polars optimiser, derives the engine options once per query and applies the full query to every Arrow batch. Revised from the vepyr architecture documentation after comparison with the source code.

#### 4.4 `filter_vep` expressions

Ensembl's `filter_vep` evaluates an expression for each `CSQ` entry and keeps a variant if any entry matches; with `--only_matched`, it also removes the entries that do not match. On the frame, the first case is a filter on the list columns, and the second a filter on the frame exploded to one row per entry. The operator `is` compares the whole value of a field, so an entry with `Consequence` `missense_variant&splice_region_variant` does not satisfy `Consequence is missense_variant`; `match` tests a case-insensitive regular expression, here a substring. Numeric comparisons on fields such as `SIFT` use the score in parentheses.

```python
import polars as pl
import vepyr

lf = vepyr.annotate(
    "HG002_chr22.vcf.gz",
    "vepyr_cache/116_GRCh38_ensembl",
    reference_fasta="chr22.fa",
    workers=4,
    show_progress=False,
)
# filter_vep --filter "IMPACT is HIGH": a variant is kept if any entry matches
high = lf.filter(pl.col("IMPACT").list.contains("HIGH"))
print(high.select(pl.len()).collect().item(), "variants")

# filter_vep --only_matched --filter "Consequence is missense_variant
# and SIFT < 0.05": one row per entry, then keep the matching entries
key = ["chrom", "start", "ref", "alt"]
per_entry = ["Feature", "Consequence", "SIFT"]
entries = lf.select(*key, *per_entry).explode(per_entry, empty_as_null=True)
sift = pl.col("SIFT").str.extract(r"\(([\d.]+)\)").cast(pl.Float64)
is_ = entries.filter((pl.col("Consequence") == "missense_variant") & (sift < 0.05))
match = entries.filter(pl.col("Consequence").str.contains("missense_variant")
                       & (sift < 0.05))
for name, df in [("is", is_.collect()), ("match", match.collect())]: print(
    name, df.height, "entries in", df.select(key).n_unique(), "variants")
```

```
61 variants
is 789 entries in 83 variants
match 983 entries in 108 variants
```

`filter_vep` from the VEP 116.0 container, applied with the same three expressions to the VCF file written by `vepyr annotate` in the quick start, returned the same variants and the same `CSQ` entries (identical sets) in all three cases. The same check was applied to every operator (Table S6); the 18 expressions used in the benchmarks are given in Appendix B.

Table S6: `filter_vep` operators and their Polars equivalents on the frame exploded to one row per `CSQ` entry, where `col` is `pl.col` and `num(c)` is the number `filter_vep` compares, i.e. the score in parentheses or the leading number of the value (`pl.coalesce(col(c).str.extract(r"\(([\d.]+)\)"), col(c).str.extract(r"^(-?[\d.]+)")).cast(pl.Float64)`). For every row, `filter_vep --only_matched` and the Polars expression returned the same `CSQ` entries of the same variants. For aliases, every listed form was run and gave the same result.

| Operator | `filter_vep` expression | Polars expression |
| --- | --- | --- |
| `is`, `=`, `eq` | `IMPACT is HIGH` | `col("IMPACT") == "HIGH"` |
| `!=`, `ne` | `BIOTYPE != protein_coding` | `col("BIOTYPE") != "protein_coding"` |
| `match`, `matches`, `re` | `Consequence match splice` | `col("Consequence").str.contains("(?i)splice")` |
| `regex` | `Consequence regex splice_d.*_variant` | `col("Consequence").str.contains("(?i)splice_d.*_variant")` |
| `<` | `SIFT < 0.05` | `num("SIFT") < 0.05` |
| `<=` | `SIFT <= 0.05` | `num("SIFT") <= 0.05` |
| `>` | `PolyPhen > 0.9` | `num("PolyPhen") > 0.9` |
| `>`, per-variant field | `gnomADg_AF > 0.99` | `col("gnomADg_AF") > 0.99` |
| `>`, field reference | `AFR_AF > #EUR_AF` | `col("AFR_AF") > col("EUR_AF")` |
| `exists`, `ex`, `defined`, field alone | `MANE_SELECT exists` | `col("MANE_SELECT").is_not_null()` |
| `not` | `not SYMBOL` | `col("SYMBOL").is_null()` |
| `and` | `IMPACT is MODERATE and SIFT match deleterious` | `(col("IMPACT") == "MODERATE") & col("SIFT").str.contains("(?i)deleterious")` |
| `or` | `Consequence match stop_gained or Consequence match frameshift` | `col("Consequence").str.contains("(?i)stop_gained") \| col("Consequence").str.contains("(?i)frameshift")` |
| parentheses | `(IMPACT is HIGH or IMPACT is MODERATE) and CANONICAL is YES` | `((col("IMPACT") == "HIGH") \| (col("IMPACT") == "MODERATE")) & (col("CANONICAL") == "YES")` |
| `in` list | `SYMBOL in CHEK2,NF2,SMARCB1` | `col("SYMBOL").is_in(["CHEK2", "NF2", "SMARCB1"])` |
| `in` file | `SYMBOL in genes.txt` | `col("SYMBOL").is_in(Path("genes.txt").read_text().split())` |

Two properties of `filter_vep` determine the Polars forms in Table S6: regular-expression operators match case-insensitively, hence `(?i)`, and its parser splits the filter string on spaces and parentheses and removes `^` from every word, so a pattern cannot contain these characters (`Consequence regex ^splice` is evaluated as `Consequence regex splice`).

#### 4.5 Beyond `filter_vep`: interval operations

`filter_vep` evaluates conditions on the annotation of each variant. Because vepyr returns the annotation as a Polars frame instead of reimplementing `filter_vep`, the frame can also be combined with data that are not part of the annotation, using Polars and the interval operations of polars-bio (`overlap`, `nearest`, `count_overlaps`, `coverage`). The example below flags rare variants with a protein-altering consequence that lie in segmental duplications, where short-read calls are less reliable; the regions are taken from the GIAB genome stratifications (v3.6):

```
GIAB=https://ftp-trace.ncbi.nlm.nih.gov/ReferenceSamples/giab/release
SEGDUPS=$GIAB/genome-stratifications/v3.6/GRCh38@all/SegmentalDuplications
curl -O $SEGDUPS/GRCh38_segdups.bed.gz
```

The annotated frame is restricted to rare variants (gnomAD genomes frequency below 1% or missing) with a `HIGH` or `MODERATE` consequence, with one row per variant and gene, and `overlap()` keeps the rows that intersect a segmental duplication:

```python
import polars as pl
import polars_bio as pb
import vepyr

lf = vepyr.annotate(
    "HG002_chr22.vcf.gz",
    "vepyr_cache/116_GRCh38_ensembl",
    reference_fasta="chr22.fa",
    workers=4,
    show_progress=False,
)
# rare variants with a HIGH or MODERATE consequence, one row per gene
coding = (
    lf.select("chrom", "start", "end", "ref", "alt", "SYMBOL", "IMPACT",
              "gnomADg_AF")
      .explode(["SYMBOL", "IMPACT"], empty_as_null=True)
      .filter(pl.col("IMPACT").is_in(["HIGH", "MODERATE"])
              & (pl.col("gnomADg_AF").is_null() | (pl.col("gnomADg_AF") < 0.01)))
      .unique(["chrom", "start", "ref", "alt", "SYMBOL"])
)
segdups = pb.scan_bed("GRCh38_segdups.bed.gz")   # GIAB stratification
hits = pb.overlap(coding, segdups, overlap_output="left", distinct_output=True)
per_gene = (
    hits.group_by("SYMBOL")
        .agg(variants=pl.struct("start", "ref", "alt").n_unique())
        .sort("variants", "SYMBOL", descending=[True, False])
)
print(per_gene.collect())
```

```
shape: (2, 2)
+---------+----------+
| SYMBOL  | variants |
| str     | u32      |
+---------+----------+
| RIMBP3C | 6        |
| PRODH   | 4        |
+---------+----------+
```

Of the 23 rare variants with a `HIGH` or `MODERATE` consequence on chromosome 22, 10 lie in segmental duplications. The same result is obtained from the VCF file written by `vepyr annotate` in the quick start with `bcftools +split-vep`, which writes one line per consequence, and `bedtools intersect` (bedtools 2.31.1, available from Bioconda), which takes the 0-based start written by `%POS0`:

```bash
bcftools +split-vep HG002_chr22.annotated.vcf.gz -d -c gnomADg_AF:Float \
  -i '(IMPACT="HIGH" || IMPACT="MODERATE") && (gnomADg_AF="." || gnomADg_AF<0.01)' \
  -f '%CHROM\t%POS0\t%END\t%SYMBOL\t%POS:%REF:%ALT\n' \
  | sort -u -k1,1 -k2,2n -k4,5 \
  | bedtools intersect -u -a - -b GRCh38_segdups.bed.gz \
  | cut -f4 | sort | uniq -c | sort -k1,1nr -k2,2
```

```
   6 RIMBP3C
   4 PRODH
```

polars-bio uses 1-based, closed intervals by default for all genomic file formats, including BED, whose

0-based starts are incremented on reading; 0-based, half-open intervals are used only when enabled explicitly, per reader with `use_zero_based=True` or globally with the `datafusion.bio.coordinate_system_zero_based` option. The coordinate system is recorded in the metadata of each frame; the vepyr frame is always 1-based, like the VCF positions, and `overlap()` raises an error when its two inputs use different coordinate systems. The same pattern applies to other interval data, e.g. a capture design, a gene panel defined by coordinates or a set of regulatory regions.

Table S7 gives the wall-clock times of example runs of the routes, from the input VCF file to the number of rare HIGH or MODERATE variants per gene within segmental duplications. The times are indicative and are not part of the benchmarks of Section 8. The polars-bio route annotates, filters and overlaps in a single process; the command-line routes write an annotated VCF file with vepyr or VEP, which `bcftools +split-vep` and `bedtools intersect` then process. The last row measures the command-line steps alone, on an annotated file. All routes return the per-gene counts shown above.

The runs were performed on the macOS system (Table S19) with vepyr 0.11.0, polars-bio 0.38.0, bcftools 1.21, bedtools 2.31.1 and the `ensembl` cache of release 116 for chromosome 22. The VEP row, which does not involve vepyr, was measured with the VEP Ensembl cache of release 116 (load average 5–10). Each route was run once before the measured runs.

| Route | Runs | Median (s) | Range (s) |
| --- | ---: | ---: | ---: |
| polars-bio: `annotate()`, filter, `overlap()` | 5 | 1.00 | 1.00–1.00 |
| vepyr (4 workers) + bcftools + bedtools | 5 | 2.68 | 2.66–2.68 |
| VEP (`--fork 3`) + bcftools + bedtools | 3 | 111.6 | 111.1–115.7 |
| bcftools + bedtools on an annotated VCF | 5 | 1.01 | 1.01–1.01 |

Table S7: Wall-clock time of example runs of the interval-overlap routes on chromosome 22 of HG002.

#### 4.6 Writing to Parquet and VCF

`collect()` holds the entire result in memory. A frame can instead be streamed to a Parquet file with `sink_parquet()`, with row groups of 5,000 rows, the default annotation buffer size (Section 8.4). With `skip_csq=False`, the frame carries the `CSQ` string and the per-record layout of the input (`_vcf_info_keys`, `_vcf_format_keys` and `_vcf_raw_info`), and polars-bio's `sink_vcf()` writes it back as a VCF file:

```python
import polars as pl
import polars_bio as pb
import vepyr

lf = vepyr.annotate(
    "HG002_chr22.vcf.gz",
    "vepyr_cache/116_GRCh38_ensembl",
    reference_fasta="chr22.fa",
    workers=4,
    show_progress=False,
    skip_csq=False,                   # keep CSQ so that a VCF can be written
)
high = lf.filter(pl.col("IMPACT").list.contains("HIGH"))
high.sink_parquet("high.parquet", row_group_size=5000)
pb.sink_vcf(high, "high.vcf")
print(pl.read_parquet("high.parquet").height, "variants written")
```

```
61 variants written
```

Each of the 61 records of `high.vcf` is byte-identical to the corresponding record of the VCF file written by `vepyr annotate` for the same input. The header is that of the input, followed by vepyr's provenance lines and the `CSQ` declaration. The record-layout columns must be retained in the frame for this to hold; a `select()` that drops them writes `INFO` keys in header order.

#### 4.7 Three tiers of annotation in a whole genome

Annotation sources change at different rates, and vepyr handles them with three mechanisms (Table S8): the core cache, which follows Ensembl releases; plugin caches, which follow their providers; and ad hoc sources, which a particular analysis needs and which are read from their URLs when the query runs, without a build step. We applied all three to the GIAB HG002 benchmark call set (NIST v4.2.1, chromosomes 1–22, 4,096,123 variants after decomposition) to ask which genes carry predicted loss-of-function variants in a healthy individual, whether selection against such variants is visible in a single genome, which clinically classified variants HG002 carries and from which parent, and how much of the MANE Select coding sequence of ClinGen disease genes falls within HG002 benchmark regions.

| Tier | Data used here | Updated | Mechanism |
| --- | --- | --- | --- |
| 1 Core cache | Ensembl 116: consequences, HGVS, MANE, gnomAD frequencies (incl. Ashkenazi Jewish) | with Ensembl releases | `build_cache()`; read by `annotate()` |
| 2 Plugin caches | ClinVar (2026-07-06), SpliceAI, AlphaMissense, CADD v1.7 | weekly to yearly | `build_plugin_cache()`; matched by `annotate()` |
| 3 Ad hoc sources | gnomAD v4.1 gene constraint; ClinGen gene–disease validity; Ensembl 116 GFF3; GIAB v3.6 stratifications; v4.2.1 benchmark regions of HG002 and both parents and VCFs of both parents | per analysis | read by URL with polars-bio (BED over HTTPS, VCF from S3) or Polars; joins, `overlap()`, `coverage()` |

Table S8: Tiers of annotation in the HG002 analysis. Tiers 1 and 2 took 180.6 s for 4,096,123 variants (vepyr 0.11.0, 8 workers, MacBook Air with Apple M2). Tier 3 comprised 12 files with 25.9 million records; reading them took 41.5 s in total.

The analysis is a single Python script; the listing shows its structure (abridged; the complete code is in `paper/hg002-tiered-annotation` of the vepyr repository):

```python
lf = vepyr.annotate("HG002_v4.2.1.split.vcf.gz", "vepyr_cache/116_GRCh38_ensembl",
                    reference_fasta=FASTA, workers=8,                     # tier 1
                    plugin_cache_root="vepyr_plugin_cache",              # tier 2
                    plugins=["clinvar", "alphamissense", "spliceai", "cadd"])
lf.select(*COLUMNS).sink_parquet("HG002.parquet")
mane = (pl.scan_parquet("HG002.parquet").with_row_index("vid")
          .explode(CSQ_LIST_COLUMNS, empty_as_null=True)
          .filter(pl.col("MANE_SELECT").is_not_null()).collect())
plof = mane.filter(pl.col("Consequence").str.contains(
    "stop_gained|frameshift_variant|splice_acceptor_variant|splice_donor_variant"))
# tier 3: read from the URLs when the query runs
segdups = pb.scan_bed(f"{GIAB_STRAT}/SegmentalDuplications/GRCh38_segdups.bed.gz")
benchmark = pb.scan_bed(HG002_BENCHMARK_BED)                 # HTTPS
father = pb.scan_vcf(f"s3://giab/release/AshkenazimTrio/{HG003_VCF}",
                     info_fields=[], format_fields=["GT"])
constraint = pl.scan_csv(GNOMAD_V41_CONSTRAINT_TSV, separator="\t", infer_schema=False)
in_segdup = pb.overlap(plof, segdups, overlap_output="left", distinct_output=True)
callable_bp = pb.coverage(mane_cds, benchmark)          # per CDS interval
```

**Loss of function.** Of 158 variants with a stop-gained, frameshift or canonical splice-site consequence in a MANE Select transcript, 57 in 52 genes pass filters drawn from all three tiers (Table S9) and 100 are removed (Figure S4a). A filter belongs to the tier whose data it uses. We call the variants that pass all filters high-confidence pLoF variants, in this operational sense only. The remaining 1, a frameshift in *ZNF778* whose transcript record gives no exon number, cannot be checked against the last-exon rule and is counted in neither group. Tier 1 removes premature stops in the last exon, which are predicted to escape nonsense-mediated decay, and alleles with a gnomAD frequency of at least 95%: the *FMO2*2* stop that inactivates *FMO2* in most humans and homozygous pairs of frameshifts in *SON* and *SLAIN1*, hence in cis, that restore the reading frame where GRCh38 carries a rare sequence. Tier 2 removes variants classified benign in ClinVar, such as *LPL* p.Ser474Ter (S447X), and canonical splice-site variants with a SpliceAI score below 0.2; splice-site variants without a SpliceAI score are kept (7 of the 57 that pass). Tier 3 removes variants in segmental duplications or low-mappability regions, such as the *KRT17* stop p.Lys262Ter, removed by the segmental-duplication filter alone, and premature stops covered by the 50-bp rule. Predicted loss-of-function (pLoF) variants are depleted from genes intolerant to loss of function. Of the 158 pLoF variants, 126 lie in genes with a loss-of-function observed/expected upper bound fraction (LOEUF) in gnomAD v4.1, and 12 of these (9.5%), common variants included, lie in the two lowest LOEUF deciles, against 71 of 288 rare synonymous variants (24.7%; $p = 2.9 \times 10^{-4}$; Figure S4b), which is consistent with purifying selection.

**Clinically classified variants and inheritance.** Among the HG002 benchmark calls with a MANE Select consequence, one variant is classified pathogenic or likely pathogenic in ClinVar with review criteria: *F11* p.Glu135Ter (Glu117Ter in legacy numbering), the Ashkenazi founder allele of factor XI deficiency, heterozygous in HG002. Its gnomAD v4.1 frequency is 1.85% in Ashkenazi Jewish samples and 0.063% overall, and the father's VCF, read from S3, shows that it was inherited from him. The parental VCFs resolve the origin of 9 of the 10 rare high-confidence pLoF variants (8 with a gnomAD frequency below 1% and 2 with no gnomAD frequency reported, which the analysis counts as rare). The only homozygous one, a 45-bp deletion of the *PEX5* exon 2 donor with no gnomAD frequency reported, is homozygous in both parents; an alternative in-frame donor 45 bp downstream could keep the reading frame, so it may not be a loss of function.

**Coverage of coding sequence by HG002 benchmark regions.** We used `coverage()` to measure the fraction of MANE Select coding sequence within HG002 benchmark regions for 2,328 autosomal genes with a Moderate, Strong or Definitive ClinGen gene–disease classification. In 85 of these genes, less than 90% of the coding sequence fell within benchmark regions (Figure S4c). These genes include *CBS*, whose MANE Select coding sequence lies in a falsely duplicated region of GRCh38. The ClinGen file changes daily; the file read here was accessed on 29 November 2026, and its SHA-256 is given in the README of `paper/hg002-tiered-annotation` in the archived release `paper-submission-v1`.

**Performance.** Annotation of the whole genome with the core cache and four plugin caches took 180.6 s; everything else, including reading the 12 files from their URLs, took 61.6 s, in one Python process and without intermediate VCF, BED or index files. Reading the 12 files, the parental VCFs included, took 41.5 s of this time, and the whole session, from the start of the script to the last result, took 243.6 s (vepyr 0.11.0 and polars-bio 0.38.0 on a MacBook Air with an Apple M2 and 24 GB of memory, on mains power). Changing a tier-3 question—another gene set, stratification or relative—changes a URL, not a cache.

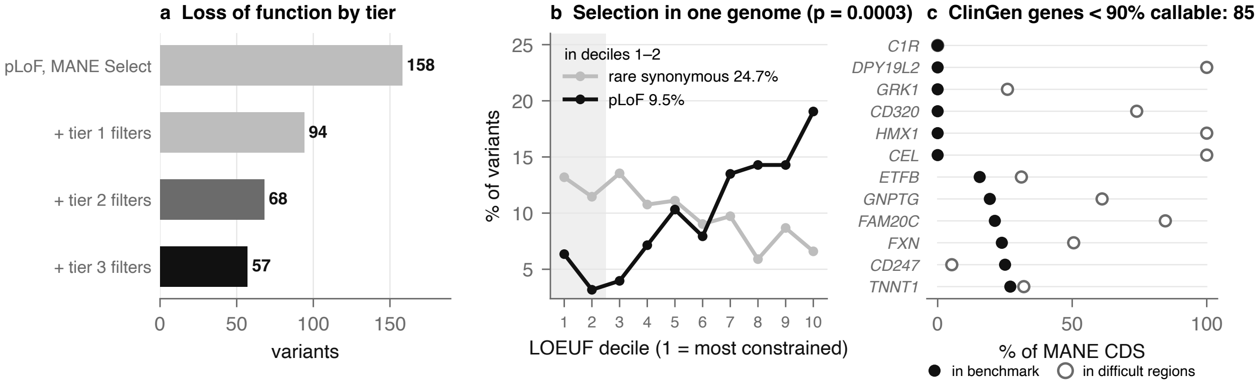

Figure S4: Three tiers of annotation in the HG002 genome. (a) Variants with a MANE Select pLoF consequence remaining after the filters of each tier. (b) Distribution of pLoF and rare synonymous variants across gnomAD v4.1 LOEUF deciles, each point the share of variants in one decile; the two most constrained deciles are shaded, and the legend gives the share of variants in them ($p$, Fisher's exact test). (c) The twelve ClinGen genes with the smallest share of MANE Select coding sequence in the HG002 benchmark regions, and the share in GIAB difficult regions.

| Tier | Step | Data | Rule | Flagged | Remaining |
| --- | --- | --- | --- | ---: | ---: |
| input | All variants | HG002 benchmark VCF (GIAB v4.2.1) | chromosomes 1–22, multiallelic records split | | 4,096,123 |
| 1 | Coding or splice-site | core cache: consequences, MANE Select | a coding or canonical splice-site consequence in the MANE Select transcript | | 20,725 |
| 1 | pLoF | core cache: consequences | a stop-gained, frameshift, splice-acceptor or splice-donor consequence | | 158 |
| 1 | Last exon | core cache: exon number | a stop-gained or frameshift variant lies in the last exon (or the only exon), so that the transcript is predicted to escape nonsense-mediated decay | 55 | |
| 1 | Reference allele rare | core cache: gnomAD frequencies | the alternate allele has a gnomAD frequency of at least 95%, so that GRCh38 carries the rare allele | 13 | 94 |
| 2 | SpliceAI | SpliceAI plugin cache | a canonical splice-site variant without a premature stop has a highest SpliceAI delta score below the cut-off[a]; variants without a score are kept | 3 | |
| 2 | ClinVar benign | ClinVar plugin cache | the variant is classified benign or likely benign, with no pathogenic or conflicting classification | 39 | 68 |
| 3 | 50-bp rule | Ensembl 116 GFF3, from its URL | the position of a stop-gained or frameshift variant (not of the stop codon it creates) lies within the last 50 bp of the penultimate exon, so that the transcript is predicted to escape nonsense-mediated decay | 4 | |
| 3 | Segmental duplication | GIAB stratification[b], from its URL | the variant overlaps a segmental duplication | 24 | |
| 3 | Low mappability | GIAB stratification[b], from its URL | the variant overlaps a low-mappability region | 10 | 57 |

Table S9: Loss-of-function variants of HG002 through the three tiers (Figure S4a). The selection of pLoF variants and the filters after it work on MANE Select records; a pLoF variant leaves at the first tier at which all its records are flagged (in this genome every pLoF variant has one record). A filter belongs to the tier whose data it uses. Flagged: pLoF variants flagged by the filter, out of all 158. Remaining: variants left after the step or, for the filters, after all filters of the tier, as in Figure S4a. The two columns do not subtract: a variant can be flagged by several filters, and the *ZNF778* frameshift, whose transcript record gives no exon number, cannot be checked against the last-exon rule and leaves at tier 1 without a flag. [a]0.2, the high-recall cut-off of SpliceAI. [b]GIAB v3.6 stratifications `GRCh38_segdups` and `GRCh38_lowmappabilityall`.

### 5 Cache building and layout

This section details panels C2–C4 of Figure 1 in the main text.

#### 5.1 Conversion of VEP caches to Parquet

Ensembl distributes the VEP offline cache as Perl `Storable`/`Sereal` files partitioned by chromosome and into 1 Mb regions. `build_cache()` reads these files directly through a DataFusion table provider and writes one Parquet file per chromosome for each record type (Table S10). The source cache is either downloaded from Ensembl or read from an existing local copy, and individual record types or chromosomes can be rebuilt separately. Because building a complete cache requires several hours of CPU time, prebuilt release 116 caches are provided (Section 5.2). Figure S5 shows the conversion; plugin caches are built by an analogous pipeline (Section 6).

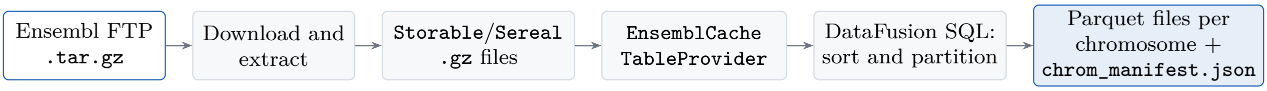

Figure S5: Conversion of the Ensembl VEP offline cache to the vepyr Parquet cache by `build_cache()`. The record types processed are known variants, transcripts, exons, translations, regulatory features and motif features. Adapted from the vepyr architecture documentation.

| Directory | Feeds these output fields | Columns | Size (merged) |
|---|---|---:|---:|
| `variation` | `Existing_variation`, population frequencies, `MAX_AF`, `CLIN_SIG`, `SOMATIC`, `PHENO`, `PUBMED` | 26 | 27.2 GiB |
| `transcript` | `Gene`, `Feature`, `SYMBOL`, `BIOTYPE`, `CANONICAL`, `MANE`, `TSL`, `APPRIS`, `CCDS`, `SOURCE` | 77 | 310 MiB |
| `exon` | `EXON`, `INTRON`, cDNA and CDS positions | 33 | 145 MiB |
| `translation_core` | protein position, amino acids, codons, `HGVSp`, `ENSP` | 10 | 379 MiB |
| `translation_sift` | `SIFT`, `PolyPhen` | 3 | 7.0 GiB |
| `regulatory` | regulatory consequences | 30 | 7 MiB |
| `motif` | motif consequences and fields (release 116 only) | 35 | 27 MiB |

Table S10: Contents of a converted cache (published merged cache, Table S11). VEP's translation record is split into two parts: core protein data and the substantially larger SIFT and PolyPhen predictions. Column counts include a 20-column provenance block recording the source files of each row (in `transcript`, `exon`, `regulatory` and `motif`).

Known variants account for most of each core cache (78% of the merged, 85% of the ensembl and 89% of the refseq cache). The merged cache approximately combines the transcript data of the ensembl and refseq caches, with a single shared copy of the known variants.

#### 5.2 Published caches

All core caches and all plugin caches except dbNSFP (Section 6) are publicly available as Hugging Face datasets under the `biodatageeks/` namespace: the core caches in Table S11 and the plugin caches in Table S15. Each dataset contains the exact output of `build_cache()` or `build_plugin_cache()`, stored as the Parquet file tree read by vepyr; no unpacking is required, and individual chromosomes can be downloaded separately. Each dataset card documents the sources, schema, output fields and licence. The caches are downloaded with `vepyr download-cache` and `vepyr download-plugin-cache`, or `download_cache()` and `download_plugin_cache()` in Python (Section 2); by default these fetch the revisions listed in the tables, and `--chrom` restricts the download to selected chromosomes.

#### 5.3 Building a cache locally

The example below builds the chromosome 22 part of an `ensembl` cache; it was executed with vepyr 0.11.0. Building a plugin cache from this cache is shown in Section 6.3. The core cache is

| Dataset | Contigs | Size | Revision | Licence |
| --- | ---: | ---: | --- | --- |
| `vepyr_116_GRCh38_ensembl` | 1,902 | 32.0 GiB | `02d7acf` | Ensembl |
| `vepyr_116_GRCh38_refseq` | 574 | 30.5 GiB | `2f78f96` | Ensembl |
| `vepyr_116_GRCh38_merged` | 1,905 | 35.1 GiB | `ac2c8ad` | Ensembl |

Table S11: Core caches published on Hugging Face, at the revisions pinned by vepyr 0.11.0 (Ensembl release 116, GRCh38). Each dataset is available at https://huggingface.co/datasets/biodatageeks/<name>; dataset names in the table are hyperlinks. “Contigs” is the number of chromosomes and other reference sequences with at least one Parquet file; the caches cover chromosomes 1–22, X, Y and MT together with unplaced and alternative sequences. “Revision” is the Hugging Face commit. The published plugin caches are listed in Table S15.

converted from a local copy of the Ensembl VEP release 116 offline cache (`local_cache`); without that argument, `build_cache()` downloads the cache from Ensembl. Omitting `chroms` builds all chromosomes. The output directory differs from the one used in Section 2, so that the downloaded and the locally built caches can be compared.

```python
import os
import vepyr

results = vepyr.build_cache(
    release=116,
    cache_dir="vepyr_build",
    cache_type="ensembl",
    local_cache=os.path.expanduser("~/vep_cache/homo_sapiens/116_GRCh38"),
    chroms=["22"],
)
for path, rows in results: print(f"{path}: {rows:,} rows")
```

```
vepyr_build/116_GRCh38_ensembl/variation/chr22.parquet: 15,148,238 rows
vepyr_build/116_GRCh38_ensembl/transcript/chr22.parquet: 14,947 rows
vepyr_build/116_GRCh38_ensembl/exon/chr22.parquet: 124,758 rows
vepyr_build/116_GRCh38_ensembl/translation_core/chr22.parquet: 9,111 rows
vepyr_build/116_GRCh38_ensembl/translation_sift/chr22.parquet: 3,687,886 rows
vepyr_build/116_GRCh38_ensembl/regulatory/chr22.parquet: 7,091 rows
vepyr_build/116_GRCh38_ensembl/motif/chr22.parquet: 18,874 rows
```

The number of rows and the schema of every file are identical to those of the published `vepyr_116_GRCh38_ensembl` dataset.

#### 5.4 Parquet metadata

Each core-cache Parquet file carries five key–value pairs in the Arrow schema metadata of its footer, and `translation_sift` files carry a sixth (Table S12). They describe the identity of the cache rather than individual rows, so they are read from the footer without decoding any data. Plugin cache files carry none of these keys; their provenance is recorded in the plugin cache’s `manifest.json` instead (Section 6).

Before annotating a chromosome, vepyr reads `bio.vep.cache_version` and `bio.vep.cache_source_type` from every file it needs and verifies that all values agree; missing, inconsistent or unsupported values abort the run with an error. The directory name is never used as a fallback, so a cache cannot be relabelled by renaming it, and the optional `expected_cache_version` argument can only confirm the embedded value, not supply a missing one. Only the files for the chromosomes being annotated are opened.

The SIFT and PolyPhen predictions of each protein position are stored as a binary value. In layout version 2, the amino acids, the predictions and the score indices of a position are stored as three consecutive arrays, and each score is stored as an integer index on a fixed grid (one byte for

| Key | Value (release 116) | Use |
| --- | --- | --- |
| `bio.vep.cache_version` | `116` | Ensembl VEP release of the source cache; checked before annotation (see below). |
| `bio.vep.cache_source_type` | `ensembl`, `refseq` or `merged` | Transcript set of the cache; selects the RefSeq-specific `CSQ` block and, for `merged`, the `SOURCE` field, and is required by `all_refseq` and `exclude_predicted`. |
| `bio.vep.cache_bam_edited` | `false` (`ensembl`), `true` (`refseq`, `merged`) | Taken from the `bam` entry of the Ensembl cache's `info.txt`; enables VEP's transcript-reference mode and its `GIVEN_REF`, `USED_REF` and `BAM_EDIT` fields. |
| `bio.coordinate_system_zero_based` | `false` | Positions are 1-based; used to reconcile cache and input VCF coordinates. |
| `bio.vep.chromosomes` | JSON list of contigs | Contigs present in the source cache for the record type; determines which contigs are converted, and in what order. |
| `bio.vep.sift_blob_version` | `2` (`translation_sift` only) | Layout of the SIFT and PolyPhen predictions (see below). |

Table S12: Arrow schema metadata stored in every core-cache Parquet file (release 116 caches). The `bio.vep.chromosomes` list holds 1,904 contigs for `variation`, `regulatory` and `motif` in all three cache types, and 1,904, 543 and 1,914 contigs for the transcript-derived record types of the `ensembl`, `refseq` and `merged` caches, respectively.

SIFT, on a 0.01 grid; two bytes for PolyPhen, on a 0.001 grid). The build fails if a score cannot be represented exactly, so the encoding is lossless; files without the key use the original layout of interleaved six-byte entries with a 32-bit floating-point score.

#### 5.5 Storage layout

For most input variants, vepyr must retrieve the known variants at the same position. The `variation` files are organised to minimise the amount of data read for this lookup, which is achieved by the following three properties of the storage layout:

- Frequency tiering. Let $F(p)$ be the largest global allele frequency of the known variants at position $p$ (0 if there are none), taken over the 1000 Genomes minor allele frequency (`minor_allele_freq`) and the per-allele frequencies in 1000 Genomes (`AF`), gnomAD genomes (`gnomADg`) and gnomAD exomes (`gnomADe`), with missing values counted as 0. A position $p$ of the cache is *warm* if

  $$\max\big(F(p-1),\ F(p),\ F(p+1)\big) \geq 0.01,$$

  and *cold* otherwise. Warm rows are written before cold rows, and each tier is sorted by position. Because variants called in a sample are predominantly common, most lookups are resolved within the warm tier, which is small and contiguous.

- Small indexed pages. Data are written in small pages (4 KiB target; approximately 1,024 rows per page in practice) with the Parquet page index enabled. The index stores the minimum and maximum position of each page and its offset in the file.

- No dictionary encoding. Dictionary encoding would require the dictionary page to be read before any individual row could be decoded. With zstd compression, files without dictionary encoding are also smaller.

#### 5.6 Lookup procedure

vepyr annotates variants in buffers of 5,000 by default. For each buffer, it

1. identifies, from the page index alone, the pages that may contain the buffer's positions, without reading any data;

2. reads only the `start` column of these pages and records the exactly matching rows;

3. reads the remaining columns for the matching rows only.

Adjacent reads are coalesced into larger requests. The matched rows are then subjected to allele matching as in VEP. Transcripts, exons and regulatory features are accessed differently: vepyr loads the required columns and identifies overlaps using an interval tree (COITree).

#### 5.7 Common storage format

Core annotation data and plugin data share the same Parquet layout. Consequently, any Parquet-compatible tool (Polars, DuckDB, DataFusion, Spark, pandas) can query the cache directly, for example to list the known variants within a gene, independently of vepyr.

### 6 Plugins

VEP plugins are Perl modules, each of which reads its own data file in a plugin-specific manner. vepyr replaces them with *plugin caches*: the plugin data are converted once into the same Parquet layout as the core cache, and their values are added to the output fields during annotation.

#### 6.1 Source manifests

Each plugin is described by a short TOML file, the *manifest*, which specifies

- the source file or files (TSV, CSV, Parquet, VCF, BED or GFF), their origin (`url`) and their MD5 checksums;
- an SQL query mapping the raw columns to position, alleles and values;
- whether positions are 1-based or 0-based;
- the matching key: position and alleles only, or additionally a per-consequence key such as the gene or the protein change;
- the allele comparison rule (exact or minimised; see below);
- the mapping of columns to output fields, and their order.

Listing S4 shows the manifest of the AlphaMissense plugin. The SQL query maps the columns of the source TSV file to the position (`start`, `end`), the allele string and the value columns; `allele_match` selects minimised allele comparison; and `[[match_column]]` restricts the values to consequences whose protein change, constructed from the consequence as `{ref_aa}{Protein_position}{alt_aa}`, equals the `protein_variant` column of the source. Adding a new data source therefore requires writing a manifest rather than code.

Listing S4: Manifest of the AlphaMissense plugin (`alphamissense.source.toml`, `biodatageeks/vepyr-plugins` v0.2.1; comments removed, source schema and field descriptions abridged).

```
plugin_name = "alphamissense"
coordinate_system = "1-based"
field_order = "alphabetical"
allele_match = "minimised"
ingest_sql = """
SELECT chrom,
       CAST(pos AS INT) AS start,
       CAST(pos AS INT) AS end,
       concat(ref, '/', alt) AS allele_string,
       protein_variant AS protein_variant,
       CAST(am_pathogenicity AS FLOAT) AS am_pathogenicity,
       am_class AS am_class
FROM plugin_alphamissense_src
"""

[[source]]
provider = "tsv"
path = "AlphaMissense_hg38.bgz.tsv.gz"
url = "https://storage.googleapis.com/dm_alphamissense/AlphaMissense_hg38.tsv.gz"
md5 = "9fd167735f16a1b87da6eb3e4c25fcb5"
index = "tabix"
  [source.csv]
  delimiter = "\t"
  has_header = false
  comment = "#"
  compression = "gzip"
  schema = [
```

```
    { name = "chrom", type = "Utf8" },
    { name = "pos", type = "Utf8" },
    # ... eight further columns
  ]

[[match_column]]
column = "protein_variant"
template = "{ref_aa}{Protein_position}{alt_aa}"

[[value_columns]]
column = "am_class"
csq_field = "am_class"
type = "Utf8"
description = "'Likely benign' if score < 0.34, ..."

[[value_columns]]
column = "am_pathogenicity"
csq_field = "am_pathogenicity"
type = "Float32"
description = "Continuous AlphaMissense score between 0 and 1 ..."
```

Manifests for all supported plugins are maintained in a public repository (`biodatageeks/vepyr-plugins`) and are referenced by plugin name and git tag.

#### 6.2 Plugin cache construction

`build_plugin_cache()` (Figure S6) retrieves the manifest at the requested tag, verifies the MD5 checksum of each source file, executes the SQL query chromosome by chromosome and writes one Parquet file per chromosome. Each plugin row inherits the frequency tier of the matching known variant in the core cache; rows without a match are assigned to the cold tier. Building a plugin cache therefore requires the `variation` files of the core cache. The resulting `manifest.json` records the requested tag, the git commit to which it resolved and, for each source file, its URL, expected and observed checksums, size and timestamps. Chromosomes are written to a staging area and published only if all source files are unchanged at the end of the build, which prevents a source file modified during the build from producing a partially updated cache.

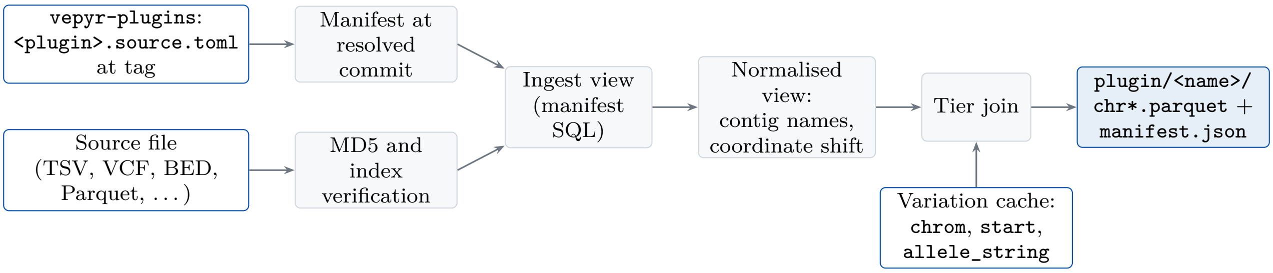

Figure S6: Construction of a plugin cache by `build_plugin_cache()`. Adapted from the vepyr architecture documentation.

#### 6.3 Building a plugin cache locally

The example below builds the chromosome 22 part of the ClinVar plugin cache with vepyr 0.11.0. The source file is the ClinVar weekly release of 2026-07-06 named in the manifest at tag `v0.2.1`, and the core cache is the one built in Section 5.3.

```
CLINVAR=https://ftp.ncbi.nlm.nih.gov/pub/clinvar/vcf_GRCh38/archive_2.0/2026
curl -O $CLINVAR/clinvar_20260706.vcf.gz
curl -O $CLINVAR/clinvar_20260706.vcf.gz.tbi
```

```python
import vepyr

results = vepyr.build_plugin_cache(
    "clinvar", "v0.2.1",
    source_path="clinvar_20260706.vcf.gz",
    cache_dir="vepyr_build/116_GRCh38_ensembl",
    plugin_cache_root="vepyr_plugin_build",
    chroms=["chr22"],
)
for chrom, rows, warm, cold in results: print(
    f"{chrom}: {rows:,} rows ({warm:,} warm, {cold:,} cold)")
```

```
chr22: 96,223 rows (2,701 warm, 93,522 cold)
```

The resulting `vepyr_plugin_build` directory is passed to `annotate()` as `plugin_cache_root` (or to `vepyr annotate` as `--plugin_cache_root`). The row and tier counts are identical to those of chromosome 22 in the published ClinVar plugin cache.

#### 6.4 Allele matching

Table S13 summarises how each plugin matches a variant. VEP's plugins do not apply a uniform allele comparison rule, so vepyr cannot use a single rule either. CADD, AlphaMissense and ClinVar compare alleles after removing bases shared by the reference and alternate alleles (*minimised*), whereas SpliceAI and dbNSFP compare alleles as written (*exact*). Under the minimised rule, vepyr first looks up the alleles as written and, only if no match is found, repeats the lookup with the minimised alleles. Because an incorrect rule would silently add or omit values, each manifest declares the rule used by the original plugin.

For example, a VCF record may describe a single-base substitution together with unchanged flanking bases, such as `REF=TTG`, `ALT=GTG` at position $p$. VEP leaves equal-length alleles unchanged, so the record is annotated as the allele pair `TTG/GTG` starting at $p$, whereas a per-base source such as the CADD SNV file stores the same change as `T/G` at $p$. Removing the bases shared by both alleles reduces `TTG/GTG` to `T/G` at $p$. Under the minimised rule, the first lookup with `TTG/GTG` finds nothing and the second lookup with `T/G` finds the CADD record, so its score is reported, as VEP's CADD plugin does. Under the exact rule, only `TTG/GTG` is looked up, so a SpliceAI or dbNSFP record stored as `T/G` is not reported, again in agreement with VEP. Applying the minimised rule to an exact plugin would therefore add values that VEP does not report, and applying the exact rule to a minimised plugin would omit values that it does.

#### 6.5 Variant-level and consequence-level fields

Some plugins provide a single value per variant (CADD, ClinVar), whereas others provide values that depend on the transcript or gene (Table S13). For these plugins, the variant is first looked up by position and alleles, and the value is then attached only to the consequences that satisfy the additional condition given in the table; SpliceAI, for example, stores one prediction per variant and gene, which is attached to the consequences of transcripts of that gene. PhenotypeOrthologous is matched by gene rather than by allele.

#### 6.6 Field ordering

VEP orders a plugin's fields alphabetically when the plugin is loaded with `--plugin`, and in declaration order when it is loaded with `--custom`. Each manifest records which convention applies: ClinVar uses declaration order, and the remaining five plugins use alphabetical order.

| Plugin | Lookup key | Additional condition per consequence | Allele matching | Variant types |
| --- | --- | --- | --- | --- |
| CADD | position and alleles | – (same value for all consequences) | minimised | SNVs and indels |
| SpliceAI | position and alleles | gene symbol of the transcript (`SYMBOL`) | exact | SNVs |
| AlphaMissense | position and alleles | protein change (missense only) | minimised | missense SNVs |
| ClinVar | position and alleles | – | minimised | all |
| dbNSFP | position and alleles | amino acid change | exact | SNVs |
| PhenotypeOrthologous | gene-span overlap | Ensembl gene identifier of the transcript | – | all |

Table S13: Variant matching by plugin. The lookup key selects the records of the plugin cache for a variant; the additional condition, where present, restricts the value to consequences that satisfy it, so that the value is attached to individual consequences rather than once per variant (Section 6.5); allele matching is described in the text. “Variant types” are those for which values can be returned: the SpliceAI source file contains only SNVs, the AlphaMissense data only missense SNVs, and VEP’s dbNSFP plugin accepts only single-base substitutions; CADD combines an SNV file with a file of indels.

#### 6.7 Plugin data sources

Table S14 lists the source data of each plugin cache and the number of records in each published cache; their sizes, genomic coverage and Hugging Face revisions are given in Table S15.

| Plugin | Source | Records |
| --- | --- | ---: |
| CADD | v1.7 SNVs and gnomAD r4.0 indels | 8.92 billion |
| SpliceAI | Ensembl 110 masked SNV, MANE transcripts (model v1.3.1) | 3.39 billion |
| AlphaMissense | hg38, 2023 release | 71.1 million |
| ClinVar | GRCh38 weekly release of 2026-07-06 | 4.44 million |
| PhenotypeOrthologous | Ensembl release 116 GFF3 | 16,404 |
| dbNSFP | user-supplied dbNSFP release | – |

Table S14: Source data of the plugin caches and number of records in each published cache.

| Dataset | Contigs | Size | Revision | Licence |
| --- | ---: | ---: | --- | --- |
| `vepyr_116_GRCh38_plugin_cadd` | 24 | 70.6 GiB | `bcfca1e` | CADD terms, non-commercial |
| `vepyr_116_GRCh38_plugin_spliceai` | 24 | 23.5 GiB | `7158a9c` | Illumina, non-commercial |
| `vepyr_116_GRCh38_plugin_alphamissense` | 25 | 0.5 GiB | `00558a8` | CC BY-NC-SA 4.0 |
| `vepyr_116_GRCh38_plugin_clinvar` | 25 | 0.1 GiB | `44b0029` | public domain (NCBI) |
| `vepyr_116_GRCh38_plugin_phenotypeorthologous` | 24 | $<$0.1 GiB | `08b9b2f` | Ensembl data, unrestricted |

Table S15: Plugin caches published on Hugging Face as of 2026-10-11, built against the release 116 variation data. The plugin caches cover chromosomes 1–22, X and Y, and MT where the source provides data; URLs, “Contigs” and “Revision” are as in Table S11. “Licence” gives the terms of the source data, which each cache inherits unchanged; licence names are hyperlinks. CADD, SpliceAI and AlphaMissense may be used for academic and non-commercial purposes only, and commercial use requires a licence from their authors. dbNSFP is distributed in an academic branch under CC BY-NC-ND 4.0 and a commercially licensed branch; neither permits redistribution of a converted copy, so the dbNSFP cache is built by the user (Section 6.3).

### 7 Data, versions and reproducibility

This section describes the data underlying all experiments in the main text and in this supplement: the concordance analysis with VEP (Section 9), the performance benchmarks (Section 8), the Polars experiments (Section 8.5), the comparison with vep-rs and fastVEP (Section 10) and the trio analysis (Section 4.7). It also describes the computing environments of these experiments; the machine used for the trio analysis is given in Table S8.

#### 7.1 Public datasets

The analyses use the following public datasets:

- variants and regions: the GIAB benchmarks of HG002–HG004 (v4.2.1) and the GIAB genome stratifications (v3.6) [4];
- caches: Ensembl release 116 [3] and the *vepyr* core and plugin caches [1], whose dataset cards on Hugging Face document the source data of each plugin cache; CADD, SpliceAI and AlphaMissense may be used for non-commercial purposes only, and dbNSFP may not be redistributed;
- gene-level data: gnomAD v4.1 gene constraint [5] and ClinGen gene–disease validity [2].

#### 7.2 Input variants

All experiments use the Genome in a Bottle HG002 (NA24385) benchmark call set, NIST v4.2.1, GRCh38, chromosomes 1–22, in the normalised form described in Table S16; the comparison with vep-rs and fastVEP (Section 10) additionally uses the ClinVar VCF of 2026-10-11. The same files were used as input to both tools. Listing S5 gives the complete preparation procedure.

| File | Content | Records |
| --- | --- | ---: |
| `HG002_GRCh38_1_22_v4.2.1_benchmark.vcf.gz` | GIAB release | 4,048,342 |
| `HG002_normalized.vcf.gz` | multi-allelic records decomposed into biallelic records (47,781 records split), without left-alignment; bgzip-compressed and tabix-indexed | 4,096,123 |
| `HG002_chr22.vcf.gz` | chromosome 22 records of the GIAB release, normalised in the same way | 50,861 |
| `HG002_chr1.vcf.gz` | chromosome 1 records of the GIAB release, normalised in the same way | 323,430 |

Table S16: Input variants. The normalised file and the single-chromosome files were produced with bcftools 1.21 (Listing S5), as in the quick start (Section 2); the records of each single-chromosome file are identical to those of the same chromosome in the normalised file. Since left-alignment was not applied, normalisation does not require the reference sequence.

Listing S5: Preparation of the input variants and the reference sequence.

```
GIAB=https://ftp-trace.ncbi.nlm.nih.gov/ReferenceSamples/giab/release/AshkenazimTrio
GIAB=$GIAB/HG002_NA24385_son/NISTv4.2.1/GRCh38
ENS=https://ftp.ensembl.org/pub/release-116
wget $GIAB/HG002_GRCh38_1_22_v4.2.1_benchmark.vcf.gz{,.tbi}
bcftools norm -m -both -o HG002_normalized.vcf \
    HG002_GRCh38_1_22_v4.2.1_benchmark.vcf.gz
bgzip HG002_normalized.vcf && tabix -p vcf HG002_normalized.vcf.gz
for c in chr22 chr1; do
  bcftools view -r $c -Ou HG002_GRCh38_1_22_v4.2.1_benchmark.vcf.gz \
    | bcftools norm -m -both -Oz -o HG002_$c.vcf.gz
  tabix -p vcf HG002_$c.vcf.gz
```

```
done

wget $ENS/fasta/homo_sapiens/dna/Homo_sapiens.GRCh38.dna.primary_assembly.fa.gz
gunzip Homo_sapiens.GRCh38.dna.primary_assembly.fa.gz
samtools faidx Homo_sapiens.GRCh38.dna.primary_assembly.fa
```

#### 7.3 Reference sequence

Both tools use the Ensembl release 116 GRCh38 primary assembly (Table S17), prepared as in Listing S5.

#### 7.4 Caches

VEP uses the Ensembl release 116 offline caches and vepyr the Parquet caches converted from them (Table S17).

#### 7.5 Plugin data

Plugin caches are built from the source files named in the manifests of the `vepyr-plugins` repository (Table S1), as described in Section 6.3. The VEP reference runs use the same source files through the corresponding VEP plugins.

#### 7.6 Data files

Table S17 lists the locations of the input data, caches and software images.

| Resource | Location |
| --- | --- |
| HG002 benchmark call set (NIST v4.2.1, GRCh38) | `ftp-trace.ncbi.nlm.nih.gov/ReferenceSamples/giab/release/AshkenazimTrio/HG002_NA24385_son/NISTv4.2.1/GRCh38/HG002_GRCh38_1_22_v4.2.1_benchmark.vcf.gz` |
| GRCh38 primary assembly (Ensembl 116) | `ftp.ensembl.org/pub/release-116/fasta/homo_sapiens/dna/Homo_sapiens.GRCh38.dna.primary_assembly.fa.gz` |
| VEP cache, RefSeq | `ftp.ensembl.org/pub/release-116/variation/indexed_vep_cache/homo_sapiens_refseq_vep_116_GRCh38.tar.gz` |
| VEP cache, merged | `ftp.ensembl.org/pub/release-116/variation/indexed_vep_cache/homo_sapiens_merged_vep_116_GRCh38.tar.gz` |
| vepyr Parquet caches | `huggingface.co/datasets/biodatageeks/vepyr_116_GRCh38_{merged,refseq}`; revisions in Table S11 |
| vepyr plugin caches | huggingface.co/datasets/biodatageeks/vepyr_116_GRCh38_plugin_<name>; revisions in Table S15 |
| VEP Docker image | `ensemblorg/ensembl-vep:release_116.0` (`linux/arm64` on macOS, `linux/amd64` on Linux) |

Table S17: Input data, caches and software images used in the performance benchmarks. The quick start and the examples use the `ensembl` cache (Table S11).

#### 7.7 VEP reference output

The reference output was generated with the official Docker image `ensemblorg/ensembl-vep:release_116.0`, run once per cache type over the complete normalised input with `--offline --cache --everything --hgvs --fasta`, with `--refseq` or `--merged` added for the corresponding caches. Run times without `--fork` are given in Table S20. The VEP header records the complete software and data versions (e.g. `ensembl-variation=116.2fb834b`, GENCODE 50, gnomAD v4.1, ClinVar 202509). References for the transcript-selection profiles are available for chromosomes 1 and 22, and plugin references are generated per chromosome. The chromosome 22 references stored in the vepyr repository are listed in Table S18.

Listing S6 shows the VEP invocation used both for the reference output and for the performance benchmarks. The container runs with the user and group of the caller and with `HOME=/tmp`; without these options, the processes started by `--fork` fail. The cache directory is mounted read-only, and `--merged` is replaced by `--refseq` for the RefSeq cache and omitted for the Ensembl cache. The transcript-selection references add one of the seven selection options (Section 1.6), together with `--pick_order biotype,rank,mane_select,tsl,canonical,appris,ccds,length`. The reference outputs were generated without `--fork`; the benchmark settings are given in Section 8.1.

Listing S6: VEP invocation used for the reference output and the benchmarks (merged cache).

```bash
D=$DATA_VEPYR_DIR                  # data directory
C=homo_sapiens_merged/116_GRCh38   # VEP cache
docker run --rm --user $(id -u):$(id -g) --env HOME=/tmp \
  -v $D/$C:/opt/vep/.vep/$C:ro \
  -v $D/input:/input:ro \
  -v $D/output/116:/output \
  ensemblorg/ensembl-vep:release_116.0 \
  vep --dir /opt/vep/.vep --cache --merged --offline --assembly GRCh38 \
      --input_file /input/HG002_normalized.vcf.gz \
      --output_file /output/HG002_annotated_wgs_everything_hgvs_merged.vcf \
      --vcf --force_overwrite --no_stats \
      --everything --hgvs \
      --fasta /input/Homo_sapiens.GRCh38.dna.primary_assembly.fa \
      --fork 7                     # benchmarks only: 1, 3 or 7
```

| File | Cache | Options added | Size (MiB) |
| --- | --- | --- | ---: |
| `ensembl.vcf.gz` | Ensembl | none | 21.5 |
| `merged.vcf.gz` | merged | `--merged` | 28.1 |
| `refseq.vcf.gz` | RefSeq | `--refseq` | 9.6 |
| `merged_pick_filter.vcf.gz` | merged | `--merged --pick` | 5.7 |
| `merged_pick_allele.vcf.gz` | merged | `--merged --pick_allele` | 5.7 |
| `merged_per_gene.vcf.gz` | merged | `--merged --per_gene` | 7.3 |
| `merged_pick_allele_gene.vcf.gz` | merged | `--merged --pick_allele_gene` | 7.3 |
| `merged_flag_pick.vcf.gz` | merged | `--merged --flag_pick` | 28.2 |
| `merged_flag_pick_allele.vcf.gz` | merged | `--merged --flag_pick_allele` | 28.2 |
| `merged_flag_pick_allele_gene.vcf.gz` | merged | `--merged --flag_pick_allele_gene` | 28.2 |

Table S18: VEP 116.0 reference outputs for chromosome 22 stored in `e2e-testing/golden/116/chr22/` of the vepyr repository. Each file holds the 50,861 records of `HG002_chr22.vcf.gz`, annotated with `--everything --hgvs` and the options shown; the seven transcript-selection references also use the `--pick_order` given above. Checksums and VEP versions are recorded in `manifest.json` in the same directory.

#### 7.8 vepyr invocation

All vepyr benchmarks call `vepyr.annotate` once per process, as shown in Listing S7, with the same normalised input, reference sequence and release 116 cache as VEP, and write uncompressed VCF output. After each run, the output records were counted; the count must equal 4,096,123 and is not part of the measured time (Section 8.1). Annotation with vepyr always corresponds to VEP `--everything --hgvs`, so no annotation options are passed. The concordance analysis (Section 9) uses the commands listed in Section 9.8.

Listing S7: vepyr invocation used in the performance benchmarks (`benchmark_vepyr_once.py`).

```python
import vepyr

vepyr.annotate(
    vcf="input/HG002_normalized.vcf.gz",
    cache_dir="cache/116_GRCh38_merged",     # or _refseq, _ensembl
```

```
    reference_fasta="input/Homo_sapiens.GRCh38.dna.primary_assembly.fa",
    workers=8,                               # 1, 2, 4 or 8
    compression="plain",
    output_vcf="output/HG002_annotated_wgs_everything_hgvs_vepyr_merged.vcf",
    preserve_record_layout=True,
)
```

#### 7.9 Computing environments

With the exception of the trio analysis (Table S8), the experiments were performed on two systems, a macOS laptop and a Linux workstation (Table S19); in each comparison, VEP and vepyr were run on the same system. Levels 1–4 of the validation (Section 9) are additionally run on GitHub-hosted runners (Figure S9).

| | macOS | Linux |
| --- | --- | --- |
| System | Apple MacBook Pro | Workstation |
| CPU | Apple M3 Max, 16 cores (12 performance, 4 efficiency), 16 threads | AMD Ryzen 9 5950X, 16 cores, 32 threads, up to 5.08 GHz |
| Memory | 64 GiB | 64 GiB |
| Storage | Internal SSD | Patriot P300 1 TB NVMe SSD (system, input, caches and output); Seagate Barracuda 2 TB HDD (ST2000DM008), archive of VEP outputs and logs |
| Operating system | macOS 15.7.9 (arm64) | Ubuntu 22.04.3 LTS, Linux kernel 6.8.0-138 (x86-64) |
| VEP runtime | Docker Desktop 29.6.2, native `linux/arm64` image, virtual machine with 16 vCPUs and 16.5 GiB of memory | Docker, `linux/amd64` image, run directly on the host |
| Python | 3.12.2 | 3.12.8 |
| vepyr | 0.11.0 | 0.11.0 |
| Polars, polars-bio | 1.44.2, 0.38.0 | 1.44.2, – |

Table S19: Computing environments.

### 8 Performance

This section compares the wall-clock time required by VEP and vepyr to annotate the complete HG002 genome (4,096,123 records) on two systems, and then evaluates the Polars integration on chromosome 22 (Section 8.5): end-to-end annotation and filtering, filtering alone, region pushdown and output column selection.

#### 8.1 Whole-genome benchmark protocol

Both tools annotated the same normalised input using the same release 116 cache, `--everything --hgvs` and the reference FASTA, and wrote uncompressed VCF output. Wall-clock time was measured for the entire process (`docker run` for VEP and the Python process for vepyr) and therefore includes start-up and output writing. It was measured with GNU `time -v` for VEP, with `/usr/bin/time -l` for vepyr on macOS and, for vepyr on Linux, by the benchmark runner of the vepyr repository, which records the wall time and peak resident set size of its child process. Each vepyr run was a new Python process that imported vepyr and called `vepyr.annotate`; the output records were counted after the measurement. Because VEP with `--fork N` runs $N$ worker processes and one parent process, runs were paired by total process count: VEP without `--fork` with vepyr using 1 worker, `--fork 1` with 2 workers, and so on. Each VEP configuration was run once. On both systems, vepyr was run on a recently restarted system with no other programs running (on macOS with Spotlight indexing disabled), after one discarded run with 8 workers, three times per configuration in the orders 8-4-2-1, 1-2-4-8 and 8-4-2-1 of the number of workers; the median is reported. A run during which memory was swapped to disk would have been repeated; no measured run swapped. Raw logs, checksums and exact commands are provided in `performance-tests/` in the vepyr repository.

#### 8.2 Whole-genome results

Table S20 summarises the results on the macOS and Linux systems described in Table S19. On both systems, vepyr 0.11.0 was run with the merged cache.

The speed-up is largest with one or two processes and decreases as the number of processes grows.

| Processes | VEP | VEP time (s) | vepyr | vepyr time (s) | Speed-up |
| ---: | :--- | :--- | :--- | :--- | ---: |
| *macOS, merged cache* | | | | | |
| 1 | no fork | 31,541 | 1 worker | 190.3 | 166× |
| 2 | `--fork 1` | 16,149 | 2 workers | 115.7 | 140× |
| 4 | `--fork 3` | 9,005 | 4 workers | 75.2 | 120× |
| 8 | `--fork 7` | 5,372 | 8 workers | 54.1 | 99× |
| *Linux, merged cache* | | | | | |
| 1 | no fork | 39,192 | 1 worker | 302.1 | 130× |
| 2 | `--fork 1` | 21,440 | 2 workers | 178.2 | 120× |
| 4 | `--fork 3` | 11,418 | 4 workers | 110.4 | 103× |
| 8 | `--fork 7` | 6,858 | 8 workers | 78.6 | 87× |

Table S20: Whole-genome annotation time of VEP 116.0 and vepyr (vepyr: median of three runs). Speed-up is the ratio of VEP time to vepyr time. “Processes” is the number of VEP processes (parent and workers) and of vepyr workers. Peak memory usage of vepyr was 4.1, 5.9, 6.7 and 9.2 GiB on macOS and 3.3, 4.7, 4.8 and 5.4 GiB on Linux with 1, 2, 4 and 8 workers.

#### 8.3 Parallelism within a chromosome

With multiple workers, each chromosome is partitioned into ranges that are annotated concurrently and reassembled in order (Section 9.7). Table S21 shows the effect on `HG002_chr22.vcf.gz` and `HG002_chr1.vcf.gz` (Table S16) with output to a Polars table, on the macOS system (Table S19).

| Input | Workers | Ensembl | Merged | RefSeq |
|---|---:|---:|---:|---:|
| chr22, 50,861 variants | 1 | 2.67 s | 3.30 s | 2.07 s |
| | 2 | 1.73 s | 2.07 s | 1.36 s |
| | 4 | 1.11 s | 1.31 s | 0.84 s |
| | 8 | 0.82 s | 1.04 s | 0.59 s |
| chr1, 323,430 variants | 1 | 13.18 s | 18.25 s | 12.94 s |
| | 2 | 7.95 s | 10.06 s | 7.48 s |
| | 4 | 5.20 s | 6.42 s | 4.82 s |
| | 8 | 3.09 s | 4.00 s | 2.75 s |

Table S21: Annotation time to a Polars table by number of workers and cache type (one run per configuration). All results were identical, row for row, to the single-worker result.

#### 8.4 Memory usage of output writers

Materialising the complete result in memory requires more memory than streaming it to a file. On chromosome 1 (323,430 variants, 1 worker, `ensembl` cache, vepyr 0.11.0, macOS, median of three runs), `collect()` reached a peak resident set size of 8.94 GiB, whereas streaming to Parquet with row groups of 5,000 rows reached 3.62 GiB, close to the 3.29 GiB of the VCF writer, without loss of throughput.

#### 8.5 Polars integration

##### 8.5.1 Setup

All measurements use `HG002_chr22.vcf.gz` (Table S16), the merged cache and the VEP image of Table S17, on the macOS system with the software of Table S19. Each configuration was executed once as a warm-up and then three times; tables report the median of the three runs. VEP and vepyr are paired by process count as in Section 8.1. The five plugin queries (P1–P5) add SpliceAI, CADD, AlphaMissense, dbNSFP and ClinVar. All vepyr measurements were made with vepyr 0.11.0. VEP and `filter_vep` were run on the same host with the same VEP image, cache and plugin data. In the filtering-only experiment, which does not involve vepyr, the Polars side was measured with polars-bio 0.38.0 on the stored VEP output of chromosome 22. For each of the 18 queries, vepyr 0.11.0 keeps the same variants, writes the same VCF records and gives the same values in every column as the earlier release whose results had been compared with `filter_vep`.

The 18 queries are referred to by identifiers: R1–R3 select genomic regions, Q1–Q10 filter on annotation fields of the cache, and P1–P5 filter on plugin fields. Their `filter_vep` and Polars expressions and the commands used on both sides are given in Appendix B.

##### 8.5.2 VEP annotation baseline

| Mode | `--fork` | Processes | Median (s) | Min (s) | Max (s) |
|---|---:|---:|---:|---:|---:|
| core | 0 | 1 | 560.8 | 545.4 | 607.1 |
| core | 1 | 2 | 279.8 | 277.4 | 287.2 |
| core | 3 | 4 | 151.7 | 150.0 | 151.8 |
| core | 7 | 8 | 83.4 | 83.4 | 86.2 |
| plugins | 0 | 1 | 1,148 | 1,130 | 1,164 |
| plugins | 1 | 2 | 613.5 | 609.4 | 619.1 |
| plugins | 3 | 4 | 326.3 | 321.0 | 327.1 |
| plugins | 7 | 8 | 180.9 | 176.0 | 181.4 |

Table S22: VEP 116.0 annotation of chr22 without filtering. Output with `--fork 1` and `--fork 3` is identical to that with `--fork 0`; the `--fork 7` output differs from it in 93 records, with and without plugins (Section 9.7).

##### 8.5.3 End-to-end comparison with VEP and `filter_vep`

VEP timings comprise VEP annotation of the whole of chr22 followed by `filter_vep`. vepyr executes annotation and the Polars filter as a single lazy query with three output modes (`collect`, `sink_vcf`, `sink_parquet`). Speed-ups are computed against the slowest of the three vepyr outputs.

| Query group | Queries | 1 proc. | 2 proc. | 4 proc. | 8 proc. |
|---|---:|---:|---:|---:|---:|
| region | 3 | 728× | 412× | 242× | 167× |
| region, sliced VEP | 3 | 4.4× | 4.6× | 3.4× | 3.1× |
| frequency | 2 | 164× | 122× | 117× | 95× |
| known variants | 2 | 166× | 123× | 116× | 95× |
| consequence | 5 | 168× | 124× | 118× | 96× |
| composite | 1 | 170× | 127× | 121× | 100× |
| plugin | 5 | 160× | 138× | 95× | 66× |

Table S23: Median speed-up of vepyr (slowest output) over VEP + `filter_vep` per query group and number of processes. The query groups are region (R1–R3), frequency (Q1–Q2), known variants (Q3–Q4), consequence (Q5–Q9), composite (Q10) and plugin (P1–P5). The “region” row compares against VEP annotating the whole of chr22 and therefore overstates the difference; the “region, sliced VEP” row (Table S24) provides the appropriate comparison.

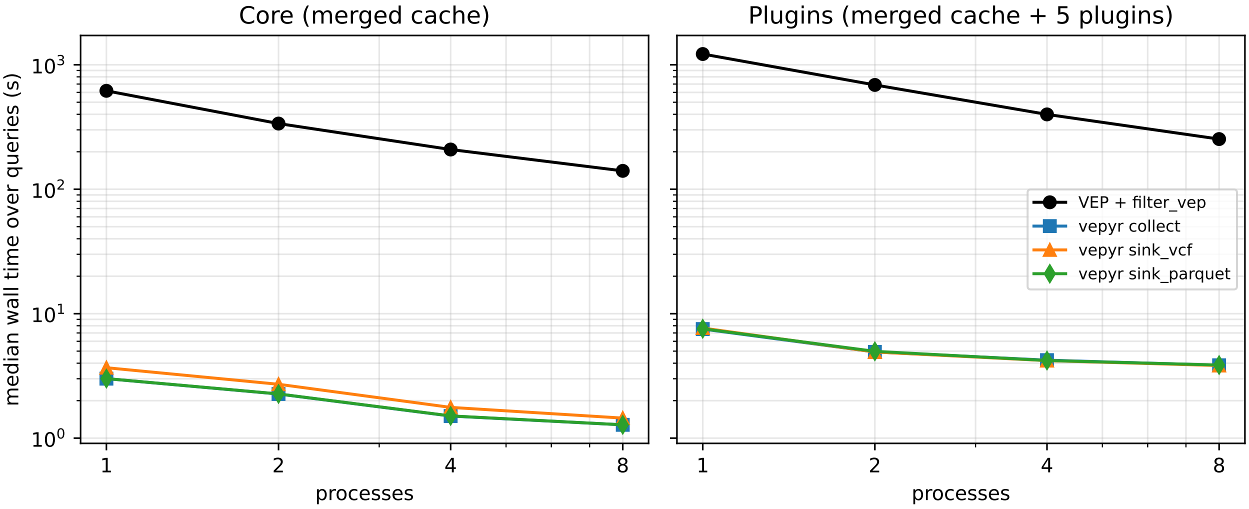

Figure S7: Wall-clock time versus number of processes (log scales), median over the queries in each panel, for VEP with `filter_vep` and for each of the three vepyr outputs.

| Query | Processes | VEP sliced (s) | VEP whole chr22 (s) | vepyr slowest (s) | Speed-up vs sliced |
| --- | ---: | ---: | ---: | ---: | ---: |
| R1 | 1 | 74.6 | 619.8 | 1.49 | 50.0 |
| R1 | 2 | 51.4 | 339.1 | 1.12 | 45.9 |
| R1 | 4 | 34.7 | 210.7 | 1.14 | 30.3 |
| R1 | 8 | 29.3 | 142.5 | 1.19 | 24.6 |
| R2 | 1 | 1.59 | 619.3 | 0.83 | 1.9 |
| R2 | 2 | 1.70 | 338.6 | 0.82 | 2.1 |
| R2 | 4 | 1.62 | 211.5 | 0.87 | 1.9 |
| R2 | 8 | 1.63 | 142.8 | 0.85 | 1.9 |
| R3 | 1 | 3.73 | 619.6 | 0.85 | 4.4 |
| R3 | 2 | 3.73 | 338.6 | 0.82 | 4.6 |
| R3 | 4 | 2.94 | 210.8 | 0.87 | 3.4 |
| R3 | 8 | 2.68 | 142.6 | 0.85 | 3.1 |

Table S24: Region queries R1–R3 compared with a VEP baseline that extracts the region with `bcftools view -t`, indexes the resulting VCF with `tabix`, then annotates and filters the extracted records.

Tables S25–S28 give per-query results for each number of processes; for R1–R3, see Table S24.

| Query | Processes VEP / vepyr | VEP + `filter_vep` (s) | collect (s) | sink_vcf (s) | sink_parquet (s) |
|---|---|---:|---:|---:|---:|
| R1 | 1 / 1 | 619.8 | 1.27 (490×) | 1.49 (416×) | 1.31 (472×) |
| R2 | 1 / 1 | 619.3 | 0.77 (807×) | 0.83 (747×) | 0.77 (802×) |
| R3 | 1 / 1 | 619.6 | 0.79 (783×) | 0.85 (728×) | 0.77 (804×) |
| Q1 | 1 / 1 | 617.7 | 3.18 (194×) | 3.78 (164×) | 3.17 (195×) |
| Q2 | 1 / 1 | 617.5 | 3.14 (197×) | 3.74 (165×) | 3.13 (197×) |
| Q3 | 1 / 1 | 615.8 | 3.12 (197×) | 3.73 (165×) | 3.12 (197×) |
| Q4 | 1 / 1 | 614.6 | 3.00 (205×) | 3.69 (167×) | 3.00 (205×) |
| Q5 | 1 / 1 | 615.3 | 3.08 (200×) | 3.68 (167×) | 3.04 (203×) |
| Q6 | 1 / 1 | 615.9 | 3.09 (199×) | 3.69 (167×) | 3.07 (200×) |
| Q7 | 1 / 1 | 633.8 | 3.01 (210×) | 3.69 (172×) | 3.01 (211×) |
| Q8 | 1 / 1 | 618.0 | 3.00 (206×) | 3.66 (169×) | 3.02 (205×) |
| Q9 | 1 / 1 | 616.9 | 2.99 (206×) | 3.67 (168×) | 2.99 (206×) |
| Q10 | 1 / 1 | 625.3 | 2.99 (209×) | 3.68 (170×) | 3.01 (208×) |
| P1 | 1 / 1 | 1,220 | 7.50 (163×) | 7.47 (163×) | 7.52 (162×) |
| P2 | 1 / 1 | 1,220 | 7.52 (162×) | 7.49 (163×) | 7.52 (162×) |
| P3 | 1 / 1 | 1,225 | 7.67 (160×) | 7.70 (159×) | 7.57 (162×) |
| P4 | 1 / 1 | 1,220 | 7.50 (163×) | 7.85 (155×) | 7.73 (158×) |
| P5 | 1 / 1 | 1,230 | 7.59 (162×) | 7.67 (160×) | 7.69 (160×) |

Table S25: End-to-end comparison: VEP with one process versus vepyr with one worker. Values in parentheses are speed-ups over VEP + `filter_vep`.

| Query | Processes VEP / vepyr | VEP + `filter_vep` (s) | collect (s) | sink_vcf (s) | sink_parquet (s) |
|---|---|---:|---:|---:|---:|
| R1 | 2 / 2 | 339.1 | 0.91 (373×) | 1.12 (302×) | 0.93 (365×) |
| R2 | 2 / 2 | 338.6 | 0.75 (451×) | 0.82 (412×) | 0.78 (433×) |
| R3 | 2 / 2 | 338.6 | 0.76 (448×) | 0.82 (413×) | 0.78 (432×) |
| Q1 | 2 / 2 | 336.7 | 2.35 (143×) | 2.76 (122×) | 2.39 (141×) |
| Q2 | 2 / 2 | 336.7 | 2.34 (144×) | 2.74 (123×) | 2.32 (145×) |
| Q3 | 2 / 2 | 337.0 | 2.32 (145×) | 2.74 (123×) | 2.31 (146×) |
| Q4 | 2 / 2 | 333.9 | 2.26 (148×) | 2.71 (123×) | 2.26 (148×) |
| Q5 | 2 / 2 | 335.9 | 2.28 (148×) | 2.73 (123×) | 2.28 (147×) |
| Q6 | 2 / 2 | 335.4 | 2.29 (147×) | 2.71 (124×) | 2.29 (146×) |
| Q7 | 2 / 2 | 353.1 | 2.27 (155×) | 2.71 (130×) | 2.28 (155×) |
| Q8 | 2 / 2 | 337.1 | 2.26 (149×) | 2.71 (124×) | 2.27 (149×) |
| Q9 | 2 / 2 | 335.0 | 2.24 (149×) | 2.70 (124×) | 2.24 (149×) |
| Q10 | 2 / 2 | 342.0 | 2.26 (151×) | 2.70 (127×) | 2.25 (152×) |
| P1 | 2 / 2 | 688.8 | 4.92 (140×) | 4.99 (138×) | 5.07 (136×) |
| P2 | 2 / 2 | 685.3 | 4.91 (140×) | 4.92 (139×) | 4.92 (139×) |
| P3 | 2 / 2 | 690.8 | 4.93 (140×) | 4.90 (141×) | 4.93 (140×) |
| P4 | 2 / 2 | 684.2 | 4.98 (137×) | 4.89 (140×) | 4.98 (137×) |
| P5 | 2 / 2 | 695.0 | 5.00 (139×) | 5.04 (138×) | 5.03 (138×) |

Table S26: End-to-end comparison: VEP `--fork 1` (2 processes) versus vepyr with 2 workers.

| Query | Processes VEP / vepyr | VEP + `filter_vep` (s) | collect (s) | sink_vcf (s) | sink_parquet (s) |
|---|---|---:|---:|---:|---:|
| R1 | 4 / 4 | 210.7 | 0.94 (223×) | 1.14 (184×) | 0.97 (217×) |
| R2 | 4 / 4 | 211.5 | 0.80 (263×) | 0.87 (244×) | 0.81 (262×) |
| R3 | 4 / 4 | 210.8 | 0.81 (260×) | 0.87 (242×) | 0.82 (256×) |
| Q1 | 4 / 4 | 208.4 | 1.54 (135×) | 1.79 (116×) | 1.53 (136×) |
| Q2 | 4 / 4 | 208.5 | 1.52 (137×) | 1.78 (117×) | 1.53 (136×) |
| Q3 | 4 / 4 | 207.5 | 1.53 (136×) | 1.77 (117×) | 1.52 (137×) |
| Q4 | 4 / 4 | 205.9 | 1.48 (139×) | 1.78 (116×) | 1.49 (139×) |
| Q5 | 4 / 4 | 207.0 | 1.51 (137×) | 1.76 (117×) | 1.51 (137×) |
| Q6 | 4 / 4 | 207.2 | 1.53 (136×) | 1.77 (117×) | 1.53 (136×) |
| Q7 | 4 / 4 | 224.9 | 1.51 (149×) | 1.78 (127×) | 1.51 (149×) |
| Q8 | 4 / 4 | 208.8 | 1.50 (139×) | 1.76 (118×) | 1.51 (138×) |
| Q9 | 4 / 4 | 207.5 | 1.48 (140×) | 1.76 (118×) | 1.48 (140×) |
| Q10 | 4 / 4 | 213.8 | 1.49 (143×) | 1.77 (121×) | 1.49 (143×) |
| P1 | 4 / 4 | 399.3 | 4.28 (93×) | 4.20 (95×) | 4.27 (94×) |
| P2 | 4 / 4 | 397.4 | 4.17 (95×) | 4.15 (96×) | 4.16 (95×) |
| P3 | 4 / 4 | 401.3 | 4.17 (96×) | 4.15 (97×) | 4.20 (95×) |
| P4 | 4 / 4 | 396.6 | 4.23 (94×) | 4.22 (94×) | 4.18 (95×) |
| P5 | 4 / 4 | 408.1 | 4.27 (96×) | 4.29 (95×) | 4.28 (95×) |

Table S27: End-to-end comparison: VEP `--fork 3` (4 processes) versus vepyr with 4 workers.

| Query | Processes VEP / vepyr | VEP + `filter_vep` (s) | collect (s) | sink_vcf (s) | sink_parquet (s) |
|---|---|---:|---:|---:|---:|
| R1 | 8 / 8 | 142.5 | 0.95 (151×) | 1.19 (120×) | 0.99 (145×) |
| R2 | 8 / 8 | 142.8 | 0.78 (184×) | 0.85 (169×) | 0.80 (180×) |
| R3 | 8 / 8 | 142.6 | 0.79 (181×) | 0.85 (167×) | 0.79 (181×) |
| Q1 | 8 / 8 | 140.6 | 1.33 (106×) | 1.49 (94×) | 1.31 (107×) |
| Q2 | 8 / 8 | 140.1 | 1.34 (105×) | 1.48 (95×) | 1.34 (105×) |
| Q3 | 8 / 8 | 138.1 | 1.30 (106×) | 1.45 (95×) | 1.29 (107×) |
| Q4 | 8 / 8 | 137.7 | 1.25 (110×) | 1.45 (95×) | 1.26 (109×) |
| Q5 | 8 / 8 | 138.5 | 1.28 (108×) | 1.45 (96×) | 1.29 (108×) |
| Q6 | 8 / 8 | 138.4 | 1.30 (106×) | 1.45 (96×) | 1.30 (106×) |
| Q7 | 8 / 8 | 158.1 | 1.28 (124×) | 1.47 (108×) | 1.27 (124×) |
| Q8 | 8 / 8 | 140.5 | 1.29 (109×) | 1.46 (96×) | 1.28 (109×) |
| Q9 | 8 / 8 | 139.0 | 1.26 (110×) | 1.44 (96×) | 1.27 (110×) |
| Q10 | 8 / 8 | 145.4 | 1.28 (114×) | 1.46 (100×) | 1.28 (114×) |
| P1 | 8 / 8 | 253.0 | 3.92 (65×) | 3.81 (66×) | 3.88 (65×) |
| P2 | 8 / 8 | 251.9 | 3.82 (66×) | 3.81 (66×) | 3.83 (66×) |
| P3 | 8 / 8 | 256.7 | 3.85 (67×) | 3.83 (67×) | 3.87 (66×) |
| P4 | 8 / 8 | 251.4 | 3.82 (66×) | 3.84 (65×) | 3.83 (66×) |
| P5 | 8 / 8 | 262.4 | 3.95 (66×) | 3.99 (66×) | 3.92 (67×) |

Table S28: End-to-end comparison: VEP `--fork 7` (8 processes) versus vepyr with 8 workers.

##### 8.5.4 Filtering only

This experiment applies `filter_vep` and the equivalent Polars expressions (via polars-bio) to the same VEP-annotated VCF file; annotation time is excluded.

| Query | Rows | `filter_vep` (s) | Polars (s) | Speed-up | Polars peak RSS (GiB) |
|---|---:|---:|---:|---:|---:|
| R1 | 5,457 | 60.9 | 0.92 | 66.4 | 0.53 |
| R2 | 60 | 64.3 | 0.83 | 77.8 | 0.40 |
| R3 | 131 | 60.7 | 0.83 | 73.0 | 0.41 |
| Q1 | 1,106 | 59.3 | 1.15 | 51.7 | 1.64 |
| Q2 | 1,246 | 60.6 | 1.15 | 52.7 | 1.64 |
| Q3 | 430 | 56.4 | 1.15 | 49.1 | 1.63 |
| Q4 | 2 | 56.9 | 1.15 | 49.7 | 1.53 |
| Q5 | 71 | 58.2 | 1.16 | 50.1 | 1.63 |
| Q6 | 443 | 56.8 | 1.15 | 49.5 | 1.63 |
| Q7 | 19 | 75.2 | 2.13 | 35.3 | 2.41 |
| Q8 | 33 | 59.6 | 2.13 | 28.0 | 2.39 |
| Q9 | 152 | 59.1 | 1.14 | 51.6 | 1.52 |
| Q10 | 5 | 63.2 | 2.62 | 24.1 | 2.37 |
| P1 | 73 | 74.7 | 1.34 | 55.8 | 2.30 |
| P2 | 5 | 76.6 | 1.35 | 56.8 | 2.29 |
| P3 | 16 | 78.0 | 3.39 | 23.0 | 3.10 |
| P4 | 3 | 70.8 | 1.34 | 52.8 | 2.31 |
| P5 | 1 | 83.2 | 4.74 | 17.5 | 3.08 |

Table S29: Wall time for filtering an annotated VCF with `filter_vep` and Polars, and peak resident set size (RSS) for Polars.

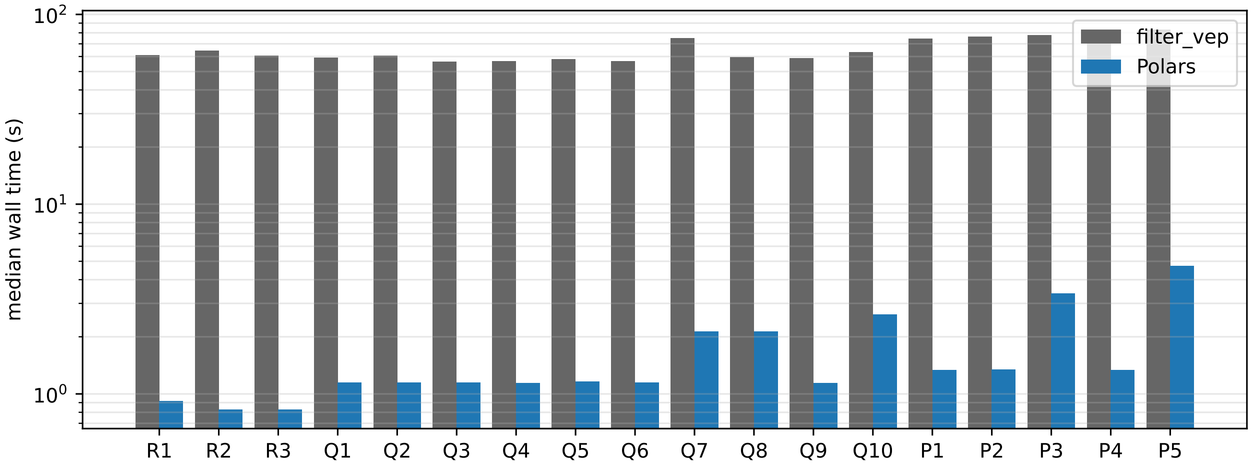

Figure S8: Wall-clock time per query for filtering only (log scale).

##### 8.5.5 Region pushdown and output column selection

For R1–R3 we timed the same region query with and without region pushdown (Section 4.3). For Q1–Q10 and P1–P5 we compared returning all columns with returning only the variant keys and the columns used by the query. Projection pushdown was enabled in both runs. These wall times include collecting the result in memory or writing it to Parquet.

| Query | Output | Without region pushdown (s) | With region pushdown (s) | Speed-up |
| --- | --- | ---: | ---: | ---: |
| R1 | collect | 3.16 | 1.25 | 2.5 |
| R1 | parquet | 3.08 | 1.27 | 2.4 |
| R1 | vcf | 3.82 | 1.46 | 2.6 |
| R2 | collect | 3.05 | 0.77 | 3.9 |
| R2 | parquet | 3.02 | 0.77 | 3.9 |
| R2 | vcf | 3.72 | 0.81 | 4.6 |
| R3 | collect | 3.02 | 0.78 | 3.9 |
| R3 | parquet | 3.04 | 0.75 | 4.0 |
| R3 | vcf | 3.83 | 0.86 | 4.4 |
| Query | Output | All columns (s) | Selected columns (s) | Speed-up |
| Q1 | collect | 3.13 | 1.48 | 2.1 |
| Q1 | parquet | 3.12 | 1.48 | 2.1 |
| Q2 | collect | 3.13 | 1.31 | 2.4 |
| Q2 | parquet | 3.20 | 1.30 | 2.5 |
| Q3 | collect | 3.23 | 1.01 | 3.2 |
| Q3 | parquet | 3.14 | 0.98 | 3.2 |
| Q4 | collect | 3.01 | 0.97 | 3.1 |
| Q4 | parquet | 3.00 | 0.97 | 3.1 |
| Q5 | collect | 3.08 | 1.86 | 1.7 |
| Q5 | parquet | 3.08 | 1.86 | 1.7 |
| Q6 | collect | 3.13 | 1.87 | 1.7 |
| Q6 | parquet | 3.12 | 1.86 | 1.7 |
| Q7 | collect | 3.06 | 1.89 | 1.6 |
| Q7 | parquet | 3.06 | 1.89 | 1.6 |
| Q8 | collect | 3.08 | 2.31 | 1.3 |
| Q8 | parquet | 3.06 | 2.31 | 1.3 |
| Q9 | collect | 3.04 | 1.86 | 1.6 |
| Q9 | parquet | 3.02 | 1.85 | 1.6 |
| Q10 | collect | 3.12 | 2.34 | 1.3 |
| Q10 | parquet | 3.05 | 2.33 | 1.3 |
| P1 | collect | 7.81 | 4.54 | 1.7 |
| P1 | parquet | 7.76 | 4.42 | 1.8 |
| P2 | collect | 7.66 | 2.71 | 2.8 |
| P2 | parquet | 7.83 | 2.72 | 2.9 |
| P3 | collect | 7.59 | 4.62 | 1.6 |
| P3 | parquet | 7.61 | 4.64 | 1.6 |
| P4 | collect | 7.59 | 2.69 | 2.8 |
| P4 | parquet | 7.62 | 2.74 | 2.8 |
| P5 | collect | 7.56 | 5.33 | 1.4 |
| P5 | parquet | 7.67 | 5.41 | 1.4 |

Table S30: Wall time and speed-up for region pushdown and output column selection with one worker.

| Query | Output | Without region pushdown (s) | With region pushdown (s) | Speed-up |
|---|---|---:|---:|---:|
| R1 | collect | 1.29 | 0.93 | 1.4 |
| R1 | parquet | 1.29 | 0.94 | 1.4 |
| R1 | vcf | 1.48 | 1.12 | 1.3 |
| R2 | collect | 1.27 | 0.77 | 1.6 |
| R2 | parquet | 1.29 | 0.77 | 1.7 |
| R2 | vcf | 1.49 | 0.83 | 1.8 |
| R3 | collect | 1.27 | 0.80 | 1.6 |
| R3 | parquet | 1.27 | 0.78 | 1.6 |
| R3 | vcf | 1.48 | 0.83 | 1.8 |
| Query | Output | All columns (s) | Selected columns (s) | Speed-up |
| Q1 | collect | 1.33 | 0.59 | 2.2 |
| Q1 | parquet | 1.31 | 0.59 | 2.2 |
| Q2 | collect | 1.35 | 0.56 | 2.4 |
| Q2 | parquet | 1.32 | 0.58 | 2.3 |
| Q3 | collect | 1.36 | 0.48 | 2.8 |
| Q3 | parquet | 1.33 | 0.46 | 2.9 |
| Q4 | collect | 1.27 | 0.46 | 2.7 |
| Q4 | parquet | 1.28 | 0.46 | 2.8 |
| Q5 | collect | 1.30 | 0.75 | 1.7 |
| Q5 | parquet | 1.31 | 0.75 | 1.7 |
| Q6 | collect | 1.31 | 0.75 | 1.7 |
| Q6 | parquet | 1.32 | 0.76 | 1.7 |
| Q7 | collect | 1.30 | 0.80 | 1.6 |
| Q7 | parquet | 1.30 | 0.81 | 1.6 |
| Q8 | collect | 1.30 | 0.90 | 1.4 |
| Q8 | parquet | 1.30 | 0.89 | 1.5 |
| Q9 | collect | 1.28 | 0.76 | 1.7 |
| Q9 | parquet | 1.27 | 0.76 | 1.7 |
| Q10 | collect | 1.30 | 0.99 | 1.3 |
| Q10 | parquet | 1.30 | 1.00 | 1.3 |
| P1 | collect | 3.90 | 1.40 | 2.8 |
| P1 | parquet | 3.93 | 1.43 | 2.7 |
| P2 | collect | 3.87 | 0.98 | 3.9 |
| P2 | parquet | 3.86 | 0.98 | 4.0 |
| P3 | collect | 3.92 | 1.55 | 2.5 |
| P3 | parquet | 3.93 | 1.53 | 2.6 |
| P4 | collect | 3.85 | 1.02 | 3.8 |
| P4 | parquet | 3.88 | 1.01 | 3.8 |
| P5 | collect | 3.97 | 1.83 | 2.2 |
| P5 | parquet | 3.90 | 1.83 | 2.1 |

Table S31: Wall time and speed-up for region pushdown and output column selection with eight workers.

### 9 Validation

The objective of vepyr is output identical to that of VEP, not merely similar to it. Concordance is assessed at four levels, from rapid checks on every code change to the nf-core tests, and in a separate whole-genome comparison that is run on demand. Table S32 summarises these levels, and the following subsections describe them in detail.

| Level | Scope | Pass criterion | Trigger |
|---|---|---|---|
| 1. Unit tests | Python and Rust unit tests (Table S33), linting, wheel builds for Linux, macOS and Windows | all tests pass | every pull request and release |
| 2. Tests ported from VEP | 205 named tests (70 inputs) derived from the VEP test suite | output identical to VEP | on demand for pull requests; every release |
| 3. Chromosome 22 | HG002 chr22 (50,861 records), VEP 116.0, 10 profiles | output identical to VEP | on demand for pull requests; every release |
| 4. nf-core | Nextflow module (4 tests) and subworkflow (10 tests) | nf-test snapshots match | every pull request and release |
| Whole genome | HG002 chr1–22 (4,096,123 records), VEP 116.0, 3 cache types | output identical to VEP | on demand |
| ClinVar | ClinVar chr1–22, X, Y and MT (4,593,372 records), VEP 116.0, merged cache | output identical to VEP except one record with `CLIN_SIG` values in a different order (Section 10) | on demand |

Table S32: Test levels. Levels 2–4 test the wheel built from the code under review rather than a published release.

#### 9.1 Definition of concordance

The comparison script (`run_comparison.py`) annotates the input with vepyr, extracts the corresponding subset of the VEP reference and compares the two VCF files in one of two modes. The *field* mode compares every `CSQ` field of every record and classifies discrepancies by cause. The stricter *md5* mode hashes the record lines of each file and compares the resulting digests, computed in two variants. The *strict* hash is computed over the bytes as written. The *canonical* hash first normalises differences that do not affect annotation: the representation of `QUAL`, the order of `INFO` and `FORMAT` keys, and `FORMAT` keys absent from all samples. Header lines describing the run itself (time, paths, tool versions) necessarily differ and are excluded from the header hash. All results reported below use the strict hash; the annotated records are therefore byte-identical.

#### 9.2 Level 1: unit tests

Each pull request runs the level 1 jobs of Table S32, together with quick checks of the level 2 test tooling that do not require a cache download. The annotation engine is tested separately, in the continuous integration of its own repository. Table S33 gives the size of each suite at the versions cited in this work.

#### 9.3 Level 2: tests ported from VEP

All 2,103 assertions in the 51 test files of the VEP 116 source (`t/*.t`) were reviewed. The majority (1,537) test VEP's internal Perl objects or options outside the scope of vepyr and cannot be expressed as a comparison of VCF output; each exclusion is documented together with its rationale. The remaining 566 assertions correspond to properties observable in the output, and 205 named tests over 70 small input VCF files have been derived from them to date. Each input is annotated by VEP 116

| Suite | Version | Tests |
| --- | --- | ---: |
| vepyr, Python (`pytest`) | vepyr `0.11.0` | 2,656 |
| vepyr, Rust bindings (`cargo test`) | vepyr `0.11.0` | 4 |
| `datafusion-bio-function-vep`, Rust (`cargo test`) | `datafusion-bio-functions v0.27.1` | 1,677 |

Table S33: Unit test suites. Counts are the tests collected by `pytest` and run by `cargo test` in the continuous integration of the given tags; the 2,656 Python tests comprise 1,928 test functions in 56 files, expanded by parametrisation. `datafusion-bio-functions v0.27.1` is the engine version pinned by vepyr 0.11.0; 1,645 of its 1,677 tests are built without the optional `cache-builder` feature.

(`ensemblorg/ensembl-vep:release_116.2`, the version pinned for these tests, with the release 116 cache; stored as the expected output) and by vepyr, and the two outputs must be identical. With vepyr 0.11.0, 204 tests pass and one is skipped, because symbolic deletions (<DEL> with `END`) are not yet supported. The test runner downloads the merged cache and reference at the Hugging Face revisions pinned in `porting-tests/PINS.toml`, so that subsequent cache uploads cannot affect the result.

#### 9.4 Level 3: chromosome 22

Each run compares vepyr with VEP 116.0 on the 50,861 chromosome 22 records under ten profiles: the three cache types (`ensembl`, `merged`, `refseq`) and seven transcript-selection options (Section 1.6) on the merged cache. The expected outputs, their checksums and the VEP versions used to generate them are stored in `e2e-testing/golden/116/chr22/manifest.json`.

#### 9.5 Level 4: nf-core

The `vepyr/annotate` module and the `vcf_annotate_vepyr` subworkflow are tested with nf-test in a container built from the code under review. The tests cover annotation with and without an index, with and without normalisation, a cache downloaded from Hugging Face and shared across samples, and the expected failures when the FASTA file or the cache is missing.

#### 9.6 Whole-genome comparison

The whole-genome comparison extends level 3 to all 22 autosomes for each cache type (Table S34). For each of the three cache types, all 4,096,123 records were byte-identical to the VEP 116.0 output on every chromosome. The plugin comparisons, performed against a VEP reference generated with the same plugins, were likewise concordant on every chromosome. The transcript-selection profiles were compared on chromosomes 1 and 22 (Section 7.7) and were concordant on both. The comparison is now available on demand on a self-hosted Linux runner (`/parity-wgs`), using the caches and references pinned in `e2e-testing/golden/wgs-manifest.json`. `/parity-wgs` also annotates the ClinVar VCF of 2026-10-11 (chromosomes 1–22, X, Y and MT) with the merged cache (last row of Table S34); the comparison by record is in Table S35: 4,593,371 of 4,593,372 records are byte-identical, and the remaining record differs only in the order of its `CLIN_SIG` values.

#### 9.7 Additional concordance checks

Output does not depend on the number of workers (Table S21). On chromosome 22, the output of vepyr 0.11.0 with 8 workers and the merged cache was identical to the single-process VEP output for all 50,861 records. In contrast, the VEP output with `--fork 7` (merged cache) differed from its single-process output in 93 records, in each of which `HGNC_ID` was empty; this discrepancy originates in VEP rather than in vepyr. It is listed among the known bugs of VEP (`--fork` with `--merged`), with the recommendation not to combine the two options when `HGNC_ID` is needed. With a region filter, every result was identical to the whole-chromosome result filtered subsequently in Polars, for all three cache types. All 18 Polars queries of Appendix B returned the same records as `filter_vep`.

| Profile | Chromosomes | Records | Matching | vepyr |
| --- | --- | ---: | ---: | --- |
| `ensembl` | 1–22 | 4,096,123 | 22/22 | 0.11.0 |
| `merged` | 1–22 | 4,096,123 | 22/22 | 0.11.0 |
| `refseq` | 1–22 | 4,096,123 | 22/22 | 0.11.0 |
| `merged` + 5 plugins[a] | 1–22 | 4,096,123 | 22/22 | 0.11.0 |
| `merged` + PhenotypeOrthologous | 1–22 | 4,096,123 | 22/22 | 0.11.0 |
| 7 transcript-selection profiles[b] | 1, 22 | 374,291 each | 2/2 each | 0.11.0 |
| `merged`, ClinVar[c] | 1–22, X, Y, MT | 4,593,372 | 25/25 | 0.11.0 |

Table S34: Concordance with VEP 116.0 on HG002 and, in the last row, on ClinVar (strict md5 over all record lines) with the release 116 caches. The HG002 rows were obtained with the comparison script of `/parity-wgs` and the 0.11.0 release from PyPI; “Matching” is the number of chromosomes whose record lines are byte-identical. [a]CADD, SpliceAI, AlphaMissense, ClinVar and dbNSFP. [b]As in level 3 (Section 9.4). [c]The ClinVar VCF of 2026-10-11, compared by `/parity-wgs` with a wheel built from the source code of release 0.11.0; the `CLIN_SIG` groups that VEP writes in a non-deterministic order in one record are sorted before the comparison.

#### 9.8 Test execution

The following commands run levels 2 and 3 locally; complete instructions are given in `e2e-testing/README.md` and `porting-tests/README.md`.

```
# Level 3: compare with VEP on chr22 (strict and canonical md5); the input,
# reference and VEP outputs are downloaded first
cd e2e-testing
uv run python scripts/download_chr22.py --work-dir work
export DATA_VEPYR_DIR=$PWD/work
for profile in merged merged_pick_allele; do
  uv run python scripts/run_comparison.py --release 116 --profile $profile \
      --chroms 22 --vcf work/input/input_chr22.vcf.gz \
      --fasta work/input/chr22.fa.gz --output-dir work \
      --comparison-mode md5 --md5-mode both --bgzf --no-normalize
done

# Level 2: tests ported from VEP, against a given vepyr version
cd ../porting-tests
./run_tests 0.11.0
```

A release is published by a GitHub Actions workflow that runs all four levels on the release commit, builds the source distribution in addition to the wheels, and uploads the package to PyPI and creates the GitHub release only after all jobs have passed (Figure S9).

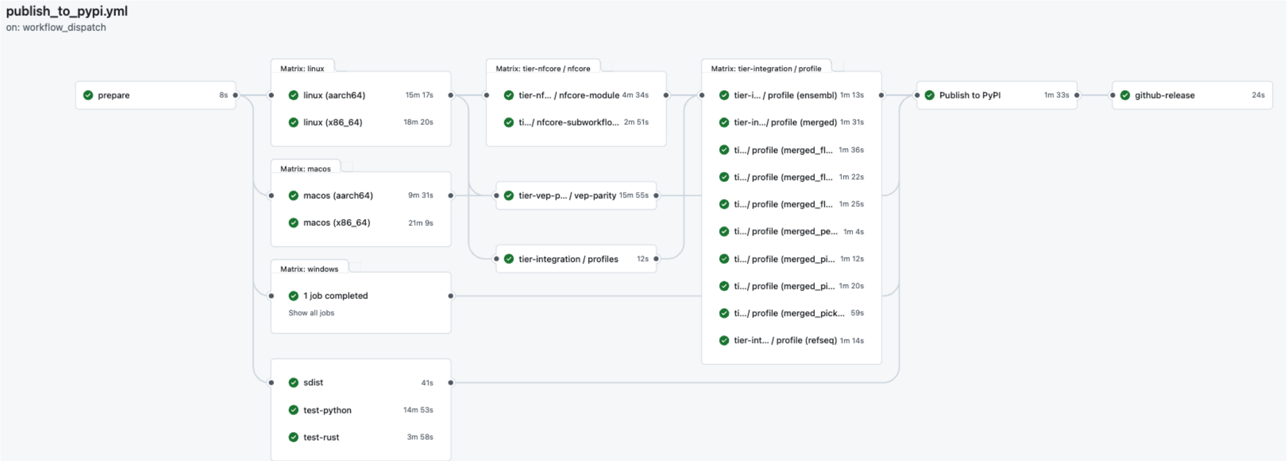

Figure S9: Release workflow (`publish_to_pypi.yml`) of vepyr in GitHub Actions; all jobs have passed.

### 10 Comparison with vep-rs and fastVEP

vepyr 0.11.0 was compared with vep-rs 0.5.0 and fastVEP 0.6.1 on two data sets: HG002 (chromosomes 1–22, 4,096,123 normalized records) and the ClinVar VCF of 2026-10-11 (chromosomes 1–22, X, Y and MT, 4,593,372 normalized records). The reference was the output of VEP 116.0 with the same cache: the merged GRCh38 cache for both data sets and, for HG002, also the Ensembl cache. The releases compared, which are those of Figure 1A of the main text, were VEP 116.0 (commit `57ea5c5`), fastVEP 0.6.1 (`4ca2a6e`), vep-rs 0.5.0 (`1d84873`) and vepyr 0.11.0 (`d75efcc`). Each engine read the same normalized records, used the same per-chromosome transcript catalogue and ran with 8 workers. Table S35 summarises concordance with VEP, Table S36 counts the `CSQ` entries without a counterpart in the other output, and Table S37 lists the fields that differ most often between paired entries. Table S38 reports run time and memory use with 1, 2, 4 and 8 workers, with the merged and the Ensembl GRCh38 cache of release 116, for one invocation per chromosome and for a single invocation on the whole VCF. The per-chromosome Ensembl catalogues were prepared in the same way as the merged ones. The peak memory of VEP 116.0 with `--fork 7` given in Figure 1A of the main text was measured on the same system, on HG002 with the merged cache, in the VEP Docker container. The resident set size of every process in the container was read every 5 s from `/proc/<pid>/smaps_rollup` and summed; the largest sum was 3.41 GiB, or 1.88 GiB when memory shared between the processes is counted once (proportional set size).

Tables S35–S37 were computed from the output of earlier builds of two engines: main-branch commit `524c6b1f2453` of vepyr and main-branch commit `aa5e5eeceeac` of fastVEP. vepyr 0.11.0 and fastVEP 0.6.1 give the same output as these builds, excluding header lines, on every chromosome, for each data set and cache of these tables.

For both data sets and both caches (the four combinations of Table S38), the output of each engine with 1 worker was identical to its output with 8 workers in both modes of invocation, and its output for the whole VCF was identical to its per-chromosome output on every chromosome.

Table S39 lists the `CSQ` fields of VEP that each engine does not fill. They were determined on all records of HG002, in which VEP gives a value to each of the 80 fields of the Ensembl cache and to 85 of the 86 fields of the merged cache. Neither vep-rs 0.5.0 nor fastVEP 0.6.1 writes `CSQ` entries for regulatory and motif features. These account for all missing entries of Table S36 with the Ensembl cache; with the merged cache, the missing entries also include 889 intergenic entries for HG002 and one further entry for ClinVar.

| Engine | Returned / expected rows | Row MD5 matches | Annotated rows: all shared fields match | CSQ N/A (`ALT=*`) | Mean fields matching |
| --- | ---: | ---: | ---: | ---: | ---: |
| *HG002, chromosomes 1–22, merged cache* | | | | | |
| vepyr 0.11.0 | 4,096,123 / 4,096,123 | 4,096,123 | 4,095,611 | 512 | 86.00/86 |
| vep-rs 0.5.0 | 4,096,123 / 4,096,123 | 512 | 1,867,999 | 512 | 81.47/82 |
| fastVEP 0.6.1 | 4,096,123 / 4,096,123 | 512 | 1,482,881 | 512 | 72.92/74[b] |
| *HG002, chromosomes 1–22, Ensembl cache* | | | | | |
| vepyr 0.11.0 | 4,096,123 / 4,096,123 | 4,096,123 | 4,095,611 | 512 | 80.00/80 |
| vep-rs 0.5.0 | 4,096,123 / 4,096,123 | 3,901,218 | 3,900,706 | 512 | 80.00/80 |
| fastVEP 0.6.1 | 4,096,123 / 4,096,123 | 512 | 1,526,240 | 512 | 71.93/73[b] |
| *ClinVar, chromosomes 1–22, X, Y and MT, merged cache* | | | | | |
| vepyr 0.11.0 | 4,593,372 / 4,593,372 | 4,593,371[a] | 4,593,372 | 0 | 86.00/86 |
| vep-rs 0.5.0 | 4,593,372 / 4,593,372 | 0 | 2,755 | 0 | 80.98/82 |
| fastVEP 0.6.1 | 4,593,372 / 4,593,372 | 0 | 289 | 0 | 70.82/74[b] |

Table S35: Concordance of each engine with VEP 116.0. “Row MD5 matches” counts record lines identical to VEP over all VCF columns. “Annotated rows” counts records whose `CSQ` entries all agree with VEP in every shared field; a missing or extra `CSQ` entry fails the record. Values are compared as exact text, except that the order of the `%3B`-separated groups in `CLIN_SIG` is ignored. “CSQ N/A” counts the HG002 records with `ALT=*` (spanning deletions), which have no `CSQ` in VEP or in any engine; they are excluded from the field scores and are the 512 row MD5 matches of fastVEP and, with the merged cache, of vep-rs. “Mean fields matching” is the mean number of matching fields per record, over records with at least one `CSQ` entry paired with VEP, out of the number of fields compared. [a]The remaining record (22:26666332 G>A) contains the same `CLIN_SIG` groups in a different order. VEP 116.0 joins the groups in Perl hash iteration order, which can vary between runs; this is also listed among the known bugs of VEP. [b]fastVEP declares 78 fields, of which four (`REF_ALLELE`, `UPLOADED_ALLELE`, `ACMG`, `ACMG_CRITERIA`) are absent from the VEP output and, with the Ensembl cache, also `SOURCE`; the remaining 74 and 73 are compared.

| Engine | Missing `CSQ` entries | Extra `CSQ` entries | Records with unequal entry counts |
| --- | ---: | ---: | ---: |
| *HG002, merged cache* | | | |
| vepyr 0.11.0 | 0 | 0 | 0 |
| vep-rs 0.5.0 | 207,395 | 3,336,247 | 1,609,336 |
| fastVEP 0.6.1 | 207,395 | 3,336,247 | 1,609,336 |
| *HG002, Ensembl cache* | | | |
| vepyr 0.11.0 | 0 | 0 | 0 |
| vep-rs 0.5.0 | 206,506 | 0 | 194,890 |
| fastVEP 0.6.1 | 206,506 | 0 | 194,890 |
| *ClinVar, merged cache* | | | |
| vepyr 0.11.0 | 0 | 0 | 0 |
| vep-rs 0.5.0 | 203,433 | 11,249,991 | 4,515,081 |
| fastVEP 0.6.1 | 203,433 | 11,249,991 | 4,515,081 |

Table S36: `CSQ` entries without a counterpart. “Missing” counts entries of the VEP 116.0 output that are absent from the engine output, “Extra” counts entries written by the engine that are absent from the VEP output, and the last column counts records whose number of `CSQ` entries differs from VEP. Each such record fails the “Annotated rows” criterion of Table S35.

| | Mismatched field by rank (affected records) | | | | |
| --- | --- | --- | --- | --- | --- |
| Engine | 1 | 2 | 3 | 4 | 5 |
| *HG002, merged cache* | | | | | |
| vepyr 0.11.0 | none | | | | |
| vep-rs 0.5.0 | `HGNC_ID` | `HGVSc` | `USED_REF` | `cDNA_position` | `HGVSp` |
| | 2,161,331 | 938 | 114 | 71 | 30 |
| fastVEP 0.6.1 | `HGNC_ID` | `APPRIS` | `TSL` | `SIFT` | `PolyPhen` |
| | 2,563,238 | 1,792,113 | 47,043 | 13,163 | 11,381 |
| *HG002, Ensembl cache* | | | | | |
| vepyr 0.11.0 | none | | | | |
| vep-rs 0.5.0 | `HGVSp` | `PUBMED` | `Consequence` | `IMPACT` | – |
| | 11 | 4 | 4 | 3 | |
| fastVEP 0.6.1 | `HGNC_ID` | `APPRIS` | `TSL` | `SIFT` | `PolyPhen` |
| | 2,519,561 | 1,792,113 | 47,043 | 13,043 | 11,232 |
| *ClinVar, merged cache* | | | | | |
| vepyr 0.11.0 | none | | | | |
| vep-rs 0.5.0 | `HGNC_ID` | `HGVSc` | `cDNA_position` | `HGVSp` | `CDS_position` |
| | 4,589,302 | 11,742 | 11,435 | 11,220 | 10,761 |
| fastVEP 0.6.1 | `HGNC_ID` | `APPRIS` | `SIFT` | `PolyPhen` | `TSL` |
| | 4,592,959 | 4,583,540 | 2,639,723 | 2,568,168 | 122,962 |

Table S37: The five shared fields that differ most often from VEP 116.0 for each engine, ranked by the number of records in which at least one paired `CSQ` entry has a different value. A record can be counted under several fields. Records with `ALT=*` and the unpaired entries of Table S36 are not counted. Comparison rules as in Table S35.

| | Wall time (s) | | | | CPU time (s) | | Scaling | Peak RSS (GiB) |
|---|---|---|---|---|---|---|---|---|
| Workers | 1 | 2 | 4 | 8 | 1 | 8 | 8 | 8 |
| *HG002, merged cache, one invocation per chromosome* | | | | | | | | |
| vepyr 0.11.0 | 182.2 | 120.3 | 77.9 | 56.4 | 326.2 | 354.7 | 5.78 | 4.93 |
| vep-rs 0.5.0 | 1,086.1 | 597.8 | 331.4 | 191.6 | 1,091.5 | 1,158.2 | 5.70 | 4.65 |
| fastVEP 0.6.1 | 394.3 | 222.8 | 129.3 | 81.8 | 398.7 | 502.4 | 4.87 | 1.00 |
| *HG002, merged cache, one invocation for the whole VCF* | | | | | | | | |
| vepyr 0.11.0 | 190.3 | 115.7 | 75.2 | 54.1 | 325.6 | 383.1 | 6.02 | 9.25 |
| vep-rs 0.5.0 | 995.4 | 576.0 | 331.7 | 209.2 | 1,100.8 | 1,196.4 | 5.26 | 39.26 |
| fastVEP 0.6.1 | 399.2 | 241.9 | 147.7 | 101.4 | 399.1 | 511.5 | 3.94 | 7.68 |
| *HG002, Ensembl cache, one invocation per chromosome* | | | | | | | | |
| vepyr 0.11.0 | 137.7 | 88.6 | 57.5 | 43.6 | 260.9 | 294.2 | 5.98 | 4.13 |
| vep-rs 0.5.0 | 801.3 | 445.2 | 249.1 | 147.8 | 806.1 | 861.8 | 5.45 | 3.08 |
| fastVEP 0.6.1 | 353.5 | 201.2 | 117.2 | 75.4 | 356.7 | 451.0 | 4.73 | 0.79 |
| *HG002, Ensembl cache, one invocation for the whole VCF* | | | | | | | | |
| vepyr 0.11.0 | 146.1 | 89.7 | 55.9 | 44.6 | 253.3 | 320.1 | 5.68 | 7.96 |
| vep-rs 0.5.0 | 745.5 | 434.1 | 251.5 | 166.7 | 809.7 | 890.3 | 4.86 | 24.07 |
| fastVEP 0.6.1 | 351.0 | 213.8 | 132.5 | 93.1 | 350.0 | 460.4 | 3.76 | 5.90 |
| *ClinVar, merged cache, one invocation per chromosome* | | | | | | | | |
| vepyr 0.11.0 | 772.7 | 472.7 | 295.0 | 209.5 | 900.7 | 1,051.3 | 4.30 | 5.27 |
| vep-rs 0.5.0 | 2,376.8 | 1,281.8 | 668.2 | 360.1 | 2,387.2 | 2,506.2 | 6.63 | 5.10 |
| fastVEP 0.6.1 | 491.7 | 273.0 | 154.9 | 97.3 | 501.6 | 658.0 | 5.15 | 1.00 |
| *ClinVar, merged cache, one invocation for the whole VCF* | | | | | | | | |
| vepyr 0.11.0 | 772.3 | 463.3 | 286.3 | 206.6 | 896.2 | 1,084.5 | 4.34 | 8.18 |
| vep-rs 0.5.0 | 2,290.8 | 1,269.1 | 688.2 | 382.6 | 2,392.9 | 2,569.9 | 6.25 | 33.71 |
| fastVEP 0.6.1 | 502.0 | 288.1 | 174.7 | 116.3 | 506.7 | 672.1 | 4.36 | 6.41 |
| *ClinVar, Ensembl cache, one invocation per chromosome* | | | | | | | | |
| vepyr 0.11.0 | 461.9 | 282.0 | 179.9 | 128.4 | 579.1 | 695.7 | 4.51 | 4.89 |
| vep-rs 0.5.0 | 1,436.5 | 790.6 | 418.2 | 229.4 | 1,445.2 | 1,548.6 | 6.30 | 3.70 |
| fastVEP 0.6.1 | 347.7 | 197.5 | 115.5 | 77.2 | 353.9 | 498.6 | 4.59 | 0.78 |
| *ClinVar, Ensembl cache, one invocation for the whole VCF* | | | | | | | | |
| vepyr 0.11.0 | 464.3 | 278.7 | 174.5 | 122.0 | 579.9 | 714.1 | 4.76 | 6.94 |
| vep-rs 0.5.0 | 1,387.9 | 770.7 | 410.8 | 236.7 | 1,455.8 | 1,578.7 | 6.15 | 23.88 |
| fastVEP 0.6.1 | 355.2 | 207.7 | 128.0 | 91.7 | 355.9 | 501.3 | 3.88 | 4.64 |

Table S38: Run time and memory use by number of workers on the macOS system of Table S19, with one run per configuration, in two modes of invocation. For vepyr on HG002 with the merged cache in the second mode, the values are medians of three runs, measured as in Table S20. In the first, each chromosome was annotated in a separate invocation with the input and the cache of that chromosome; wall-clock and CPU times are sums over chromosomes and include start-up and cache loading for every invocation. In the second, the whole VCF was annotated in a single invocation with a whole-genome cache of the same content, and each engine distributed the work between its workers itself. CPU time is user plus system time. Scaling is the CPU time at 1 worker divided by the wall-clock time at 8 workers; it shows how well each engine uses its workers and, unlike the speed-up of Table S20, does not compare an engine with VEP. The CPU time is used because vepyr uses more than one core at 1 worker. With 8 workers, peak RSS is the highest resident set size of a single process in a run. For the three whole-VCF vepyr runs on HG002 with the merged cache, we report the median of the run peaks. The number of workers was set with the `workers` argument of vepyr, `--fork` of vep-rs and the `RAYON_NUM_THREADS` environment variable of fastVEP. The engines were measured one after another, so that every run followed a run of the same engine, after one discarded run of that engine with 8 workers for each chromosome (first mode) or each data set and cache (second mode). At least 20 GiB of memory were free before that discarded run, so that in the first mode the input files remained in the file cache between runs; in the second mode the input files and the uncompressed output together exceed the memory available to the file cache, and part of the input files was read from disk in every run. Cache preparation, output compression and the comparison with VEP were not timed. All engines were built from source with Rust 1.94.0, fastVEP and vep-rs with `-C target-cpu=native`. The engines differ in the fields and `CSQ` entries they write (Tables S35 and S36).

| Engine | Filled | Not declared | Declared, always empty |
|---|---:|---|---|
| *Ensembl cache: 80 fields, all filled by VEP* | | | |
| vepyr 0.11.0 | 80 | none | none |
| vep-rs 0.5.0 | 75 | none | `MOTIF_NAME`, `MOTIF_POS`, `HIGH_INF_POS`, `MOTIF_SCORE_CHANGE`, `TRANSCRIPTION_FACTORS` |
| fastVEP 0.6.1 | 66 | `SWISSPROT`, `TREMBL`, `UNIPARC`, `UNIPROT_ISOFORM`, `GENE_PHENO`, `DOMAINS`, `miRNA` | `SIFT`, `PolyPhen`, `MOTIF_NAME`, `MOTIF_POS`, `HIGH_INF_POS`, `MOTIF_SCORE_CHANGE`, `TRANSCRIPTION_FACTORS` |
| *Merged cache: 86 fields, 85 filled by VEP* | | | |
| vepyr 0.11.0 | 85 | none | `REFSEQ_MATCH`[a] |
| vep-rs 0.5.0 | 77 | `REFSEQ_MATCH`[a], `SOURCE`, `REFSEQ_OFFSET`, `BAM_EDIT` | `MOTIF_NAME`, `MOTIF_POS`, `HIGH_INF_POS`, `MOTIF_SCORE_CHANGE`, `TRANSCRIPTION_FACTORS` |
| fastVEP 0.6.1 | 67 | `SWISSPROT`, `TREMBL`, `UNIPARC`, `UNIPROT_ISOFORM`, `REFSEQ_MATCH`[a], `REFSEQ_OFFSET`, `GIVEN_REF`, `USED_REF`, `BAM_EDIT`, `GENE_PHENO`, `DOMAINS`, `miRNA` | `SIFT`, `PolyPhen`, `MOTIF_NAME`, `MOTIF_POS`, `HIGH_INF_POS`, `MOTIF_SCORE_CHANGE`, `TRANSCRIPTION_FACTORS` |

Table S39: `CSQ` fields of VEP 116.0 with `--everything` that each engine does not fill, on HG002 (chromosomes 1–22, 4,096,123 records). “Filled” is the number of VEP fields with a value in at least one record of the engine output. “Not declared” lists the VEP fields that are absent from the `CSQ` header written by the engine, and “Declared, always empty” those that are in the header and have no value in any record. fastVEP also declares fields that VEP does not write (`REF_ALLELE`, `UPLOADED_ALLELE`, `ACMG`, `ACMG_CRITERIA` and, with the Ensembl cache, `SOURCE`). The fields that fastVEP 0.6.1 declares and leaves empty are in its header for compatibility with VEP and have no source of values in that version: its documentation states that regulatory regions are not annotated and that VEP’s `--sift` and `--polyphen` have no counterpart. [a]`REFSEQ_MATCH` has no value in any record of the VEP output either.

### A Output fields

This appendix lists the `CSQ` fields written by vepyr for each cache type and the additional fields contributed by each supported plugin. The lists were obtained from the `CSQ` header of VCF files written by vepyr 0.11.0 with the release 116 GRCh38 caches, and agree in content and order with the vepyr documentation. Descriptions of the core fields are taken verbatim from `%FIELD_DESCRIPTIONS` in `Bio/EnsEMBL/VEP/Constants.pm` of VEP 116.0 (`https://github.com/Ensembl/ensembl-vep`, tag `release/116.0`), which VEP uses for the column descriptions in its own output; the field reference in the VEP online documentation omits several of these fields.

#### A.1 Fields by cache type

The `ensembl`, `refseq` and `merged` caches yield 80, 85 and 86 fields, respectively (Table S40). The `refseq` and `merged` caches add a block of RefSeq-specific fields after `UNIPROT_ISOFORM` (`REFSEQ_MATCH`, `REFSEQ_OFFSET`, `GIVEN_REF`, `USED_REF`, `BAM_EDIT`), which shifts the positions of all subsequent fields; `SOURCE` is present only in the `merged` cache.

Table S40: `CSQ` fields by cache type (release 116), with the position of each field in the `Format:` description of the `CSQ` header (“–” marks a field absent from that cache type) and its description as defined by Ensembl VEP 116.0. Fields are listed in `merged` order; `ens.` denotes the `ensembl` cache.

| Field | `ens.` | `refseq` | `merged` | Description |
| --- | ---: | ---: | ---: | --- |
| `Allele` | 1 | 1 | 1 | The variant allele used to calculate the consequence |
| `Consequence` | 2 | 2 | 2 | Consequence type |
| `IMPACT` | 3 | 3 | 3 | Subjective impact classification of consequence type |
| `SYMBOL` | 4 | 4 | 4 | Gene symbol (e.g. HGNC) |
| `Gene` | 5 | 5 | 5 | Stable ID of affected gene |
| `Feature_type` | 6 | 6 | 6 | Type of feature - Transcript, RegulatoryFeature or MotifFeature |
| `Feature` | 7 | 7 | 7 | Stable ID of feature |
| `BIOTYPE` | 8 | 8 | 8 | Biotype of transcript or regulatory feature |
| `EXON` | 9 | 9 | 9 | Exon number(s) / total |
| `INTRON` | 10 | 10 | 10 | Intron number(s) / total |
| `HGVSc` | 11 | 11 | 11 | HGVS coding sequence name |
| `HGVSp` | 12 | 12 | 12 | HGVS protein sequence name |
| `cDNA_position` | 13 | 13 | 13 | Relative position of base pair in cDNA sequence |
| `CDS_position` | 14 | 14 | 14 | Relative position of base pair in coding sequence |
| `Protein_position` | 15 | 15 | 15 | Relative position of amino acid in protein |
| `Amino_acids` | 16 | 16 | 16 | Reference and variant amino acids |
| `Codons` | 17 | 17 | 17 | Reference and variant codon sequence |
| `Existing_variation` | 18 | 18 | 18 | Identifier(s) of co-located known variants |
| `DISTANCE` | 19 | 19 | 19 | Shortest distance from variant to transcript |
| `STRAND` | 20 | 20 | 20 | Strand of the feature (1/-1) |
| `FLAGS` | 21 | 21 | 21 | Transcript quality flags |
| `VARIANT_CLASS` | 22 | 22 | 22 | SO variant class |
| `SYMBOL_SOURCE` | 23 | 23 | 23 | Source of gene symbol |
| `HGNC_ID` | 24 | 24 | 24 | Stable identifer of HGNC gene symbol |
| `CANONICAL` | 25 | 25 | 25 | Indicates if transcript is canonical for this gene |
| `MANE` | 26 | 26 | 26 | MANE (Matched Annotation from NCBI and EMBL-EBI) set(s) the transcript belongs to |
| `MANE_SELECT` | 27 | 27 | 27 | MANE Select (Matched Annotation from NCBI and EMBL-EBI) Transcript |
| `MANE_PLUS_CLINICAL` | 28 | 28 | 28 | MANE Plus Clinical (Matched Annotation from NCBI and EMBL-EBI) Transcript |
| `TSL` | 29 | 29 | 29 | Transcript support level |

*continued on next page*

*Table S40, continued*

| Field | `ens.` | `refseq` | `merged` | Description |
| --- | ---: | ---: | ---: | --- |
| `APPRIS` | 30 | 30 | 30 | Annotates alternatively spliced transcripts as primary or alternate based on a range of computational methods |
| `CCDS` | 31 | 31 | 31 | Indicates if transcript is a CCDS transcript |
| `ENSP` | 32 | 32 | 32 | Protein identifer |
| `SWISSPROT` | 33 | 33 | 33 | UniProtKB/Swiss-Prot accession |
| `TREMBL` | 34 | 34 | 34 | UniProtKB/TrEMBL accession |
| `UNIPARC` | 35 | 35 | 35 | UniParc accession |
| `UNIPROT_ISOFORM` | 36 | 36 | 36 | Direct mappings to UniProtKB isoforms |
| `REFSEQ_MATCH` | – | 37 | 37 | RefSeq transcript match status |
| `SOURCE` | – | – | 38 | Source of transcript |
| `REFSEQ_OFFSET` | – | 38 | 39 | HGVS adjustment length required due to mismatch between RefSeq transcript and the reference genome |
| `GIVEN_REF` | – | 39 | 40 | Reference allele from input |
| `USED_REF` | – | 40 | 41 | Reference allele as used to get consequences |
| `BAM_EDIT` | – | 41 | 42 | Indicates success or failure of edit using BAM file |
| `GENE_PHENO` | 37 | 42 | 43 | Indicates if gene is associated with a phenotype, disease or trait |
| `SIFT` | 38 | 43 | 44 | SIFT prediction and/or score |
| `PolyPhen` | 39 | 44 | 45 | PolyPhen prediction and/or score |
| `DOMAINS` | 40 | 45 | 46 | The source and identifer of any overlapping protein domains |
| `miRNA` | 41 | 46 | 47 | SO terms of overlapped miRNA secondary structure feature(s) |
| `HGVS_OFFSET` | 42 | 47 | 48 | Indicates by how many bases the HGVS notations for this variant have been shifted |
| `AF` | 43 | 48 | 49 | Frequency of existing variant in 1000 Genomes combined population |
| `AFR_AF` | 44 | 49 | 50 | Frequency of existing variant in 1000 Genomes combined African population |
| `AMR_AF` | 45 | 50 | 51 | Frequency of existing variant in 1000 Genomes combined American population |
| `EAS_AF` | 46 | 51 | 52 | Frequency of existing variant in 1000 Genomes combined East Asian population |
| `EUR_AF` | 47 | 52 | 53 | Frequency of existing variant in 1000 Genomes combined European population |
| `SAS_AF` | 48 | 53 | 54 | Frequency of existing variant in 1000 Genomes combined South Asian population |
| `gnomADe_AF` | 49 | 54 | 55 | Frequency of existing variant in gnomAD exomes combined population |
| `gnomADe_AFR_AF` | 50 | 55 | 56 | Frequency of existing variant in gnomAD exomes African/American population |
| `gnomADe_AMR_AF` | 51 | 56 | 57 | Frequency of existing variant in gnomAD exomes American population |
| `gnomADe_ASJ_AF` | 52 | 57 | 58 | Frequency of existing variant in gnomAD exomes Ashkenazi Jewish population |
| `gnomADe_EAS_AF` | 53 | 58 | 59 | Frequency of existing variant in gnomAD exomes East Asian population |
| `gnomADe_FIN_AF` | 54 | 59 | 60 | Frequency of existing variant in gnomAD exomes Finnish population |
| `gnomADe_MID_AF` | 55 | 60 | 61 | Frequency of existing variant in gnomAD exomes Mid-eastern population |
| `gnomADe_NFE_AF` | 56 | 61 | 62 | Frequency of existing variant in gnomAD exomes Non-Finnish European population |

*continued on next page*

*Table S40, continued*

| Field | `ens.` | `refseq` | `merged` | Description |
|---|---|---|---|---|
| `gnomADe_REMAINING_AF` | 57 | 62 | 63 | Frequency of existing variant in gnomAD exomes remaining combined populations |
| `gnomADe_SAS_AF` | 58 | 63 | 64 | Frequency of existing variant in gnomAD exomes South Asian population |
| `gnomADg_AF` | 59 | 64 | 65 | Frequency of existing variant in gnomAD genomes combined population |
| `gnomADg_AFR_AF` | 60 | 65 | 66 | Frequency of existing variant in gnomAD genomes African/American population |
| `gnomADg_AMI_AF` | 61 | 66 | 67 | Frequency of existing variant in gnomAD genomes Amish population |
| `gnomADg_AMR_AF` | 62 | 67 | 68 | Frequency of existing variant in gnomAD genomes American population |
| `gnomADg_ASJ_AF` | 63 | 68 | 69 | Frequency of existing variant in gnomAD genomes Ashkenazi Jewish population |
| `gnomADg_EAS_AF` | 64 | 69 | 70 | Frequency of existing variant in gnomAD genomes East Asian population |
| `gnomADg_FIN_AF` | 65 | 70 | 71 | Frequency of existing variant in gnomAD genomes Finnish population |
| `gnomADg_MID_AF` | 66 | 71 | 72 | Frequency of existing variant in gnomAD genomes Mid-eastern population |
| `gnomADg_NFE_AF` | 67 | 72 | 73 | Frequency of existing variant in gnomAD genomes Non-Finnish European population |
| `gnomADg_REMAINING_AF` | 68 | 73 | 74 | Frequency of existing variant in gnomAD genomes remaining combined populations |
| `gnomADg_SAS_AF` | 69 | 74 | 75 | Frequency of existing variant in gnomAD genomes South Asian population |
| `MAX_AF` | 70 | 75 | 76 | Maximum observed allele frequency in 1000 Genomes, ESP and ExAC/gnomAD |
| `MAX_AF_POPS` | 71 | 76 | 77 | Populations in which maximum allele frequency was observed |
| `CLIN_SIG` | 72 | 77 | 78 | ClinVar clinical significance of the dbSNP variant |
| `SOMATIC` | 73 | 78 | 79 | Somatic status of existing variant |
| `PHENO` | 74 | 79 | 80 | Indicates if existing variant(s) is associated with a phenotype, disease or trait; multiple values correspond to multiple variants |
| `PUBMED` | 75 | 80 | 81 | Pubmed ID(s) of publications that cite existing variant |
| `MOTIF_NAME` | 76 | 81 | 82 | The stable identifier of a transcription factor binding profile (TFBP) aligned at this position |
| `MOTIF_POS` | 77 | 82 | 83 | The relative position of the variation in the aligned TFBP |
| `HIGH_INF_POS` | 78 | 83 | 84 | A flag indicating if the variant falls in a high information position of the TFBP |
| `MOTIF_SCORE_CHANGE` | 79 | 84 | 85 | The difference in motif score of the reference and variant sequences for the TFBP |
| `TRANSCRIPTION_FACTORS` | 80 | 85 | 86 | List of transcription factors which bind to the transcription factor binding profile |

#### A.2 Plugin fields

Plugin fields are appended after the core fields, one block per plugin, in the order in which the plugins are requested, or in alphabetical order of plugin name when no order is given. Within each block, fields follow the order declared in the plugin manifest (Section 6). Table S41 lists the fields in emitted order. With all six plugins and the `merged` cache, a record carries 128 `CSQ` fields. The dbNSFP fields `CADD_phred` and `CADD_raw` are distinct from the upper-case fields of the CADD plugin.

Table S41: `CSQ` fields contributed by each supported plugin, in emitted order (vepyr 0.11.0, release 116). Descriptions are those written by vepyr to the VCF header from the plugin manifests; ClinVar fields carry no header description, so the definitions of the corresponding `INFO` fields in the ClinVar VCF (release of 2026-07-06) are given instead.

| Plugin | Field | Description |
| --- | --- | --- |
| CADD | `CADD_PHRED` | PHRED-like scaled CADD score. CADD is only available here for non-commercial use. See CADD website for more information. |
| | `CADD_RAW` | Raw CADD score. CADD is only available here for non-commercial use. See CADD website for more information. |
| SpliceAI | `SpliceAI_pred_DP_AG` | SpliceAI (v1.3.1) delta position (bp) for acceptor gain: position (relative to variant) of max AG change (+ downstream, − upstream). |
| | `SpliceAI_pred_DP_AL` | SpliceAI (v1.3.1) delta position (bp) for acceptor loss: position (relative to variant) of max AL change (+ downstream, − upstream). |
| | `SpliceAI_pred_DP_DG` | SpliceAI (v1.3.1) delta position (bp) for donor gain: position (relative to variant) of max DG change (+ downstream, − upstream). |
| | `SpliceAI_pred_DP_DL` | SpliceAI (v1.3.1) delta position (bp) for donor loss: position (relative to variant) of max DL change (+ downstream, − upstream). |
| | `SpliceAI_pred_DS_AG` | SpliceAI (v1.3.1) delta score (0–1) for acceptor gain: max inc. in predicted acceptor probability within $\pm 50$ bp. Guide cutoffs: $<0.01$ none; $\geq 0.2$ high-recall; $\geq 0.5$ recommended; $\geq 0.8$ high-precision. |
| | `SpliceAI_pred_DS_AL` | SpliceAI (v1.3.1) delta score (0–1) for acceptor loss: max dec. in predicted acceptor probability within $\pm 50$ bp. Guide cutoffs: $<0.01$ none; $\geq 0.2$ high-recall; $\geq 0.5$ recommended; $\geq 0.8$ high-precision. |
| | `SpliceAI_pred_DS_DG` | SpliceAI (v1.3.1) delta score (0–1) for donor gain: max inc. in predicted donor probability within $\pm 50$ bp. Guide cutoffs: $<0.01$ none; $\geq 0.2$ high-recall; $\geq 0.5$ recommended; $\geq 0.8$ high-precision. |
| | `SpliceAI_pred_DS_DL` | SpliceAI (v1.3.1) delta score (0–1) for donor loss: max dec. in predicted donor probability within $\pm 50$ bp. Guide cutoffs: $<0.01$ none; $\geq 0.2$ high-recall; $\geq 0.5$ recommended; $\geq 0.8$ high-precision. |
| | `SpliceAI_pred_SYMBOL` | SpliceAI (v1.3.1) gene symbol |
| AlphaMissense | `am_class` | The AlphaMissense thresholds are: 'Likely benign' if score $< 0.34$, 'Likely pathogenic' if score $> 0.564$, 'ambiguous' otherwise – see doi.org/10.1126/science.adg7492 for details |
| | `am_pathogenicity` | Continuous AlphaMissense score between 0 and 1 which can be interpreted as the predicted probability of the variant being pathogenic |

*continued on next page*

*Table S41, continued*

| Plugin | Field | Description |
| --- | --- | --- |
| ClinVar | `ClinVar` | ClinVar Variation ID (`ID` column of the ClinVar VCF) |
| | `ClinVar_CLNSIG` | Aggregate germline classification for this single variant; multiple values are separated by a vertical bar |
| | `ClinVar_CLNREVSTAT` | ClinVar review status of germline classification for the Variation ID |
| | `ClinVar_CLNDN` | ClinVar's preferred disease name for the concept specified by disease identifiers in CLNDISDB |
| | `ClinVar_CLNVC` | Variant type |
| | `ClinVar_CLNVI` | the variant's clinical sources reported as tag-value pairs of database and variant identifier |
| dbNSFP | `CADD_phred` | CADD_phred from dbNSFP file |
| | `CADD_raw` | CADD_raw from dbNSFP file |
| | `GERP++_RS` | GERP++_RS from dbNSFP file |
| | `MetaLR_pred` | MetaLR_pred from dbNSFP file |
| | `MetaLR_score` | MetaLR_score from dbNSFP file |
| | `MetaSVM_pred` | MetaSVM_pred from dbNSFP file |
| | `MetaSVM_score` | MetaSVM_score from dbNSFP file |
| | `MutationTaster_pred` | MutationTaster_pred from dbNSFP file |
| | `MutationTaster_score` | MutationTaster_score from dbNSFP file |
| | `PROVEAN_pred` | PROVEAN_pred from dbNSFP file |
| | `PROVEAN_score` | PROVEAN_score from dbNSFP file |
| | `Polyphen2_HDIV_score` | Polyphen2_HDIV_score from dbNSFP file |
| | `Polyphen2_HVAR_score` | Polyphen2_HVAR_score from dbNSFP file |
| | `REVEL_score` | REVEL_score from dbNSFP file |
| | `SIFT4G_pred` | SIFT4G_pred from dbNSFP file |
| | `SIFT4G_score` | SIFT4G_score from dbNSFP file |
| | `VEST4_score` | VEST4_score from dbNSFP file |
| | `phastCons100way_vertebrate` | phastCons100way_vertebrate from dbNSFP file |
| | `phyloP100way_vertebrate` | phyloP100way_vertebrate from dbNSFP file |
| PhenotypeOrthologous | `PhenotypeOrthologous_Mouse_geneid` | PhenotypeOrthologous MouseGene associated with Mouse |
| | `PhenotypeOrthologous_Mouse_phenotype` | PhenotypeOrthologous MousePhenotypes associated with orthologous genes in Mouse |
| | `PhenotypeOrthologous_Rat_geneid` | PhenotypeOrthologous RatGene associated with Rat |
| | `PhenotypeOrthologous_Rat_phenotype` | PhenotypeOrthologous RatPhenotypes associated with orthologous genes in Rat |

### B Benchmark queries

This appendix gives, for each of the 18 queries of Section 8.5, the `filter_vep` expression and the equivalent Polars expression that were timed, together with the commands used on both sides. The code is that of `performance-tests/polars-integration/` in the vepyr repository (`pibench/queries.py` and `scripts/`).

#### B.1 Evaluation semantics

`filter_vep` evaluates the whole expression against one `CSQ` entry at a time, with the fixed columns and `INFO` fields of the record available to every entry, and keeps a record if any entry satisfies it. `match` is a case-insensitive regular expression; an empty value or `-` is undefined, so `not FIELD` holds when the field is absent. `filter_vep` was run without `--only_matched`, so that, as on the vepyr side, every kept record retains all of its `CSQ` entries.

The Polars expressions reproduce these rules on the vepyr frame (Section 4.2), in which per-consequence fields are lists with one element per entry. A condition on several fields must hold within the same entry, so each per-entry condition is turned into a list of 0/1 flags, the flags are combined element-wise (product for *and*, sum for *or*) and a record is kept if any entry has a non-zero flag (Listing S8). Per-variant fields, such as the allele frequencies and `CADD_PHRED`, are scalars and are compared directly.

Listing S8: Helpers used by the Polars expressions (`pibench/queries.py`).

```python
from functools import reduce
from operator import add, mul
import polars as pl

def entry(col, pred):
    """List(Int8) flag per CSQ entry; a null value never passes."""
    return pl.col(col).list.eval(pred(pl.element()).fill_null(False).cast(pl.Int8))

def all_of(*flags):                 # and within one entry
    return reduce(mul, flags)

def any_of(*flags):                 # or within one entry
    # a flag list that is null for the whole record (field absent on every
    # entry) counts as zeros shaped like the other flag lists
    zero = lambda f: f.list.eval(pl.lit(0, dtype=pl.Int8))
    filled = [f.fill_null(reduce(lambda a, b: a.fill_null(b),
                                 [zero(g) for j, g in enumerate(flags) if j != i]))
              for i, f in enumerate(flags)]
    return reduce(add, filled)

def any_entry(flags):               # keep the record if any entry passes
    return flags.list.max().fill_null(0) > 0

def imatch(pattern):                # filter_vep "match"
    return lambda x: x.str.contains(f"(?i){pattern}")

def as_float(x):
    return x.cast(pl.Float64, strict=False)

def af_below(col, t):               # "col < t or not col"; Float32 comparison
    return pl.col(col).is_null() | (pl.col(col) < pl.lit(t, dtype=pl.Float32))

def region(regions):                # 1-based, closed; pushed down to the reader
    return reduce(lambda a, b: a | b,
                  [(pl.col("chrom") == c) & (pl.col("start") >= s)
                   & (pl.col("start") <= e) for c, s, e in regions])
```

```python

def impact_hm():
    return entry("IMPACT", lambda x: x.is_in(["HIGH", "MODERATE"]))

def canon_or_mane():
    return any_of(entry("CANONICAL", lambda x: x == "YES"),
                  entry("MANE_SELECT", lambda x: x.is_not_null()))
```

#### B.2 Commands

VEP annotated `HG002_chr22.vcf.gz` once per `--fork` value with the command of Listing S6 (merged cache, without `--fork` for one process) or, for the plugin queries, with the command of Listing S9. Each `filter_vep` run used the command of Listing S10, with the expression of the query in place of `EXPR`.

Listing S9: VEP with the five plugins (P1–P5); `$S` holds the chromosome 22 slices of the plugin sources, and `$DBNSFP_COLS` the 19 dbNSFP fields of Appendix A.2.

```bash
CLINVAR_FIELDS=CLNSIG,CLNREVSTAT,CLNDN,CLNVC,CLNVI
docker run --rm --user $(id -u):$(id -g) --env HOME=/tmp \
  -v $D:/data -v $D/plugin_code:/plugins:ro \
  ensemblorg/ensembl-vep:release_116.0 \
  vep --cache --cache_version 116 --dir_cache /data --merged \
      --offline --vcf --no_stats --force_overwrite --everything \
      --fasta /data/input/Homo_sapiens.GRCh38.dna.primary_assembly.fa \
      --input_file /data/input/HG002_chr22.vcf.gz \
      --output_file /data/vep/plugins.vcf --dir_plugins /plugins \
      --custom $S/clinvar_chr22.vcf.gz,ClinVar,vcf,exact,0,$CLINVAR_FIELDS \
      --plugin SpliceAI,snv=$S/spliceai_chr22.vcf.gz,indel=$S/spliceai_chr22.vcf.gz \
      --plugin CADD,snv=$S/cadd_snv_chr22.tsv.gz,indels=$S/cadd_indel_chr22.tsv.gz \
      --plugin AlphaMissense,file=$S/alphamissense_chr22.tsv.gz \
      --plugin dbNSFP,$S/dbNSFP5.3.1a_grch38_chr22.gz,$DBNSFP_COLS
```

Listing S10: `filter_vep` run on a VEP output; `/panels` holds the gene list of Q9.

```bash
docker run --rm --user $(id -u):$(id -g) --env HOME=/tmp \
  -v $D:/data -v $PWD/panels:/panels:ro ensemblorg/ensembl-vep:release_116.0 \
  filter_vep --format vcf --force_overwrite \
    --input_file /data/vep/core.vcf --output_file /data/out.vcf --filter "EXPR"
```

On the vepyr side, each end-to-end run is one Python process that annotates, filters and writes the result (Listing S11), with `keep` the Polars expression of the query. For the region comparison (Section 8.5.5), casting `start` to `Int64` in the predicate prevents the region restriction from reaching the reader. For the column comparison, one run returns the full frame. The other selects `chrom`, `start`, `ref`, `alt` and the columns used by the query before collecting the result or writing it to Parquet. Both runs use the default projection pushdown setting.

Listing S11: vepyr side of an end-to-end run.

```python
import polars_bio as pb
import vepyr

PLUGINS = ["spliceai", "cadd", "alphamissense", "dbnsfp", "clinvar"]

def run(keep, output, workers, plugins=False):
    lf = vepyr.annotate(
        "HG002_chr22.vcf.gz", "cache/116_GRCh38_merged",
        reference_fasta="Homo_sapiens.GRCh38.dna.primary_assembly.fa",
        workers=workers,
        skip_csq=(output != "vcf"),        # CSQ is needed only for VCF output
```

```python
        plugin_cache_root="plugin_cache_116" if plugins else None,
        plugins=PLUGINS if plugins else None,
        show_progress=False,
    ).filter(keep)
    if output == "collect":
        lf.collect()
    elif output == "parquet":
        lf.sink_parquet("out.parquet")
    else:
        pb.sink_vcf(lf, "out.vcf")
```

In the filtering-only experiment, the Polars side reads the VEP output with polars-bio, splits the `CSQ` fields read by the query into columns of the same shape as in the vepyr frame (lists per entry; per-variant fields from the first entry that carries them; empty and `-` values as null) and applies the same expression (Listing S12). The sliced VEP baseline for R1–R3 extracts the region with `bcftools view -t <chrom>:<start>-<end>`, indexes it with `tabix` and runs VEP and `filter_vep` on the extracted records only; all three steps are timed together.

Listing S12: Polars side of the filtering-only experiment; `derive` builds the columns read by the query from `CSQ` (`pibench/csq.py`).

```python
import polars_bio as pb

lf = pb.scan_vcf("vep/core.vcf", preserve_record_layout=True)
derived = derive(csq_fields("vep/core.vcf"), columns_of_query)
out = lf.with_columns(**derived).filter(keep).drop(list(derived))
pb.sink_vcf(out, "out.vcf")
```

#### B.3 Queries

For each query, the `filter_vep` expression is followed by the Polars expression `keep`. “Columns” lists the fields used by the query. For Q1–Q10 and P1–P5, the selected-column run returns these fields along with the four variant keys.

##### R1 (region): 5 Mb window

Columns: `chrom`, `start`.

```
--filter "(CHROM is chr22 and POS >= 20000000 and POS <= 25000000)"
```

```python
keep = region([("chr22", 20_000_000, 25_000_000)])
```

##### R2 (region): 100 kb window

Columns: `chrom`, `start`.

```
--filter "(CHROM is chr22 and POS >= 30000000 and POS <= 30100000)"
```

```python
keep = region([("chr22", 30_000_000, 30_100_000)])
```

##### R3 (region): ACMG SF v3.2 gene loci on chromosome 22

ACMG SF is the secondary findings list of the American College of Medical Genetics and Genomics. The region is the NF2 locus, the only ACMG SF v3.2 gene on chromosome 22 (BED row `chr22 29603519 29698600 NF2`, converted to 1-based closed coordinates). Columns: `chrom`, `start`.

```
--filter "(CHROM is chr22 and POS >= 29603520 and POS <= 29698600)"
```

```python
keep = region([("chr22", 29_603_520, 29_698_600)])   # NF2
```

##### Q1 (frequency): rare by maximum allele frequency

A missing frequency passes the filter. Columns: `MAX_AF`.

```
--filter "MAX_AF < 0.01 or not MAX_AF"
```

```python
keep = af_below("MAX_AF", 0.01)
```

##### Q2 (frequency): ultra-rare in gnomAD genomes

A missing frequency passes the filter. Columns: `gnomADg_AF`.

```
--filter "gnomADg_AF < 0.001 or not gnomADg_AF"
```

```python
keep = af_below("gnomADg_AF", 0.001)
```

##### Q3 (known variants): no co-located known variant

Columns: `Existing_variation`.

```
--filter "not Existing_variation"
```

```python
keep = pl.col("Existing_variation").list.len().fill_null(0) == 0
```

##### Q4 (known variants): pathogenic in ClinVar

`match` is a case-insensitive substring test, so the query also keeps `likely_pathogenic` and `conflicting_*_pathogenicity`. Columns: `CLIN_SIG`.

```
--filter "CLIN_SIG match pathogenic"
```

```python
# CLIN_SIG holds the distinct values of the variant
keep = (pl.col("CLIN_SIG")
          .list.eval(pl.element().str.contains("(?i)pathogenic"))
          .list.any().fill_null(False))
```

##### Q5 (consequence): high impact

Columns: `IMPACT`.

```
--filter "IMPACT is HIGH"
```

```python
keep = any_entry(entry("IMPACT", lambda x: x == "HIGH"))
```

##### Q6 (consequence): high or moderate impact

Columns: `IMPACT`.

```
--filter "IMPACT in HIGH,MODERATE"
```

```
keep = any_entry(impact_hm())
```

##### Q7 (consequence): loss of function on a canonical or MANE transcript

Columns: `Consequence`, `CANONICAL`, `MANE_SELECT`.

```
--filter "(Consequence match stop_gained or Consequence match frameshift_variant
   or Consequence match splice_acceptor_variant
   or Consequence match splice_donor_variant
   or Consequence match start_lost or Consequence match stop_lost)
   and (CANONICAL is YES or MANE_SELECT)"
```

```
LOF = ["stop_gained", "frameshift_variant", "splice_acceptor_variant",
       "splice_donor_variant", "start_lost", "stop_lost"]
keep = any_entry(all_of(entry("Consequence", imatch("|".join(LOF))),
                        canon_or_mane()))
```

##### Q8 (consequence): damaging missense

Columns: `Consequence`, `SIFT`, `PolyPhen`.

```
--filter "Consequence match missense_variant and SIFT match deleterious
   and PolyPhen match damaging"
```

```
keep = any_entry(all_of(entry("Consequence", imatch("missense_variant")),
                        entry("SIFT", imatch("deleterious")),
                        entry("PolyPhen", imatch("damaging"))))
```

##### Q9 (consequence): 78-gene subset of ACMG SF v3.2

We timed Q9 using 78 of the 81 genes in the ACMG SF v3.2 list. The benchmark panel omitted *COL3A1*, *TP53* and *TPM1*. When we applied both lists to the HG002 chromosome 22 records annotated by VEP with the merged cache, they selected the same 152 variants. The benchmark file (`panels/acmg_sf_v3.2.txt`) contains the following genes. ACTA2, ACTC1, ACVRL1, APC, APOB, ATP7B, BAG3, BMPR1A, BRCA1, BRCA2, BTD, CACNA1S, CALM1, CALM2, CALM3, CASQ2, DES, DSC2, DSG2, DSP, ENG, FBN1, FLNC, GAA, GLA, HFE, HNF1A, KCNH2, KCNQ1, LDLR, LMNA, MAX, MEN1, MLH1, MSH2, MSH6, MUTYH, MYBPC3, MYH11, MYH7, MYL2, MYL3, NF2, OTC, PALB2, PCSK9, PKP2, PMS2, PRKAG2, PTEN, RB1, RBM20, RET, RPE65, RYR1, RYR2, SCN5A, SDHAF2, SDHB, SDHC, SDHD, SMAD3, SMAD4, STK11, TGFBR1, TGFBR2, TMEM127, TMEM43, TNNC1, TNNI3, TNNT2, TRDN, TSC1, TSC2, TTN, TTR, VHL, WT1. Columns: `SYMBOL`.

```
--filter "SYMBOL in /panels/acmg_sf_v3.2.txt"
```

```
genes = open("panels/acmg_sf_v3.2.txt").read().split()
keep = any_entry(entry("SYMBOL", lambda x: x.is_in(genes)))
```

##### Q10 (composite): rare, protein-altering, canonical or MANE

A missing frequency passes the filter. Columns: `IMPACT`, `MAX_AF`, `CANONICAL`, `MANE_SELECT`.

```
--filter "IMPACT in HIGH,MODERATE and (MAX_AF < 0.01 or not MAX_AF)
   and (CANONICAL is YES or MANE_SELECT)"
```

```
keep = af_below("MAX_AF", 0.01) & any_entry(all_of(impact_hm(), canon_or_mane()))
```

##### P1 (plugin): CADD

Columns: `CADD_PHRED`.

```
--filter "CADD_PHRED > 20"
```

```
# CADD_PHRED is per variant
keep = (as_float(pl.col("CADD_PHRED")) > 20).fill_null(False)
```

##### P2 (plugin): AlphaMissense

Columns: `am_class`.

```
--filter "am_class is likely_pathogenic"
```

```
keep = any_entry(entry("am_class", lambda x: x == "likely_pathogenic"))
```

##### P3 (plugin): SpliceAI

Columns: `SpliceAI_pred_DS_AG`, `SpliceAI_pred_DS_AL`, `SpliceAI_pred_DS_DG`, `SpliceAI_pred_DS_DL`.

```
--filter "SpliceAI_pred_DS_AG >= 0.5 or SpliceAI_pred_DS_AL >= 0.5
   or SpliceAI_pred_DS_DG >= 0.5 or SpliceAI_pred_DS_DL >= 0.5"
```

```
# "or" distributes over entries, so each field is tested on its own
keep = reduce(lambda a, b: a | b,
              [any_entry(entry(f"SpliceAI_pred_DS_{k}", lambda x: as_float(x) >= 0.5))
               for k in ("AG", "AL", "DG", "DL")])
```

##### P4 (plugin): ClinVar

Columns: `ClinVar_CLNSIG`.

```
--filter "ClinVar_CLNSIG match Pathogenic"
```

```
# ClinVar fields are per variant
keep = pl.col("ClinVar_CLNSIG").str.contains("(?i)Pathogenic").fill_null(False)
```

##### P5 (plugin): Q10 with CADD or AlphaMissense

Columns: `IMPACT`, `MAX_AF`, `CANONICAL`, `MANE_SELECT`, `CADD_PHRED`, `am_class`.

```
--filter "IMPACT in HIGH,MODERATE and (MAX_AF < 0.01 or not MAX_AF)
   and (CANONICAL is YES or MANE_SELECT)
   and (CADD_PHRED > 20 or am_class is likely_pathogenic)"
```

```python
# CADD is per variant: any(e & (cadd | am)) == (cadd & any(e)) | any(e & am)
e = all_of(impact_hm(), canon_or_mane())
cadd = (as_float(pl.col("CADD_PHRED")) > 20).fill_null(False)
am = entry("am_class", lambda x: x == "likely_pathogenic")
keep = af_below("MAX_AF", 0.01) & ((cadd & any_entry(e)) | any_entry(all_of(e, am)))
```
